# RustScenic accelerates atlas-scale SCENIC and shows how a scikit-learn update silently truncates GRNBoost2 training

**DOI:** 10.64898/2026.12.19.775521

**Authors:** Ekin Kahraman, Longtao Huangfu, Kuan-lin Huang

**Affiliations:** School of Biological Sciences, University of East Anglia, Norwich, United Kingdom; Department of Genetics and Genomic Sciences, Icahn School of Medicine at Mount Sinai, New York, NY, United States.; Department of Artificial Intelligence and Human Health, Icahn School of Medicine at Mount Sinai, New York, NY, United States.

**Author notes:** Correspondence: Ekin Kahraman and Kuan-lin Huang.

**Keywords:** SCENIC, GRNBoost2, gene regulatory networks, single-cell RNA sequencing, reproducibility, scikit-learn, early stopping, regulon

## Abstract

**Background:** SCENIC and its Python implementation, pySCENIC, are widely used to identify the transcription factors (TFs) that define cell states in single-cell RNA data. Their network step, GRNBoost2, adds regression trees for each gene until further trees stop improving predictions. Atlas-scale analyses can take hours and over 100 GB of memory.

**Results:** We present RustScenic, a compiled implementation of the SCENIC workflow. On 1.31 million mouse brain cells and 3,000 genes, it took 43 minutes and 7 GB vs. 180 minutes and 119 GB for pySCENIC, with 96% of the top-50 target overlap seen between replicate pySCENIC runs (94.0% to 96.5% across cell counts). Benchmarking exposed a silent change. With scikit-learn 1.3 or later, GRNBoost2 in pySCENIC and SCENIC+ compares prediction errors on different cells and stops after about 27 trees per gene. The timings above used this truncated training. At 100,000 cells, replicate pySCENIC runs shared only about 31 of each TF’s top 50 targets. A fixed budget of 250 trees raised this to about 43, and RustScenic remained three times faster with 95% less memory. Restoring the original rule raised the bone marrow regulons found in every run from 90 to 153, with little median change in lineage separation. Motif-pruned targets differed between tools, mainly because of a known pySCENIC indexing error. All methods, including simple correlation, recovered ChIP-seq-supported links only modestly better than chance.

**Conclusions:** SCENIC users should record their scikit-learn version and fitted tree counts, and consider a fixed training budget. RustScenic makes such runs practical, but more stable networks are not, by themselves, evidence of direct regulation.

## Background

Finding the transcription factors (TFs) that define each cell state is central to understanding development and disease. SCENIC and its Python implementation, pySCENIC, are widely used for this task and work in three steps [1,2]. First, GRNBoost2 [3] fits, for every gene, a model that predicts its expression from the expression of all TFs. The TFs that matter most become that gene’s candidate regulators. Second, motif analysis keeps the targets whose regulatory regions carry the TF’s binding motif, giving a regulon: a TF and its motif-supported target genes. Third, AUCell scores each regulon’s activity in every cell from how highly its targets rank among that cell’s expressed genes. SCENIC+ extends the approach to enhancers using paired RNA and chromatin accessibility profiles [4], and computes its TF-to-gene step with the same GRNBoost2 code.

Atlas-scale analyses strain both time and memory. On a panel of 3,000 genes from 1.31 million cells, pySCENIC needed three hours and 119 GB of memory in our benchmark. Other implementations have addressed different parts of this problem. The flashscenic preprint uses RegDiffusion for network inference and GPU-enabled PyTorch for motif enrichment and activity scoring [5]. The Python package epione.scenic reimplements SCENIC+ without Arboreto and reports identical output [6].

Here we present RustScenic, which keeps GRNBoost2 so that its networks remain comparable with existing pySCENIC analyses, and runs on ordinary CPUs. Comparing it with pySCENIC exposed a more general problem. The same pySCENIC release can fit very different numbers of trees depending on its version of scikit-learn, the machine-learning library that runs GRNBoost2; with recent versions, training stops after about 27 trees per gene. We first show how this happens and what it does to the reproducibility of networks and regulons. We then compare the two implementations at each stage, and finally ask whether more reproducible networks recover experimentally supported regulatory links.

## Results

### A scikit-learn update cuts GRNBoost2 training short in pySCENIC and SCENIC+

GRNBoost2 builds each gene’s model by adding small regression trees one at a time, and should stop once extra trees no longer improve predictions. It fits each tree to a random 90% of cells and measures prediction error on the remaining 10%. Arboreto, which pySCENIC uses to run GRNBoost2, stops when the mean improvement over the last 25 trees turns negative, checking first at tree 25 [7]. Up to scikit-learn 1.2, each improvement compared errors on the same held-out cells before and after adding a tree (the original rule).

In June 2023, scikit-learn 1.3 changed how it computes `oob_improvement_` [8], the per-tree improvement that Arboreto uses to decide when to stop. The current rule compares successive errors measured on different samples of cells, consistent with the documented comparison to the previous iteration. Arboreto still interprets the difference as a gain on the same cells. Averaged over 25 trees, the intermediate errors cancel, leaving only the difference between two random 10% samples of cells. That chance difference can stop training even when the model is still improving (Figure 1A).

**Figure 1.**
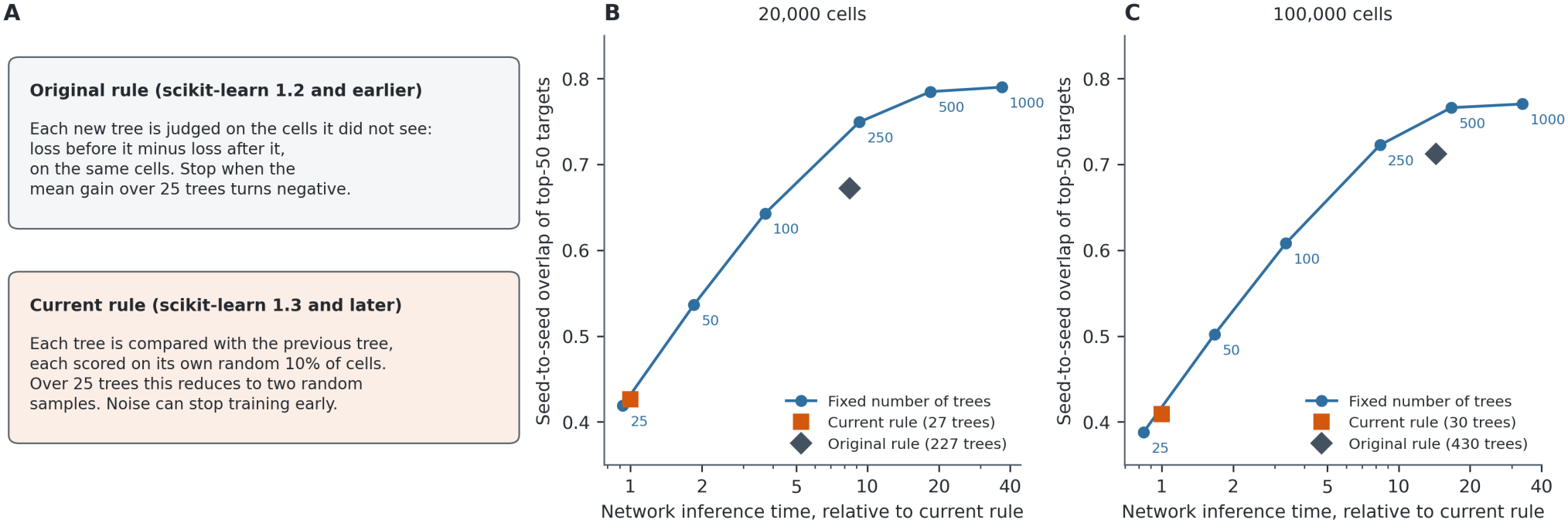
The stopping rule. (A) What each rule compares. (B, C) Reproducibility against cost in RustScenic 0.7.0 on the first 20,000 and 100,000 atlas cells: overlap (Jaccard index) of each TF’s top-50 targets between seeds, averaged over TFs and the three seed pairs, against network-inference time relative to the current rule. Blue, a fixed number of trees per gene with no early stopping (numbers give the trees); orange, current rule; grey, original rule (mean trees per gene in brackets).

Training therefore stops almost as early as the rule allows. With pySCENIC 0.12.1 the median number of trees per gene was 25 to 30 in every dataset we examined, against a minimum of 25 and a ceiling of 5,000, on scikit-learn 1.3.2 and 1.7.2; SCENIC+, which pins scikit-learn 1.3.2, fitted a median of 28 to 29 (Supplementary Notes 6 and 7). About 27 trees of three levels make at most about 190 splits per gene, each choosing among a random 10% of TFs, at a learning rate of 0.01, so which TFs receive any importance (the model’s measure of how much each TF contributes) is partly a matter of chance.

The installed version matters. A fresh pySCENIC installation can resolve to scikit-learn 1.3 or later, whereas the official pySCENIC 0.12.1 container uses scikit-learn 1.1.3 and retains the original rule (Supplementary Note 6). Two users running the same pySCENIC release can therefore obtain differently trained networks, with no warning. In SCENIC+ the affected step is GRNBoost2 inference of TF-to-gene links. A public ClrAttention commit dated 22 October 2026 had already identified the change and its effect on Arboreto [9]. Here we quantify the consequences across datasets and training budgets. In a separate test on synthetic data, pySCENIC fitted a median of 27 trees with scikit-learn 1.3.2 and 656 with 1.2.2. We reported reproductions to Arboreto #47, pySCENIC #646 and SCENIC+ #646. The upstream change is documented in scikit-learn pull request #24882 [8].

### Truncated training makes targets and regulons less reproducible with little median change in lineage separation

GRNBoost2 samples cells and TFs at random, so repeated runs differ, and a truncated model leaves more to chance. To measure this, we compared each TF’s top 50 targets between runs with different random seeds using the Jaccard index: the number of shared targets divided by the number in either list (0 for no overlap, 1 for identical lists). On 100,000 cells from a 1.3-million-cell mouse brain atlas [10] and a panel of 3,000 genes (described below), the mean index between pySCENIC runs was 0.451 under the current rule, about 31 shared targets out of 50. With 250 trees per gene it was 0.759, about 43 of 50 (Supplementary Tables S3 and S14). RustScenic runs gave 0.41 to 0.43 under the current rule (Table 1).

**Table 1.** Tree budgets in RustScenic 0.7.0, three seeds, 3,000-gene panel: mean trees per gene, network-inference time relative to the current rule, seed-to-seed overlap (Jaccard index) of top-50 targets and regulons found in all three seeds. Further values are in Supplementary Table S6.

| **Cells** | **Setting** | **Trees** | **Relative time** | **Jaccard** | **Regulons** |
|---|---|---|---|---|---|
| 20,000 | Current rule | 27 | 1.0 | 0.43 | 29 |
| 20,000 | 50 trees | 50 | 1.9 | 0.54 | 30 |
| 20,000 | 100 trees | 100 | 3.7 | 0.64 | 31 |
| 20,000 | 250 trees | 250 | 9.2 | 0.75 | 37 |
| 20,000 | 500 trees | 500 | 18.4 | 0.78 | 39 |
| 20,000 | 1,000 trees | 1,000 | 36.9 | 0.79 | 36 |
| 20,000 | Original rule | 227 | 8.4 | 0.67 | 44 |
| 100,000 | Current rule | 30 | 1.0 | 0.41 | 28 |
| 100,000 | 50 trees | 50 | 1.7 | 0.50 | 32 |
| 100,000 | 100 trees | 100 | 3.3 | 0.61 | 34 |
| 100,000 | 250 trees | 250 | 8.3 | 0.72 | 40 |
| 100,000 | 500 trees | 500 | 16.7 | 0.77 | 34 |
| 100,000 | 1,000 trees | 1,000 | 33.3 | 0.77 | 45 |
| 100,000 | Original rule | 430 | 14.4 | 0.71 | 47 |

Restoring the original rule had a similar effect. RustScenic offers the original check as an option (`early_stop_mode="paired_oob"`). On four BEELINE datasets [11] held back for confirmation (425 to 1,071 cells), the original rule fitted 5.9 to 6.5 times as many trees in both implementations. It raised the overlap between seeds 1.8-fold on average in RustScenic and 1.4- to 2.0-fold in Arboreto (Supplementary Note 8).

Longer training changed which regulons were recovered. In 20,000 bone marrow mononuclear cells (BMMC) [12], the number of signed regulons detected in all three pySCENIC seeds on the 5,000-gene panel rose from 90 under the current rule to 153 under the original rule. The two lists shared 79 names. Within shared regulons, mean target overlap between seeds rose from 0.275 to 0.467 (Supplementary Table S5).

An activating regulon for PAX5, a B-cell regulator, appeared in three seeds under the original rule and one under the current rule. In 5,000 cells, RustScenic recovered it in two seeds and one seed, respectively. To test how well regulon activity separated lineages in held-out donors, we measured the area under the receiver operating characteristic curve (AUROC). Across 56 pySCENIC regulator–seed pairs with a regulon under both rules, the median AUROC change was −0.0004. In 17 pairs, AUROC changed by more than 0.05 in either direction (Supplementary Notes 8 and 9). Restoring the original rule thus made regulons more reproducible with little change in median lineage separation.

### A fixed budget of 250 trees matched the original rule’s reproducibility at a predictable cost

The original rule is expensive. In RustScenic, whose networks closely match pySCENIC’s (see below), it cost 8.4 times as much network inference time as the current rule at 20,000 cells and 14.4 times as much at 100,000 (Table 1). One earlier build took 18.8 hours on all 1.31 million cells, a 28-fold increase (Supplementary Note 9). On the 3,000-gene panel we compared fixed budgets of 25 to 1,000 trees per gene. At 250 trees, seed-to-seed overlap of the top 50 targets reached 0.75 at 20,000 cells and 0.72 at 100,000, at 9.2 and 8.3 times the current rule’s cost (Figure 1B,C). Both tools multiply each target’s normalised feature importances by its fitted tree count, so when tree counts vary between genes, as under early stopping, the multiplier also shifts how a TF’s targets are ranked. Removing it from saved current-rule networks at 100,000 cells changed between-tool overlap from 0.424 to 0.413. At 250 trees, where every gene has the same count, the lists were unchanged (Supplementary Note 4).

The same budget did less for reproducibility after motif pruning. At 100,000 cells, mean target overlap within shared RustScenic regulons was 0.638 at 250 trees, 0.740 at 500 and 0.757 under the original rule. The counts of regulons found in all three seeds varied across budgets (Table 1 and Supplementary Table S6).

For reproducible top-50 target lists on this 3,000-gene panel we recommend 250 trees as a compromise between time and overlap. In RustScenic 0.7.0, use `grn_n_estimators=250` and `grn_early_stop_window=0` in `pipeline.run`. Set the normalised enrichment score (NES) cut-off with `cistarget_nes_threshold=3` and check that `n_pruned_regulons` is positive. If no regulons survive, `pipeline.run` issues a warning and automatically scores unfiltered candidates with AUCell. These scores lack motif support. Even with a common threshold, target selection differs between tools. For the original rule, set `grn_early_stop_mode="paired_oob"` and raise the pipeline’s tree ceiling above 500 to avoid capping long fits.

### RustScenic reproduces pySCENIC’s networks and activity scores

RustScenic implements three steps in Rust. It fits a GRNBoost2-style network in parallel over target genes, uses cisTarget motif rankings to prune candidate targets and scores regulon activity with AUCell. The steps can be run individually or together through `rustscenic.pipeline.run` or the command line. The paired RNA and accessibility workflow was outside this benchmark.

RustScenic uses the boosting settings of Arboreto, the package pySCENIC uses for GRNBoost2 [7]. Like scikit-learn [13], it searches for splits over distinct TF expression values. Only when a TF has more than 65,535 distinct values does RustScenic group them into bins; 3 of 256 TFs exceeded this limit in the full atlas. The compiled implementation does not call scikit-learn. A fresh installation resolved 15 other packages for RustScenic 0.7.0 and 71 for pySCENIC 0.12.1 (Table 2). Version 0.7.0 retains the current stopping rule to match Arboreto with recent scikit-learn versions. Its 500-tree ceiling and lack of an NES cut-off are inherited pipeline defaults that predate the fixed-budget comparison.

**Table 2.** pySCENIC and RustScenic, in the releases tested, and what a fresh dependency resolution gave on 23 November 2026 (Supplementary Note 6). The current stopping rule is the behaviour since scikit-learn 1.3; the original rule, that of earlier versions (see above). Settings of the benchmarked runs are in Supplementary Note 3.

| **Feature** | **pySCENIC 0.12.1** | **RustScenic 0.7.0** |
|---|---|---|
| TF-to-gene network | GRNBoost2 (Arboreto, scikit-learn) | GRNBoost2-style boosting, compiled |
| Regulon selection | Motif enrichment of coexpression modules | Motif enrichment of coexpression modules |
| Activity scoring | AUCell | AUCell |
| Declared dependencies | 27 direct | 5 direct |
| Other packages in a fresh resolution | 71 | 15 |
| scikit-learn in fresh resolution | 1.7.2 (newest for Python 3.10) | Not used |
| scikit-learn in same-node benchmark | 1.3.2 | Not used |
| GRNBoost2 stopping rule | Current (scikit-learn 1.3 and later) | Current by default; original optional |

Because repeated runs of the same tool differ, we judged RustScenic against pySCENIC’s own run-to-run variation. We divided the mean top-50 overlap between RustScenic and pySCENIC by the mean overlap between pySCENIC runs with different seeds. This fidelity ratio is 1 when RustScenic’s networks are as similar to pySCENIC’s as two pySCENIC runs are to each other. We set 0.90 as the threshold for agreement in an earlier, pre-specified test of version 0.6.1 (Supplementary Note 9). We used three seeds per tool and a fixed random ordering of the 1,306,127 cells in the mouse brain atlas [10].

With the current stopping rule on 3,000 genes, the fidelity ratio was 0.948 for the first 20,000 cells (95% interval over TFs 0.935 to 0.962), 0.940 at 100,000 (0.928 to 0.953), 0.965 at 500,000 (0.954 to 0.976) and 0.963 with all cells (0.954 to 0.973). On the full panel of 9,612 genes at 100,000 cells, the ratio was 0.965 (0.958 to 0.972). Longer target lists generally gave higher ratios (Figure 2A,B and Supplementary Tables S3 and S16). Fidelity held at the longer budget. At 100,000 cells and 3,000 genes, fixing both tools at 250 trees per gene raised between-tool overlap from 0.424 to 0.735 and within-pySCENIC overlap from 0.451 to 0.759. The resulting fidelity ratio was 0.968 (0.959 to 0.976, Supplementary Table S14).

**Figure 2.**
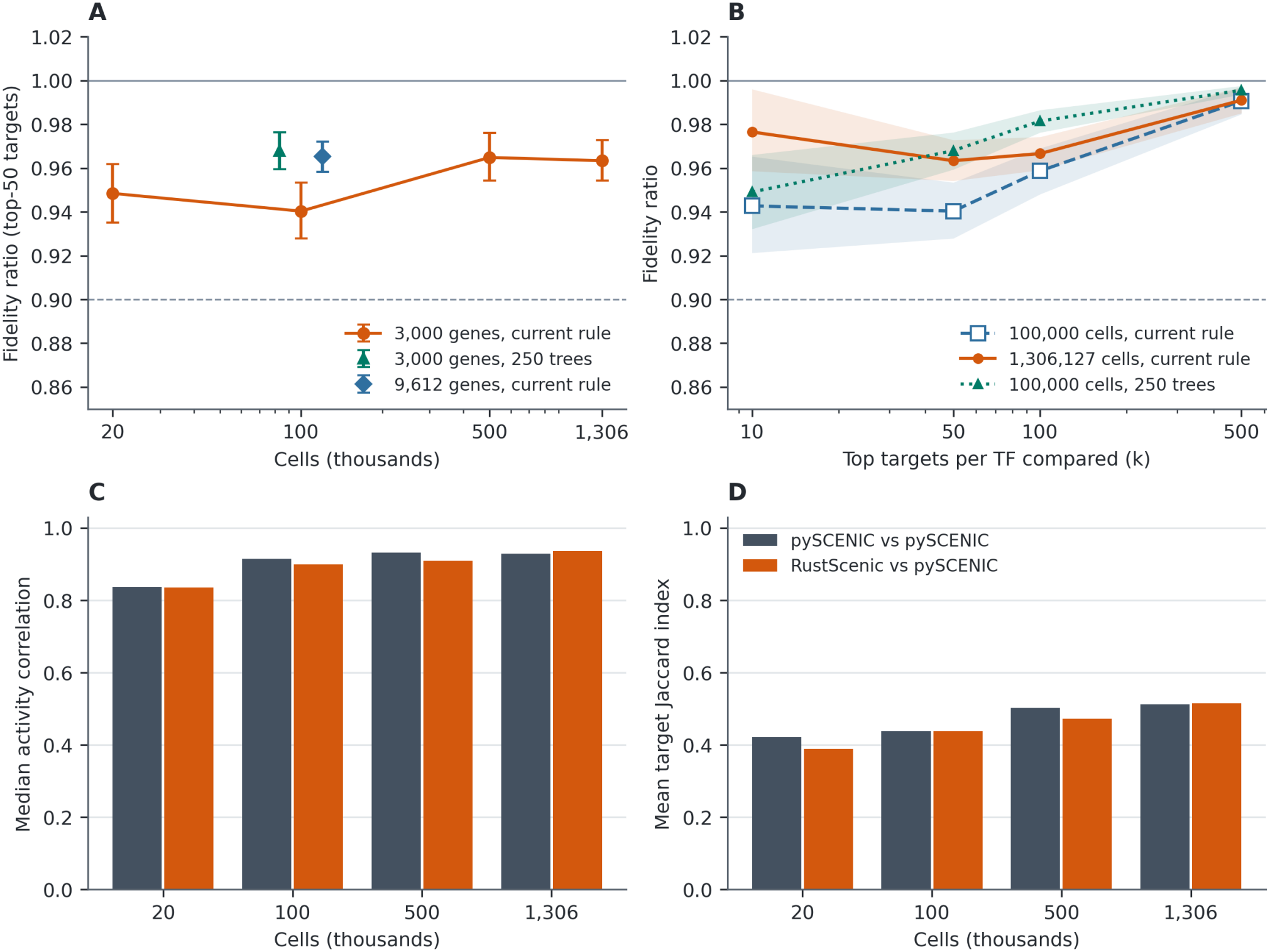
Agreement between RustScenic 0.7.0 and pySCENIC 0.12.1 over three seeds per tool. (A) Top-50 fidelity with 95% intervals from resampling TFs. Orange circles show the current rule on 3,000 genes, blue diamonds the current rule on 9,612 genes and green triangles 250 trees on 3,000 genes. The last two points are offset at 100,000 cells. The dashed line marks the 0.90 criterion and the solid line marks 1. (B) Fidelity for 10 to 500 targets per TF on 3,000 genes. Squares and circles show the current rule at 100,000 and 1,306,127 cells respectively. Triangles show 250 trees at 100,000 cells. Shading indicates 95% intervals. (C, D) Both sets of networks from the current rule on 3,000 genes underwent the same pruning and scoring in RustScenic. Bars show the median activity correlation across shared regulons scored on 10,000 cells (C) and the mean target Jaccard index within shared regulons (D), both averaged over seed pairs. Grey compares pySCENIC seeds and orange compares tools.

RustScenic’s own seed-to-seed overlap was lower than pySCENIC’s at both budgets (0.409 and 0.723). The gap persisted at 250 trees, when fitted tree counts were identical. Its cause remains unresolved.

To isolate the effect of the inferred network, we used RustScenic to prune and score both tools’ networks on the 3,000-gene panel under the current rule. For each network pair we took the median activity correlation across shared regulons. At 100,000 cells this averaged 0.899 between tools and 0.915 between pySCENIC seeds. Across cell counts these averages ranged from 0.84 to 0.94 and 0.84 to 0.93, respectively (Figure 2C and Supplementary Note 4). Figure 2D shows target overlap within the same shared regulons.

Reaching this agreement required one change. Earlier RustScenic builds grouped each TF’s expression values into at most 255 bins, a common speed-up in gradient-boosting libraries such as LightGBM [14]. With 20,000 or more cells, each bin held many distinct values, and in a test whose criteria we had fixed in advance the fidelity ratio fell to 0.74 to 0.84 in three of four checks. Binning each TF’s values exactly, the default since version 0.7.0, removed the shortfall at a cost of 5% to 8.5% more inference time in a laptop measurement (Supplementary Notes 5 and 9). Any reimplementation of GRNBoost2 that uses histogram-based boosting should check for this loss of fidelity. All RustScenic measurements use release 0.7.0 unless an earlier build is named.

### Motif-pruned targets differ, mainly because of an indexing error in pySCENIC

Agreement was much weaker after motif pruning. To isolate pruning from network inference, we gave both tools the same sets of candidate targets, or modules, for each of three RustScenic networks trained on 100,000 cells under the current rule. Normalised enrichment scores (NES) agreed closely across shared motifs (Pearson correlation above 0.99999 in each run). The tools largely agreed on which TFs had activating or repressing regulons (Jaccard index 0.93 to 1.00), but mean target overlap within those regulons was only 0.36 to 0.39. Just 3 of 158 matched regulon pairs had identical targets.

Most of this difference came from a previously reported indexing error in pySCENIC 0.12.1. After sorting motif annotations, pySCENIC can pair a motif with another motif’s recovery curve, the curve it uses to decide which target genes to keep (issue #635 [15]). In our runs, 726 of 732 enriched motifs (99%) were paired with another motif’s gene rankings, close to the 280 of 283 (98.9%) reported in human peripheral blood mononuclear cells [15]. As of 19 December 2026, the proposed fix (pull request #636 [16]) remained open and had not been released. In a diagnostic analysis, we selected the vectors by motif identifier and recalculated the curves. Enrichment scores were unchanged, but mean target overlap with RustScenic rose from 0.36–0.39 with the released code to 0.911, 0.911 and 0.913 in the three runs. The released pySCENIC code, not RustScenic, therefore accounts for most of the difference in pruned targets. We retained the released code for all primary comparisons. The two AUCell implementations were numerically equivalent: given the same regulons and tie order, median per-cell correlations exceeded 0.999999 in every run. All 1.59 million scores agreed to within 3 × 10^−8^ (Supplementary Note 4).

Run end to end, the two workflows therefore still produced different regulons, even at the same tree budget and NES cut-off. Across the nine cross-tool seed pairs at 250 trees, the mean target Jaccard index within shared regulons was 0.344. It was 0.592 between pySCENIC seeds and 0.635 between RustScenic seeds.

None of 367 matched target sets was identical across tools. The mean of the pairwise median activity correlations was 0.779. These comparisons used the released pySCENIC code and so include its indexing error, as well as differences in module selection, pruning and how each tool breaks ties in expression (Supplementary Note 4).

### RustScenic ran 3 to 12 times faster with 86% to 96% less peak memory

Each job ran both tools consecutively on the same node with 16 CPU cores. RustScenic used its Python pipeline. We called pySCENIC functions with the settings of our earlier benchmarks (Methods). Both tools read the same public cisTarget database. Our 3,000-gene panel comprised the 256 most variable TFs and the 2,744 most variable other genes, ranked by variance divided by mean normalised expression in 20,000 sampled cells. Only 4% of expression values were non-zero. On the denser full panel of 9,612 genes at 100,000 cells under the current rule, the median workflow speed-up was 11.55-fold (Table 3).

**Table 3.** Same-node workflow comparisons on 16 cores. The first row uses 250 trees and NES 3 in both tools. All other rows (“short”) use the current rule and tool-specific motif filters. Times and peak process-tree proportional set sizes are medians of three seeds. Speed-ups and memory savings are medians of within-seed comparisons. For example, the three workflow speed-ups at 20,000 cells were 4.28, 3.65 and 3.53.

| **Cells and training** | **Genes, TFs** | **RustScenic (min, GB)** | **pySCENIC (min, GB)** | **Speed-up** | **Memory saving** | **Network inference: speed-up, memory saving** |
|---|---|---|---|---|---|---|
| 100,000 fixed | 3,000, 256 | 16.01, 0.72 | 48.99, 14.62 | 3.06 | 95.1% | 2.98, 62% |
| 20,000 short | 3,000, 256 | 0.49, 0.58 | 1.93, 13.63 | 3.65 | 95.6% | 3.20, 72% |
| 100,000 short | 3,000, 256 | 2.06, 0.99 | 7.65, 14.44 | 3.66 | 93.2% | 3.14, 64% |
| 500,000 short | 3,000, 256 | 13.26, 2.79 | 49.62, 45.81 | 3.80 | 93.9% | 3.36, 58% |
| 1,306,127 short | 3,000, 256 | 42.98, 6.98 | 180.03, 119.22 | 4.19 | 94.1% | 3.87, 55% |
| 100,000 short | 9,612, 913 | 24.34, 4.32 | 281.02, 30.77 | 11.55 | 85.9% | 11.65, 61% |

At 100,000 cells on the 3,000-gene panel, both tools fitted exactly 250 trees for every gene in all three seeds and applied an NES cut-off of 3. RustScenic took 16.01 minutes and 0.72 GB, compared with 48.99 minutes and 14.62 GB for pySCENIC. The median paired speed-up was 3.06-fold (range 3.05 to 3.10), with 95.1% lower sampled peak memory. Network inference alone was 2.98 times faster with 61.8% lower sampled peak memory (Table 3 and Supplementary Table S14). We did not run this 250-tree comparison at 1.31 million cells.

Under the current stopping rule on the same gene panel, RustScenic was 3.6 to 4.2 times faster across cell counts, with 93% to 96% less peak memory (Table 3, Figure 3). With all 1,306,127 cells it took a median of 43.0 minutes and 7.0 GB, against 180.0 minutes and 119.2 GB for pySCENIC; network inference accounted for 90% of pySCENIC’s time and 98% of RustScenic’s. Network inference was 3.1 to 3.9 times faster in RustScenic with 55% to 72% less memory. pySCENIC’s peak memory came from motif pruning at 20,000 and 100,000 cells, because each of its 16 workers loads its own copy of the motif database, and from 500,000 cells onwards from module building and AUCell, which use a dense copy of the expression matrix.

**Figure 3.**
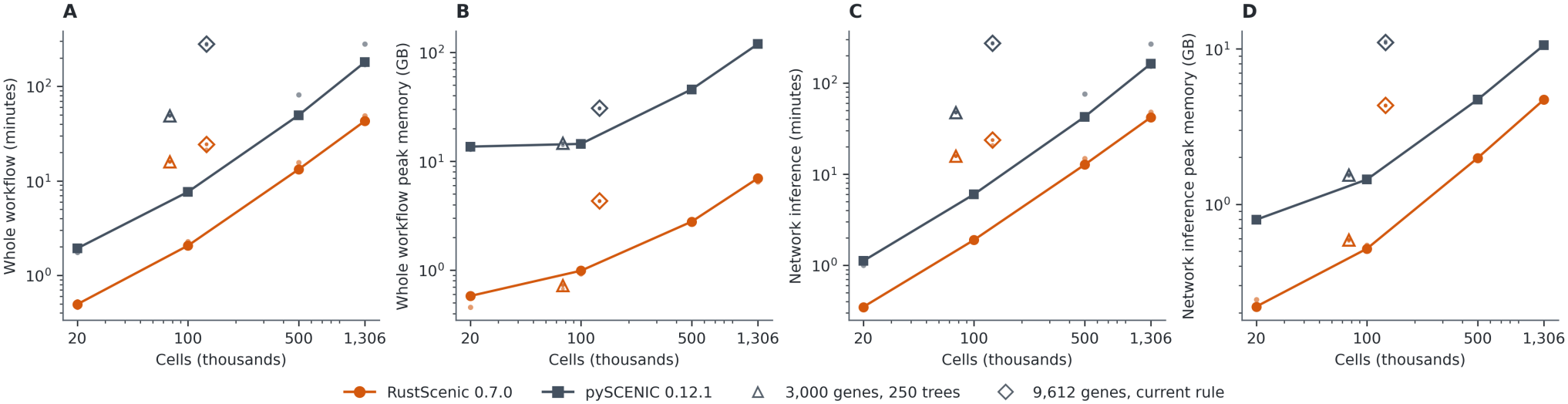
Wall time and sampled peak memory on logarithmic axes for the whole workflow (A, B) and network inference (C, D). Each seed pairs both tools on one node. Small dots show individual runs, which often overlap. Lines join three-seed medians for 3,000 genes under the current rule. At 100,000 cells, triangles mark medians for 3,000 genes at 250 trees and diamonds for 9,612 genes under the current rule. The symbols are offset for clarity.

### The speed-up reached 11.5-fold on the denser full gene panel

The full panel, chosen with the SCENIC protocol’s own gene filter, included all 9,612 genes passing the expression and database filters at 100,000 cells, including 913 TFs. Here 20% of expression values were non-zero. Under the current rule, the three paired workflow speed-ups were 13.13, 11.21 and 11.55, with a median of 11.55. Network inference was 11.65 times faster in RustScenic (Supplementary Table S16).

Expression density, more than TF count, drove this larger speed-up. To separate the two, we held the 9,612 genes and first 20,000 cells fixed. We compared 256 with 913 TFs before and after randomly thinning non-zero entries. At the original density, median paired speed-ups for network inference were 10.04 and 11.06 respectively. At 4% density they were 2.32 and 2.30. Thinning reduced pySCENIC’s inference time much more than RustScenic’s (Supplementary Table S15). It also changed expression distributions. The comparison implicates density in this setting but cannot fully explain the difference between panels at 100,000 cells.

Memory for network inference grew with the number of non-zero expression values: peak memory divided by the number of non-zero values was about 23 to 33 GB per billion in the larger runs (Supplementary Note 3). The 3,000-gene atlas panel has 0.16 billion non-zero values. On a ten-core laptop with 16 GB of memory, network inference for all 1.31 million cells took 1.5 hours and 4.7 GB of maximum resident memory (0.7.0 release candidate, whose 20,000-cell networks the released wheel reproduced bit for bit; Supplementary Note 5). Extrapolating the observed density to all cells and 9,612 genes gives about 2.5 billion non-zero values and an estimated 55 to 85 GB for network inference. We did not measure that configuration.

### Predicted links recovered experimental references only modestly better than chance

Three kinds of evidence need to be kept apart. GRNBoost2 tests whether a TF’s expression predicts a gene’s expression. Binding, measured by chromatin immunoprecipitation (ChIP-seq), need not change the gene’s expression, and a gene that changes when the TF is perturbed may respond indirectly. We tested regulons against each, with simple absolute Pearson correlation in place of GRNBoost2 as a baseline. Performance is given as AUROC, where 0.5 is chance and 1 perfect ranking, or as average precision, which a random ranking scores at the reference’s prevalence.

Longer training made target lists more reproducible, but support for individual links remained weak on the available references. Across 16 related BEELINE references [11], absolute correlation matched or exceeded the average precision of both GRNBoost2 implementations on 13 under the current rule and six under the original rule. A separate comparison measured the effect of changing the stopping rule within RustScenic. On the cell-type-specific ChIP-seq references for the four confirmation datasets, mean average precision increased by 0.0034 from the current to the original rule (post hoc 95% TF-bootstrap interval −0.0026 to +0.0082, Supplementary Note 8). On the three ChIP-seq references in Figure 4, every method, including absolute correlation, scored close to a random ranking; only the perturbation reference showed a clearer signal. The gene panels covered just 1% to 4% of each reference’s links. Assigning zero to discarded links lowered mean average precision in all eight tool-by-reference comparisons. The largest decreases were on the mouse embryonic stem cell perturbation reference, from 0.137 to 0.117 for RustScenic and from 0.140 to 0.118 for pySCENIC. At equal numbers of links per TF, however, pruning retained more reference hits than the unpruned ranking in six of the eight comparisons (Supplementary Note 11).

**Figure 4.**
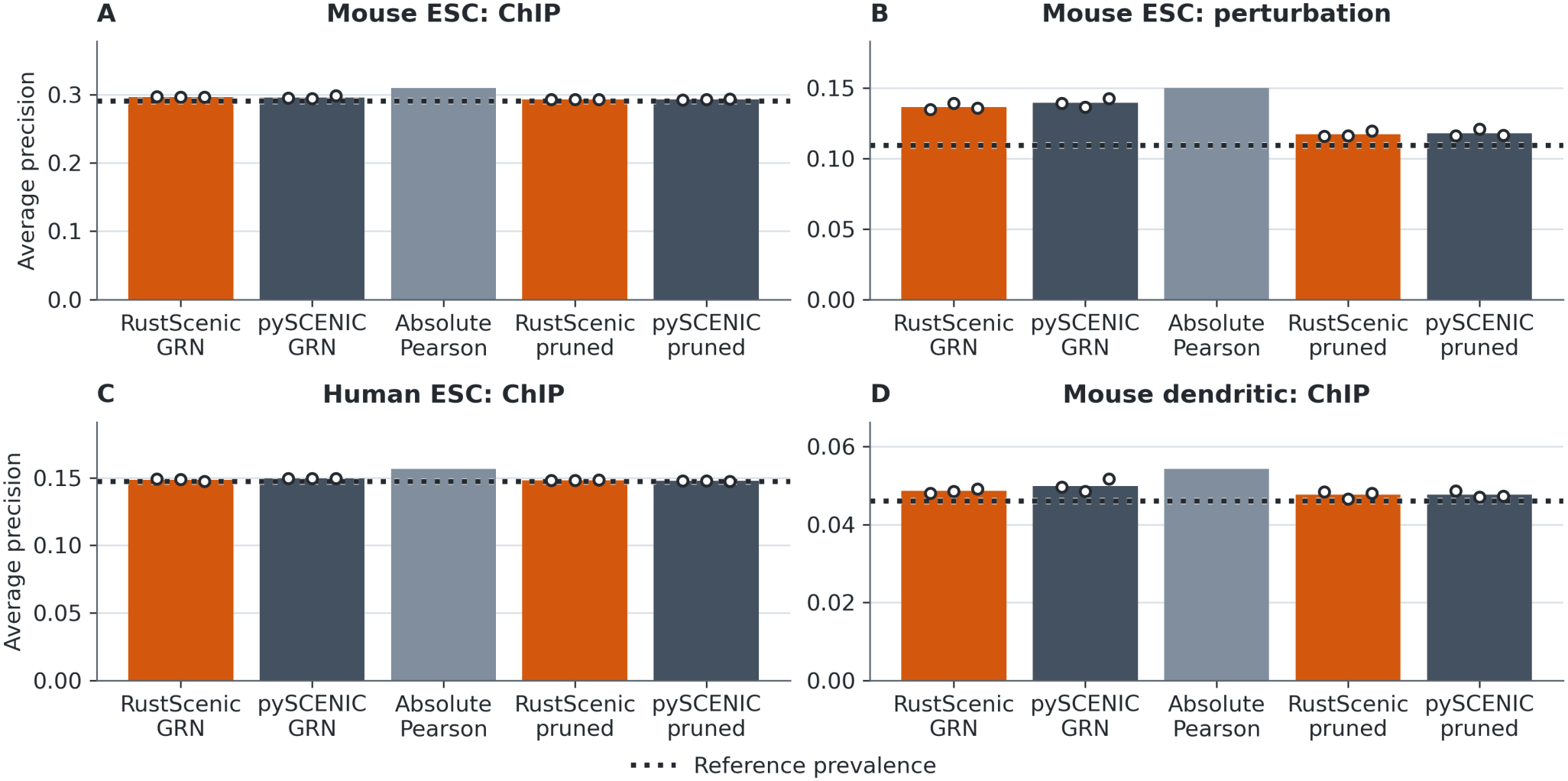
Recovery of experimentally supported links: (A) mouse embryonic stem cell ChIP-seq, (B) mouse embryonic stem cell loss- and gain-of-function, (C) human embryonic stem cell ChIP-seq and (D) mouse dendritic cell ChIP-seq references.

BEELINE reported limited recovery before scikit-learn 1.3 [11]. We reused its data with different gene panels, making this a partial reproduction. For mouse embryonic stem cell binding, original-rule GRNBoost2 gave an area under the precision–recall curve (AUPRC) of 1.05 times the random baseline and an early precision ratio of 1.04, close to BEELINE’s 1.1 and 1.05. For mouse dendritic cells the ratios were 1.20 and 1.54, compared with 1.0 and 0.94 (Supplementary Note 11). Thus truncation alone cannot explain limited link recovery. Other benchmarks also found that simple predictors can be competitive [17,18].

### Regulon activity ranked activated TFs above chance, but the knockdown result depended on the calculation

We asked whether a change in regulon activity identified the perturbed TF [19,20]. This analysis was post hoc. We designed it after building networks from control cells. For each perturbation we scored activating regulons on expression changes relative to held-out controls. We pooled the signed scores across perturbations to calculate AUROC (Methods). Only 7 to 11 of 41 activated TFs and 19 to 28 of 197 knocked-down TFs had a scorable regulon per network, so most perturbed TFs could not be evaluated.

After CRISPR activation in K562 cells [21], mean AUROCs were 0.78 for RustScenic, 0.82 for pySCENIC and 0.65 for correlation regulons. After CRISPR interference targeting essential genes [22], the corresponding values were 0.42, 0.41 and 0.46. In the knockdown screen the median counts per TF and batch were three perturbed cells and 46 controls. Because the perturbed groups were so small, taking logarithms before averaging across batches could affect them differently from the controls.

In a post hoc check, we averaged normalised expression across batches before taking logarithms. Knockdown AUROCs rose to 0.57, 0.55 and 0.62. All six RustScenic and pySCENIC seed-specific intervals included 0.5. Activation AUROCs changed less, to 0.80, 0.84 and 0.70 (Figure 5A,B and Supplementary Tables S10 and S17). The apparent reversal after knockdown, with AUROCs below 0.5, depended on the calculation and does not show that targets rose after knockdown. The two screens also used different module definitions (Supplementary Note 13).

**Figure 5.**
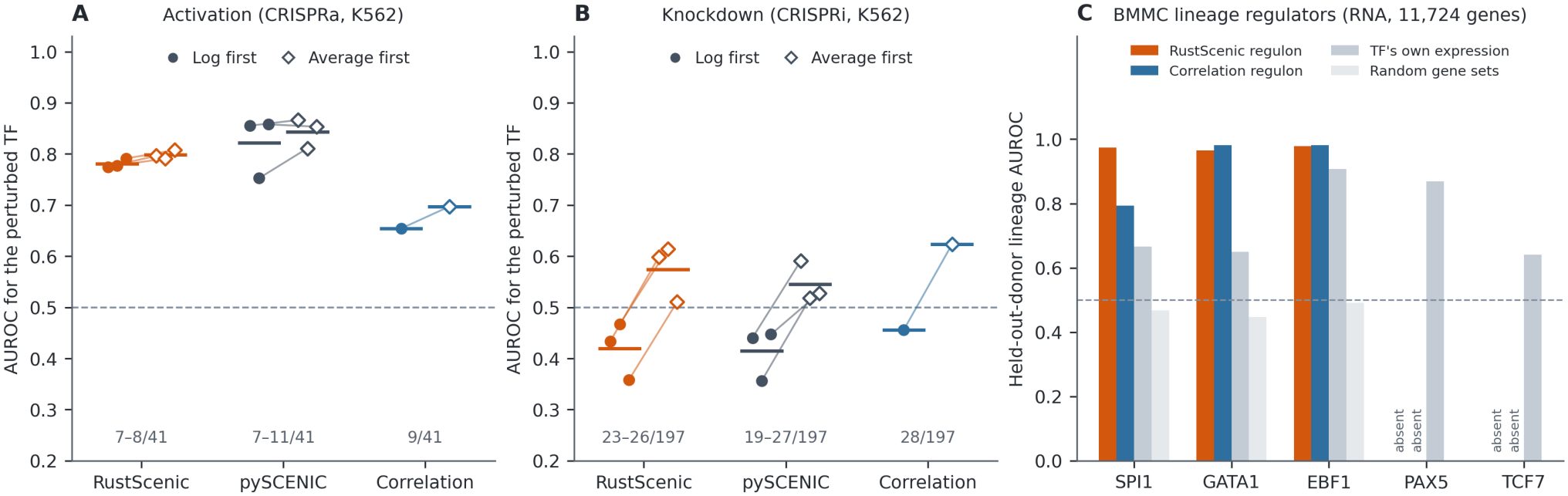
Regulon activity in perturbation screens and held-out donors. (A, B) AUROC for distinguishing the perturbed TF’s regulon from other regulons in K562 cells after activation [21] or knockdown [22]. Circles show log contrasts averaged across batches. Diamonds show contrasts calculated after averaging counts per million. Lines connect the same network. Horizontal bars show means across three seeds per tool or the single correlation network. Fractions give the range of covered TF counts over the number eligible. (C) Mean lineage AUROC over three held-out donors for five regulators selected in advance, using one BMMC network per method (11,724 genes and 1,069 TFs). ‘Absent’ means no activating regulon passed pruning. Dashed lines mark chance.

Bars show mean average precision over three seeds and dots the individual seeds (absolute Pearson correlation does not depend on the seed); dotted lines show the reference’s prevalence, which a random ranking scores. “pySCENIC GRN” (gene regulatory network) is Arboreto’s GRNBoost2 as called by pySCENIC, before motif pruning. “Pruned” scores retain the links supported by that tool’s motif analysis and give all other candidate links a score of zero. Both GRNBoost2 implementations used the current rule. The gene panels covered 1% to 4% of each reference’s links (Supplementary Note 11).

Regulon activity also separated cell lineages in donors that no network had seen. On BMMC RNA from three held-out donors, with 11,724 genes and 1,069 TFs (one seed), the SPI1 (myeloid), GATA1 (erythroid) and EBF1 (B-cell) regulons reached AUROCs of 0.974, 0.965 and 0.978, against 0.67, 0.65 and 0.91 for each TF’s own expression and 0.45 to 0.49 for random gene sets (Figure 5C). Correlation regulons, built by the same procedure, did as well for GATA1 (0.981) and EBF1 (0.982) but not for SPI1 (0.793). Across 29 further lineage regulators, 18 RustScenic regulons and 15 correlation regulons reached an AUROC of at least 0.8 (Supplementary Note 15). Neither approach produced an activating PAX5 regulon, and only a repressing TCF7 regulon passed pruning in RustScenic; for RustScenic, PAX5 had 2,103 network links but no activating module passed motif pruning (Supplementary Note 14).

On 100,000 atlas cells, absolute Pearson correlation took 0.7 seconds on a laptop and regulon construction took 4.9 seconds, against 2.1 minutes for the whole RustScenic workflow on a 16-core node (Table 3). Under common RustScenic processing, correlation networks shared as many signed regulon names with pySCENIC as pySCENIC seeds shared with each other (overlap 0.49 versus 0.48), with lower target overlap (0.30 versus 0.44) and activity correlation (0.84 versus 0.92, Supplementary Note 15). Coverage differed by method. Only three activated TFs had an eligible regulon in every network. Restricting the original analysis to these three gave mean AUROCs of 0.85, 0.87 and 0.90 for RustScenic, pySCENIC and correlation. These small, differently selected groups cannot support a ranking of methods.

## Discussion

Since scikit-learn 1.3, a change in the definition of out-of-bag improvement has shortened GRNBoost2 training in affected pySCENIC installations and in the TF-to-gene step of SCENIC+, typically to about 27 trees per gene. Users of the same pySCENIC release can therefore obtain different networks depending only on their software environment, without any warning. In our data, truncation made results less stable.

Replicate runs shared fewer top targets and fewer regulons, whereas median lineage separation changed little. Restoring the original rule changed RustScenic’s mean average precision on the four cell-type-specific ChIP-seq references by +0.0034 (95% interval −0.0026 to +0.0082). Conclusions that rest on which regulons were found, or on their individual target genes, are therefore the most exposed. Activity scores of regulons found in both runs remained well correlated under the current rule (0.84 to 0.93 between pySCENIC seeds). We recommend that users record, and publications report, the installed scikit-learn version, stopping rule and fitted tree counts. Installations with scikit-learn 1.2 or earlier, including the official pySCENIC 0.12.1 container, retain the original rule, but its cost grows with cell count. In RustScenic, fixing the budget at 250 trees improved top-50 reproducibility on the 3,000-gene panel at a predictable cost. We did not establish an optimal budget for other panels or for motif-pruned targets.

RustScenic 0.7.0 ran a 1.31-million-cell SCENIC analysis on a single 16-core node in 43 minutes and 7 GB of memory, whereas pySCENIC needed 180 minutes and 119 GB. At 100,000 cells on the 3,000-gene panel, its speed advantage persisted when both tools fitted 250 trees and applied an NES cut-off of 3, although the longer training was costly in both tools. Network inference and activity scoring agreed closely between the implementations; motif pruning did not. Under the current rule, the two workflows also used different motif filters, because RustScenic 0.7.0 applies no NES threshold by default, and matching that threshold still left a large discrepancy in retained targets. Correcting pySCENIC’s motif alignment removed most of the discrepancy when both tools pruned identical modules. Some differences remain expected because pySCENIC uses the leading edge of a motif’s recovery curve and RustScenic uses a fixed rank fraction. Any evaluation that used pySCENIC-pruned targets, including the pruned bars of Figure 4, describes the released implementation. The ordering error occurs after network inference and cannot account for early stopping or the unpruned link results. Close agreement of activity scores for fixed gene sets therefore does not make the two workflows interchangeable.

Reproducible is not the same as correct. On the available references, predicted links were recovered only modestly better than chance under either stopping rule, which gives limited support for interpreting a predicted link as direct regulation. Repeating a link across seeds measures stability. Establishing a specific regulatory effect requires independent evidence. Regulon activity gave clearer signals. It distinguished some lineages in unseen donors and ranked activated TFs above chance, although few TFs were covered by every network and the knockdown result depended on how we combined batches.

Simple correlation was a strong baseline. It ran in seconds, and its regulons performed similarly to GRNBoost2 regulons on several tests. Two results indicate what GRNBoost2 can add. On BEELINE, correlation matched or exceeded both GRNBoost2 implementations on 13 of 16 references under the current rule but on only six under the original rule. The differences in average precision were small, but they suggest that any advantage of GRNBoost2 over correlation depends on adequate training. In held-out donors, the SPI1 regulon separated myeloid cells better when built from the RustScenic network than from correlation (AUROC 0.974 against 0.793). We suggest reporting a correlation baseline alongside SCENIC results. RustScenic retains GRNBoost2 so that its output stays comparable with existing SCENIC analyses.

This study has limitations. Performance was measured on one atlas and one full-panel subset of it. Within the mouse brain atlas, we tested tree budgets only on the 3,000-gene panel, where seed-to-seed overlap is higher than on the full panel (0.451 against 0.327 within pySCENIC under the current rule at 100,000 cells). Some jobs shared nodes, including two full-atlas jobs and one fixed-budget job. Within-job comparisons reduce hardware differences but cannot exclude contention (Supplementary Note 3). pySCENIC was run through function calls with the settings of our earlier benchmarks, which differ from its command-line defaults (Methods), so whole-workflow timings may not match stock command-line runs.

Most perturbed TFs had no regulon, so the perturbation benchmark rests on 7 to 28 TFs per screen, and the two screens used different module definitions. The lineage test rests on one seed and three held-out donors. The matched pruning test used three networks from a single panel and the scoring test sampled 10,000 cells. We did not benchmark RustScenic’s paired RNA and accessibility workflow. The 16 BEELINE references share datasets and reference types and are not independent. These analyses used data examined during development, so they repeat earlier analyses with the released version rather than confirm them on new data.

## Conclusions

GRNBoost2 in SCENIC+, and in pySCENIC installations with scikit-learn 1.3 or later, stops after about 27 trees per gene, which makes target lists and regulons less reproducible. Recording the scikit-learn version, training budget and pruning settings is essential for interpreting a network. Fixing training at 250 trees improved target reproducibility on the 3,000-gene panel at 20,000 and 100,000 cells. RustScenic ran 3 to 12 times faster than pySCENIC with 86% to 96% less peak memory, both at atlas scale under the current rule and at a fixed 250 trees per gene on 100,000 cells. Neither more stable target lists nor closely matched activity scores establish the validity of individual regulatory links.

## Methods

### Software and hardware

We benchmarked the published RustScenic 0.7.0 PyPI wheel [23], compiled with Rust 1.100.0, with exact binning up to the limit described in Results. pySCENIC 0.12.1 [24], Arboreto 0.1.6 [7], scikit-learn 1.3.2, ctxcore 0.2.0, Dask 2023.4.1, NumPy 1.23.5 and pandas 1.5.3 were installed with RustScenic in one environment on Python 3.11.8, every package pinned by hash (lock file in the evidence directory). The compiler version was read from the wheel’s library. Benchmarks ran on the Minerva cluster [25] as jobs of its batch scheduler (LSF) with 16 CPU cores on one node, both tools in the same job. Nodes had Intel Xeon Platinum 8568Y+, 8268 or 8358 processors, 1.35 to 1.62 TB of physical memory per node and Linux 5.14 (Supplementary Note 2). The laptop run used an Apple M5 laptop with ten cores and 16 GB of memory. Earlier analyses cited from the supplement used the same cluster unless stated there.

### Data

The atlas is the 10x Genomics 1.3-million-cell mouse brain dataset from embryonic day 18 (E18) [10]. Counts were normalised to 10,000 per cell, using each cell’s total over all genes, then log-transformed. Cells were put in one fixed random order (seed 20261028), and runs with fewer cells use the first cells of that order. The 3,000-gene panel holds the 256 most variable TFs of the SCENIC mouse TF list (bundled with RustScenic) and the 2,744 most variable other genes, ranked by variance divided by mean of normalised expression among genes detected in at least 50 of 20,000 sampled cells, excluding mitochondrial and ribosomal protein genes and genes absent from the cisTarget database. The full panel holds the first 100,000 cells and every gene with at least 3,000 unique molecular identifiers (UMIs) in total that is detected in at least 1% of those cells and present in the database (the gene filter of the SCENIC protocol [2]), 9,612 genes, of which 913 are on the SCENIC mouse TF list.

For the BMMC stopping-rule comparison [12], we used 20,000 training cells from seven donors and 10,000 evaluation cells from three other donors. We retained genes detected in at least 1% of training cells with non-zero expression variance. The 5,000-gene panel comprised all 1,069 retained TFs on the SCENIC human list and the 3,931 other retained genes with the highest variance. The RustScenic PAX5 check reused the 5,000-cell training subset from the earlier development experiment (Supplementary Note 8). The separate lineage analysis used 11,724 genes (Supplementary Note 14). The BEELINE datasets [11,26] and perturbation screens [21,22,27] were prepared as before (Supplementary Notes 11, 12 and 14).

### Same-node benchmark

Under the current rule, RustScenic ran `rustscenic.pipeline.run` with the TF list, the cisTarget gene database file, its motif annotations and `grn_n_estimators=5000`, otherwise with the 0.7.0 defaults, including no NES cut-off. No gene reached 500 trees, so raising the default ceiling from 500 to 5,000 did not affect the fits. pySCENIC ran Arboreto’s per-gene GRNBoost2 fit over 16 processes, then `modules_from_adjacencies` (top 50 targets per TF and direction, correlation threshold 0.03, at least 10 genes), `prune2df` (rank threshold 1,500, area-under-the-curve fraction 0.05, normalised enrichment score 3, 16 workers) and `aucell` (top 5% of ranked genes, unweighted, 16 workers) on its dense expression table, the settings of our earlier benchmarks, which differ from pySCENIC’s command-line defaults (for example a rank threshold of 5,000 and further module definitions). The function-level driver let us control the number of workers, retain per-target tree counts and measure network inference separately from motif pruning and scoring. We kept the module definitions and thresholds of the earlier benchmarks to compare successive RustScenic versions on the same task. Whole-workflow timings therefore describe these settings and exclude any cost of launching separate command-line stages. Both read the public mm10 cisTarget gene ranking database (10 kb up- and downstream, v10 clustered motifs) and the `v10nr_clust` motif annotations [28]. For the fixed-budget comparison, RustScenic used 250 trees with early stopping disabled and NES 3. Arboreto used a ceiling of 250 with its first stopping check at 251. Both workflows retained their other settings. RustScenic ran first for seeds 777 and 779 and second for 778. The network-only density experiment varied the order within each seed (Supplementary Note 3). Time is the wall-clock time of each tool’s whole process, from start-up, including imports and loading the matrix, to writing results. Memory is the peak proportional set size of all processes, sampled at nominal one-second intervals and assigned to steps by stage labels. We report medians of paired time ratios (pySCENIC divided by RustScenic) and percentage reductions in peak memory relative to pySCENIC.

### Agreement

The fidelity ratio is the mean per-TF Jaccard index of up to k targets per TF (positive importance, self-targets removed, ties broken by name) between RustScenic and pySCENIC over all nine seed pairs, divided by the same mean between pySCENIC seeds over three pairs. The 95% intervals resample TFs 2,000 times and do not capture variation between seeds. For Figure 2C,D we processed the current-rule networks on 3,000genes with one procedure (RustScenic 0.7.0’s staged functions: correlation threshold 0.03, top 50 targets per TF and direction, at least 10 genes, enrichment score 3, at least 5 genes, the database’s rankings for the 3,000 panel genes, scored against the original 24,130-gene ranking), and scored them with AUCell on a fixed sample of 10,000 cells.

We also compared the signed regulons and activity scores returned by each workflow, matching names within each seed pair (Supplementary Note 4). In separate post hoc tests we passed identical signed modules to each pruning implementation, then passed identical pySCENIC regulons to both AUCell implementations. We compared motif NES, signed regulon names, target membership, activity correlations and absolute score differences (Supplementary Note 4). For comparison with BEELINE we divided trapezoidal AUPRC and precision among the highest-ranked links by the fraction of candidate links in the reference (Supplementary Note 11).

### Stopping rules and tree budgets

RustScenic used `early_stop_mode="paired_oob"` for the original stopping rule. In the 20,000-cell comparison Arboreto ran directly with scikit-learn 1.2.2 for the original rule and 1.3.2 for the current rule. For the BEELINE comparison we reproduced the pre-1.3 check with a monitor function. It matched the networks from unmodified scikit-learn 1.2.2 in all 21 fits tested (Supplementary Notes 8 and 9). The RustScenic budget series used `early_stop_window=0` and 25 to 1,000 trees, with other GRNBoost2 settings unchanged, on three seeds. Seed-to-seed overlap is the mean per-TF Jaccard index of top-50 targets over the three seed pairs.

### Perturbation and lineage evaluations

We required at least 20 perturbed cells per TF before batch filtering. Within each capture batch with at least two perturbed cells and ten held-out controls, we summed counts separately for each group and converted them to counts per million (CPM). We averaged differences in log₂(1 + CPM) across batches, weighting by perturbed cell count. A post hoc check applied the same weights to each group’s CPM before computing log contrasts.

We excluded the TF itself and required five or more scored genes per activating regulon. We regressed each expression contrast on binary regulon membership [20]. We used the slope’s t statistic for activation and its negative for knockdown. AUROC compares pooled scores for the perturbed TF with those for other regulons in the same networks. Within-perturbation ranks are separate summaries. We resampled perturbations 2,000 times per network. Supplementary Note 13 describes random controls and the common-TF analysis. Correlation regulons used absolute Pearson correlation on the same training cells and the same regulon procedure as RustScenic. We averaged donor-specific lineage AUROCs (Supplementary Note 14).

### Use of large language models and verification

Large language model assistants (Anthropic Claude and OpenAI Codex) were used extensively for software development, analysis code, auditing and drafting, under the authors’ direction. We verified the paired runs against the input files, logged tree counts and job records, including a check of sparse matrix ordering (Supplementary Note 3). For the matched-input analysis we checked the source network hashes, compared the projected rankings with the full database and aligned identifiers before comparing values. For the BEELINE comparison we checked the numbers of eligible reference links and TFs against the input records.

## Availability and requirements

Project name: RustScenic. Project home page: https://github.com/Ekin-Kahraman/rustscenic. Archived version: https://doi.org/10.5281/zenodo.24382787 (v0.7.0) [23]. Operating systems: Linux, macOS and Windows (prebuilt wheels for x86-64 and ARM64 Linux with glibc 2.17 or later, x86-64 macOS 10.12 or later, ARM64 macOS 11 or later and x86-64 Windows). Programming languages: Rust and Python. Other requirements: Python 3.10 or later with NumPy 1.21, pandas 1.5, PyArrow 10, SciPy 1.8 and anndata 0.10 or later; building from source needs a stable Rust toolchain and maturin 1.5 or later. Licence: Apache-2.0. Any restrictions to use by non-academics: none.

## Supporting information

Supplementary Code and Results

## Abbreviations

AUPRC: area under the precision–recall curve
AUROC: area under the receiver operating characteristic curve
BMMC: bone marrow mononuclear cells
ChIP-seq: chromatin immunoprecipitation followed by sequencing
CPM: counts per million
CRISPRa: CRISPR activation
CRISPRi: CRISPR interference
E18: embryonic day 18
ESC: embryonic stem cell
GRN: gene regulatory network
HPC: high-performance computing
NES: normalised enrichment score
TF: transcription factor
UMI: unique molecular identifier.

## Declarations

### Ethics approval and consent to participate

All human data reanalysed here, in the main text and the Supplementary Information [12,21,22,26,29], are publicly available and de-identified; ethics approval and informed consent were obtained by the original studies. No new human or animal data were generated, and no further approval was required.

### Consent for publication

Not applicable.

### Availability of data and materials

RustScenic is open source under the Apache-2.0 licence. Version 0.7.0 is available from PyPI and GitHub (commit `52843089110dff59ead38469834469ea8b83420b`) and is archived on Zenodo (https://doi.org/10.5281/zenodo.24382787; all versions, https://doi.org/10.5281/zenodo.20246040) [23]. The benchmark package, its summary outputs and the original figure source data are in the repository’s exact-rerun directory; earlier protocols, freeze records and analyses are in the paper evidence directory. The separate benchmark dataset (https://doi.org/10.5281/zenodo.25430231) contains the inferred networks and resource measurements from all 108 mouse brain benchmark runs, regulons from the 84 runs with pruning, sampled activity matrices for the 36 end-to-end runs and the source tables for the figures. Original expression matrices and reference databases are available from the sources below. The deposit excludes private cluster logs and third-party inputs. The checks of original job records and input file hashes require the original run archives. The supplementary code archive contains the additional results by seed, scripts to check both benchmark runs, the revised figure inputs and plotting code, and the analyses in Supplementary Notes 3, 4, 11 and 13. All input datasets are public: the 10x Genomics E18 mouse brain cells (Gene Expression Omnibus, GEO, GSE93421) [10]; the BMMC multiome data (GEO GSE194122) [12]; the BEELINE expression datasets and reference networks [26]; the Norman et al. and Replogle et al. screens as the scPerturb files NormanWeissman2019_filtered.h5ad, ReplogleWeissman2022_K562_essential.h5ad and ReplogleWeissman2022_rpe1.h5ad [27], the cisTarget motif rankings and `v10nr_clust` motif annotations [28] and the erythroid screen and GATA1 PRO-seq data (GEO GSE274113 and GSE274110) [29].

### Authors’ contributions

E.K. conceived the project, designed and wrote the software, wrote the manuscript and designed and ran the analyses and the validation framework. L.H. executed the HPC benchmark, functional and pre-specified test runs and transferred their outputs. K.-L.H. supervised the work, directed the collaboration and revised the manuscript.

## Acknowledgements

We thank Mohamed El Moussaoui for HPC access, computing resources and analysis support, and for his comments on the manuscript. We also thank Fuaad Siyaad for testing ATAC preprocessing on human brain and downsampled breast fragment data (repository issues #85 and #94) and for validation feedback.

Scientific Computing and Data at the Icahn School of Medicine at Mount Sinai provided Minerva computing resources and staff expertise. Support for this infrastructure included grant UL1TR004419 from the National Center for Advancing Translational Sciences. Some earlier analyses were performed on the Core Cluster of the Institut Français de Bioinformatique (IFB) (ANR-11-INBS-0013).

