## Supplementary Information for "RustScenic accelerates atlas-scale SCENIC and shows how a scikit-learn update silently truncates GRNBoost2 training"


Kahraman et al.


**Contents**



*General methods*

1. Scope and study design (Table S1)
2. Data, features and hardware

*Agreement with pySCENIC and performance (main-text Figures 2 and 3, Tables 2 and 3)*

3. Same-node benchmark (Tables S2 and S14 to S16)
4. Fidelity and regulon agreement (Tables S3, S4, S12, S14 and S16)
5. Binning diagnosis, exact-binning cost and release checks
6. Software dependencies, SCENIC+ tree counts and the pySCENIC container

*The stopping rule (main-text Figure 1 and Table 1)*

7. Tree counts in the 20,000-cell test
8. Stopping rule: development and confirmation datasets
9. Pre-specified test at 20,000 cells and larger cell numbers (Table S5)
10. Tree budgets (Table S6)

*What regulons can and cannot tell a biologist (main-text Figures 4 and 5)*

11. Recovery of experimental reference networks (Tables S7, S8 and S13)
12. Perturbation screens (Table S9)
13. Regulon response to perturbation (Tables S10 and S17)
14. Lineage regulators
15. Correlation in place of GRNBoost2 (Table S11)



Each note from Supplementary Note 3 onwards holds the methods, results and tables of one analysis. Each supplementary table, S1 to S17, is a sheet of one Excel workbook (Supplementary_Tables.xlsx); Tables S2, S3, S4, S6, S8, S10 to S17 appear only there, with their captions in this document. All tables are listed at the end (Supplementary table workbook).

#### General methods

##### Supplementary Note 1. Scope and study design

This Supplementary Information gives the methods and results behind the main text, one analysis per note, grouped by main-text section. Supplementary Notes 1 and 2 describe the study design and the data and hardware. Notes 3 to 6 cover agreement with pySCENIC and performance: the same-node benchmark, fidelity and regulon agreement, the binning diagnosis and the software dependencies. Notes 7 to 10 cover the stopping rule: tree counts, the BEELINE development and confirmation datasets, the pre-specified test at 20,000 cells and the tree budgets; their protocols, freeze records, audits and scripts are in the stopping-rule evidence and the pre-specified test evidence. Notes 11 to 15 cover the biological evaluation: recovery of experimental reference networks, the perturbation screens, the regulon response to perturbation, the lineage regulators and correlation in place of GRNBoost2. Notes 4, 5, 7, 9, 11, 12 and 13 include post hoc checks.

Throughout, “current rule” denotes GRNBoost2 early stopping as computed with scikit-learn 1.3 or later, and “original rule” the rule of scikit-learn 1.2.2 and earlier, in which both losses of each improvement are measured on the same out-of-bag cells. RustScenic values come from the version 0.7.0 rerun unless a 255-bin build (version 0.5.0 or 0.6.1) is named. Each measurement is reported within its own experiment. The full-panel comparison includes two seeds from the first December return and the third seed from the second return under the same protocol. The table below places every analysis in time and states whether it was pre-specified, post hoc or descriptive.

**Supplementary Table S1.** Study design and evidence hierarchy. Dates are when each analysis was run or its protocol was fixed. HPC, high-performance computing; TF, transcription factor; GRN, gene regulatory network; BEELINE, the single-cell GRN benchmark datasets of Pratapa et al. 2020 (https://doi.org/10.1038/s41592-019-0690-6).

| Date | Analysis | Design | Scope and interpretation |
| --- | --- | --- | --- |
| 28 October 2026 | RNA reference recovery | Initial biological comparison | Four experimental RNA reference networks (Supplementary Note 11) |
| 11 November 2026 | Release confirmation, wider RNA panel and Norman et al. K562 assessment | K562 protocol fixed 11 November 2026, before fitting | One-seed timing of the public 0.6.1 release; 6,000-gene RNA panel; three-seed held-out K562 assessment; executed on HPC by L.H. and audited 12 November 2026 |
| 12 November 2026 | Calibrated Replogle et al. re-analysis | Post hoc; hashed plan | Repairs a biased response evaluator; six saved network sets reused without refitting |
| 12 November 2026 | Stopping-rule development | Development; three seeds | Previously inspected data under both rules: BEELINE human embryonic stem cells (hESC), mouse dendritic cells (mDC) and mouse embryonic stem cells (mESC), and 5,000 BMMC training cells |
| 12 November 2026 | Stopping-rule confirmation on four BEELINE datasets | Pre-specified; protocol hashed 21:01 UTC, 12 November 2026, before the datasets were prepared | Human hepatocytes (hHep) and three mouse haematopoietic stem cell lineages (mHSC-E, mHSC-GM, mHSC-L), never used before; local execution; three seeds; a check with an unmodified scikit-learn 1.2.2 on all seven BEELINE datasets was added on 13 November 2026 (Supplementary Note 8) |
| 13 to 18 November 2026 | Stopping-rule test at 20,000 cells | Pre-specified; protocol fixed 13 November 2026 | L.H. ran each job on 16 cores; twelve checks on 20,000 BMMC training cells and the first 20,000 cells of the mouse brain atlas, three seeds. Before the protocol was fixed, BMMC had been examined at 5,000 cells under both rules and at 20,000 cells under the current rule; the atlas subset had never been fitted under the original rule. Runs from 100,000 to 1,306,127 cells are descriptive |
| 19 November 2026 | Binning diagnosis and exact-binning refits | Post hoc | Done after the 20,000-cell results were seen; local refits scored against the pySCENIC networks from the HPC run; release-candidate timings on one laptop (Supplementary Note 5) |
| 22 November 2026 | Post hoc checks | Post hoc; descriptive | Tree-count reproducibility, cross-rule regulon concordance and an original-rule check of the published wheel (Supplementary Notes 5, 7 and 9 and Table S5) |
| 23 November 2026 | Dependency resolution, SCENIC+ tree counts and wide-panel non-zero count | Post hoc; descriptive | Fresh dependency resolution of RustScenic 0.7.0, pySCENIC 0.12.1 and SCENIC+ (commit 840dab8); tree counts inside SCENIC+’s own TF-to-gene function with its pinned versions on the three development BEELINE datasets; non-zero values in the 3,000- and 6,000-gene atlas panels (main-text Table 2; Supplementary Notes 3 and 6) |

| Date | Analysis | Design | Scope and interpretation |
| --- | --- | --- | --- |
| 29 to 30 November 2026 | RustScenic 0.7.0 rerun | Repeat of earlier analyses with the released defaults; scoring code unchanged | L.H. ran each job on 16 cores; 30 of 49 planned jobs ran (the others needed inputs no longer on HPC); RustScenic refits only, with the pySCENIC and Arboreto outputs reused; scored after each scoring script had reproduced the published values from the earlier networks; data already examined, so not new confirmations (Supplementary Notes 5, 8, 9, 11, 12 and 14) |
| 6 to 7 December 2026 | Exact-binning same-node rerun | Repeat with the released defaults; design fixed before submission | L.H. ran each job on 16 cores; 20 of 20 jobs complete; RustScenic 0.7.0 and pySCENIC 0.12.1 in the same job at four cell numbers and on a full panel, and RustScenic tree budgets (Supplementary Notes 3, 4 and 10) |
| 6 to 7 December 2026 | Fidelity intervals, regulon agreement, correlation pipeline and regulon response to perturbation | Post hoc; existing and rerun outputs | Laptop analyses of saved networks and held-out data; no network was refitted except the correlation baselines (Supplementary Notes 4, 13 and 15) |
| 16 December 2026 | Matched pruning and scoring, motif row audit and BEELINE ratios | Post hoc | Reanalysis of archived networks with no new network fits (Supplementary Notes 4 and 11) |
| 16 to 17 December 2026 | Paired 250-tree workflows, TF count by density and full-panel replication | Follow-up design fixed before the runs | L.H. ran seven jobs on 16 cores each. All 32 runs completed. The new full-panel seed extends the earlier two (Supplementary Notes 3 and 4). |
| 17 December 2026 | Agreement of regulons from the complete workflows | Post hoc | Comparison of saved targets and sampled activities for all seed pairs at 100,000 cells (Supplementary Note 4). |
| 17 December 2026 | Target weighting and perturbation response | Post hoc | Removed tree-count weights from the atlas rankings and varied aggregation order, control sets and TF coverage in both K562 screens (Supplementary Notes 4 and 13). |

#### Supplementary Note 2. Data, features and hardware

The mouse brain RNA data are the public 10x Genomics dataset “1.3 Million Brain Cells from E18 Mice” (10x Genomics 2017, https://cf.10xgenomics.com/samples/cell-exp/1.3.0/1M_neurons/1M_neurons_filtered_gene_bc_matrices_h5.h5; 1,306,127 cells). The same-node benchmark used a 3,000-gene panel with 256 TFs at 20,000, 100,000, 500,000 and 1,306,127 cells and a full panel of 9,612 genes with 913 TFs at 100,000 cells (Supplementary Note 3); smaller cell numbers are the first cells of one fixed random order of all cells. The BMMC RNA data (GEO GSE194122; Luecken et al. 2021) provided seven training donors and three held-out donors for the stopping-rule experiments and the lineage case study. The BEELINE datasets, the Norman et al. K562 screen and the Replogle et al. K562 and RPE1 screens are described in Supplementary Notes 8, 11 and 12. All cells are measured cells; none were replicated or simulated.

The same-node runs used 16 CPU cores on one node of the Minerva cluster (Intel Xeon Platinum 8568Y+, 8268 or 8358 processors), with both tools in the same job, so every speed and memory ratio compares runs on one node (Tables S2 and S14 to S16). Earlier HPC analyses used the same cluster with 16 cores; some development fits used the IFB Core Cluster or an Apple M5 laptop with ten cores and 16 GB of memory, as stated in each note. The first 14 paired Minerva jobs ran on nodes with 1,511.4 to 1,511.6 GiB of physical RAM. Among the seven follow-up jobs, the three fixed-budget jobs and the first density experiment used Xeon Platinum 8568Y+ processors. The remaining jobs used 8358 processors. All had 1,511.5 to 1,511.6 GiB per node except the density experiment for seed 778 (1,259.5 GiB). Each job received a share of this memory. We did not record storage performance or a complete hardware inventory for earlier IFB runs.

Earlier failed attempts, including runs that exceeded their time or memory limits, are documented in the scaling audit and the recovery audit.

### Analyses

Values are computed from checksummed evidence files: for the December 2026 rerun in the exact-rerun records, for the RustScenic 0.7.0 refits of 29 November 2026 in the rerun records and for earlier analyses in the evidence manifest; the post hoc analyses of 16 and 17 December use the archived networks described in Notes 4, 11 and 13. The supplementary code archive gives the 17 December results by seed and the scripts for recalculating them.

The post hoc checks of 22 November 2026, marked “post hoc check” in their headings, were added after the results they check were known. They are descriptive, read only saved networks and use separately written scripts; scripts and outputs are in post-hoc-checks.

#### Supplementary Note 3. Same-node benchmark

The first December benchmark (exact-rerun) included 14 paired jobs under short training and six RustScenic tree-budget jobs. The second added three paired jobs at 250 trees, three tests of TF count and density and one full-panel replication. Each job used 16 cores on one node. In paired workflows RustScenic ran first for seeds 777 and 779 and second for seed 778. Twenty-two of the first 28 runs were on nodes with Intel Xeon Platinum 8568Y+ processors, four on Xeon Platinum 8268 and two on Xeon Platinum 8358 (Supplementary Table S2). One environment served both tools: standalone CPython 3.11.8 with every package pinned by hash (pySCENIC 0.12.1, Arboreto 0.1.6, scikit-learn 1.3.2, ctxcore 0.2.0, Dask and distributed 2023.4.1, NumPy 1.23.5, pandas 1.5.3, SciPy 1.12.0, anndata 0.10.5.post1) and the published rustscenic 0.7.0 Linux wheel. The wheel’s library records the compiler commit 0ef1bc3, which is the Rust 1.100.0 release; each job recorded its node, CPU, memory and operating system (Linux 5.14.0, Enterprise Linux 9) when it started. A 300-cell load test preceded each submission. The 20 original jobs and the seven follow-up jobs completed all planned runs. We excluded the load tests from all estimates. The supplementary archive includes a verification script and instructions for recomputing the timing, memory, fidelity and tree-budget summaries from those outputs.

Under short training we called `rustscenic.pipeline.run(rna, out, tfs=..., motif_rankings=<mm10 gene database>, motif_annotations=<annotations>, grn_n_estimators=5000, seed=...)`, with the other settings at their defaults. These included exact binning, the current stopping rule with a window of 25, learning rate 0.01, 10% of TFs per split, 90% subsampling, depth 3; top 50 targets per TF and direction, correlation threshold 0.03; cisTarget with the top 5% of the ranking and an AUC threshold of 0.05 and, by default, no normalised-enrichment-score threshold; AUCell on the top 5% of each cell’s ranking. The most trees fitted to any gene was 134 to 469, so the 5,000-tree ceiling and the default of 500 give the same networks. pySCENIC: Arboreto’s GRNBoost2 per gene over 16 processes with the same boosting settings; `modules_from_adjacencies` with top 50 targets per TF, correlation threshold 0.03 and at least 10 genes; `prune2df` with rank threshold 1,500, AUC 0.05, normalised enrichment score 3 and 16 workers; regulons of at least 5 genes; `aucell` on the dense expression table with 16 workers. Without the enrichment-score threshold, `pipeline.run` returned 202 to 213 regulons (397 to 403 on the full panel) against 47 to 60 (112 to 123) for pySCENIC’s settings.

##### Follow-up benchmarks on 16 December

At 100,000 cells, we used the 3,000-gene panel and set both tools to 250 trees and NES 3. We disabled RustScenic early stopping and set Arboreto’s first possible stopping check beyond the ceiling, at tree 251. The minimum and maximum were 250 for each set of 3,000 fits, covering 18,000 fits across six runs. Each

RustScenic run retained motif-supported regulons. The full-panel replication used seed 779 with the same 100,000 cells, 9,612 genes, 913 TFs and short training as seeds 777 and 778 on 6 to 7 December. This gave a three-seed median workflow speed-up of 11.55, replacing the two-seed estimate of 12.17. The RustScenic binary hash and benchmark software versions matched across returns.

We verified the follow-up archive against the sender’s SHA-256 digest and all 377 entries in the output inventory. We reconstructed the sparse matrices from the original files after verifying their digests. The driver recorded compressed sparse row (CSR) arrays after processing. At 100,000 cells, pySCENIC’s recorded arrays matched the original arrays. Sorting column indices and their associated values within each row reproduced the RustScenic digest exactly on both panels. There were no duplicate coordinates. This change in storage order preserves every gene and expression value. The first two full-panel pairs predated the CSR checks. Their input manifests included hashes for the matrix and TF list. We also checked the database hashes.

The 20,000-cell experiment timed network inference alone on the same 9,612 target genes. We used all 913 TFs or a fixed random subset of 256 (NumPy default generator, seed 20261216). Only 33 TFs in this subset were also among the original panel’s 256 TFs. We retained all non-zero values or kept each independently with probability 0.2 (seed 20261217), without renormalising. We verified the four combinations against the reconstructed matrix and TF hashes. The same thinned matrix and subset served both tools and all three fit seeds. We rotated the four conditions between jobs and alternated which tool ran first within each TF count and density. We used short training throughout. The mean number of trees per gene ranged from 26.16 to 27.82 across runs.

| TFs | Non-zero entries | RustScenic (s) | pySCENIC (s) | Paired speed-up |
| --- | --- | --- | --- | --- |
| 256 | 20.0% | 78.37 | 754.30 | 10.04 |
| 256 | 4.0% | 71.45 | 165.75 | 2.32 |
| 913 | 20.0% | 253.92 | 2,808.13 | 11.06 |
| 913 | 4.0% | 227.58 | 523.11 | 2.30 |

Each time is the median over three seeds. We calculated ratios within seed before taking their median. Dividing the speed-up at the original density by the speed-up after thinning gave 4.28 for 256 TFs and 4.81 for 913 TFs. Increasing the TF count from 256 to 913 multiplied the speed-up by 1.15 at the original density and 1.00 after thinning. The median ratio of these two effects was 1.10. The contrast covers one TF subset and one thinning pattern. Both the distribution of expression and the number of fitted trees changed with thinning.

Minerva allocated cores on shared nodes. In the first return, the full-atlas jobs for seeds 778 and 779 overlapped for about 170 minutes on one node. The 100,000-cell budget jobs for seeds 777 and 778 overlapped for about 154 minutes on another. We estimated these windows from recorded process start times and durations. Such jobs may have competed for shared resources. The fixed-budget job for seed 779 overlapped with the density experiment for seed 777 on one physical node. The two other fixed-budget workflow ratios were 3.055 and 3.060. In the two other density experiments the original-to-thinned speed-up ratios ranged from 4.15 to 4.28 at 256 TFs and 4.72 to 4.81 at 913 TFs. We retained all runs. Memory sampling included a one-second pause after each reading and could miss short peaks. The RustScenic workflow records network time separately from the correlation calculation. Its stage label for peak memory includes both. For the density experiment both tools recorded inference alone.

**Supplementary Table S14.** Paired 250-tree workflow and network timings, sampled peak memory and target fidelity for 100,000 cells and 3,000 genes.

**Supplementary Table S15.** Network inference for 20,000 cells and 9,612 genes by TF count and expression density, including within-seed contrasts.

**Supplementary Table S16.** Three-seed full-panel comparison at 100,000 cells under short training. The two previously reported pairs appear here together with seed 779.

##### Earlier measurements and memory scaling

Earlier timings (for example 47.14 minutes at 1,306,127 cells in the 29 November refits, rerun records) came from other nodes, from the workflow wrapper of the earlier benchmark and, before version 0.7.0, from 255-bin builds. They are not comparable with the same-node results, which replace them in the main text: here RustScenic ran through `rustscenic.pipeline.run`, which also writes its integrated AnnData file, as it does for users.

Memory for network inference followed the number of non-zero expression values. The peak during inference was 4.70 GB for 157 million non-zero values (all 1,306,127 cells, 3,000 genes), 1.99 GB for 60 million (500,000 cells) and 4.32 GB for 192 million on the full panel: 30, 33 and 23 GB per billion. At 20,000 and 100,000 cells (2 and 12 million non-zero values) a fixed overhead of a few hundred megabytes dominated. An earlier single run with 6,000 genes and all cells peaked at 45.2 GB for 1.86 billion non-zero values, 24 GB per billion (29 November refits; rerun records). This earlier panel retained the original 3,000 genes and 256 TFs. It added the 3,000 remaining genes with highest variance of log-normalised expression in the first 10,000 cells in source order, breaking ties by gene name. The original panel used variance divided by the mean. The different ranking criteria help explain why non-zero counts increased disproportionately.

**Supplementary Table S2.** The 28 runs on 6 to 7 December include cell number, seed, tool, node identifier, CPU model, operating system, whole-workflow time and peak memory, network-inference time and peak memory, peak memory during module construction, motif pruning and activity scoring (blank where a step was shorter than the one-second sampling interval), tree counts, regulons, panel size and non-zero values of the input matrix.

#### Supplementary Note 4. Fidelity and regulon agreement

Tables S3, S14 and S16 give fidelity ratios for up to 10, 50, 100 and 500 targets per TF. We compared positive non-self links at 32-bit float precision, breaking ties alphabetically by target. At 100,000 cells under short training, all lists contained at least 50 targets. At 500, lists fell short for 81 to 91 of 256 TFs per run on the 3,000-gene panel and 549 to 557 of 913 TFs on the full panel. Overlap can increase as lists approach the set of all positive links. Table S3 retains the two-seed full-panel analysis for comparison. The main text and Figures 2 and 3 use all three full-panel seeds from S16. For each TF we averaged the Jaccard indices over nine cross-tool or three within-tool seed pairs. The fidelity ratio divides the cross-tool mean over TFs by the corresponding within-pySCENIC mean. Percentile intervals resample TFs 2,000 times with replacement, keeping all seed pairs for each sampled TF. They describe variation across the TF panel conditional on these seeds.

For the top 50 targets, mean overlap between tools exceeded mean overlap between RustScenic seeds at every tested size under short training (0.441 against 0.426 for 20,000 cells and 0.316 against 0.308 on the full panel). At 250 trees, mean overlap was 0.735 between tools, 0.723 within RustScenic and 0.759 within pySCENIC. The top-50 fidelity ratio was 0.968 (95% interval 0.959 to 0.976). Across the same networks the ratio increased from 0.949 at 10 targets to 0.996 at 500.

##### Sensitivity to target weighting

Each tool normalises its importance scores for a target gene and multiplies them by the number of trees fitted for that gene. This can affect the ranking of targets for a TF. For each of 12 networks at 100,000 cells and 3,000 genes, we recovered tree counts by summing importance across TFs for each target and rounding to the nearest integer. The largest deviation from an integer was 0.000217. For every run, the minimum, median, mean and maximum agreed with the logged fit summaries.

In a post hoc analysis we divided the weights by these counts and reranked the stored links. Under short training, mean top-50 overlap changed from 0.451 to 0.445 within pySCENIC, 0.409 to 0.397 within RustScenic and 0.424 to 0.413 between tools. Fidelity changed from 0.940 to 0.928. At 250 trees the multiplier was constant and all top-50 lists were unchanged. The difference between budgets persisted after removing the multiplier. We did not refit models or repeat pruning with the new weights.

The benchmark dataset (https://doi.org/10.5281/zenodo.25430231) includes the inferred mouse brain networks and the activity matrices sampled from the end-to-end runs. The supplementary code archive provides the plotting and verification scripts.

The common analysis in Figure 2C,D and Table S4 used a single procedure for the short-training networks on the 3,000-gene panel, namely RustScenic 0.7.0’s staged functions (correlation threshold 0.03; top 50 targets per TF and direction; at least 10 candidate genes; normalised enrichment score at least 3; at least 5 final genes; the 3,000-gene projection of the public mouse database with its original rank universe of 24,130 genes). Activity was scored with RustScenic’s AUCell on a fixed random sample of 10,000 cells (seed 20261206). Supplementary Table S4 gives the overlap of regulon names, the overlap of targets of shared regulons and the median per-regulon activity correlation, within pySCENIC, within RustScenic and between the tools. Because both tools’ networks went through RustScenic’s functions, this compares the networks, not the two tools’ pruning and scoring code. At 500,000 cells all three measures were somewhat lower between tools than within pySCENIC (names 0.55 against 0.62, targets 0.47 against 0.50, activity 0.91 against 0.93); at the other sizes they were similar.

##### Regulons produced by each workflow

We also compared the regulons produced directly by each workflow in the 100,000-cell runs. This post hoc check used the same random sample of 10,000 cells in each run (seed 20261028). For each pair of runs we matched signed regulon names and calculated mean target Jaccard overlap and median Pearson correlation of activity across cells for shared regulons. We then averaged these statistics across three within-tool or nine between-tool seed pairs, weighting each pair equally. Counts include repeated TFs across comparisons. When scoring tied expression values, RustScenic retained input gene order and the pySCENIC driver used the network seed to shuffle genes. Thus activity differences include variation in tie handling. The identical-input test below fixes tie order.

At 250 trees with NES 3, RustScenic returned 57, 55 and 60 regulons and pySCENIC returned 47, 53 and 53. Their workflows differ in module construction, pruning and the minimum final regulon size. The RustScenic pipeline accepted sets smaller than five genes whereas the pySCENIC driver required five. Between tools, mean target overlap was 0.344 and the mean of the median activity correlations was 0.779. Corresponding values were 0.592 and 0.893 within pySCENIC, and 0.635 and 0.942 within RustScenic. Across the nine cross-tool comparisons none of the 367 shared regulon pairs had identical targets. On the full panel under short training with different NES settings the between-tool values were 0.176 and 0.714. These descriptive whole-workflow differences combine network estimation and downstream processing. The next analysis isolates the downstream steps.

**Supplementary Table S3.** Original 6 to 7 December fidelity ratio by number of top targets compared, cell number and panel, with the underlying within- and between-tool overlaps and TF-bootstrap 95% intervals.

**Supplementary Table S4.** Agreement of regulons and per-cell activity, within pySCENIC, within RustScenic and between tools, at each cell number.

#### Identical modules and identical regulons

We used the three archived RustScenic 0.7.0 networks inferred on the 100,000-cell panel under the current rule (seeds 777 to 779). For each, we took the signed correlations stored for all 100,000 cells and constructed modules once with pySCENIC, taking up to 50 targets per TF and direction and requiring at least 10 genes. This yielded 267, 267 and 265 distinct signed modules. The module membership was identical across tools within a seed. We used the same motif rankings for the panel (5,032 motifs, original rank universe 24,130 genes), motif annotation file, 5% recovery fraction and NES cut-off of 3. We used pySCENIC 0.12.1’s serial `modules2df` transformation and `df2regulons` and RustScenic’s enrichment, annotation and pruning functions. We disabled weighted recovery and applied no additional minimum area filter. The target extraction rules remained specific to each tool. pySCENIC calculates leading edges within 1,500 ranks. RustScenic takes a fixed top fraction of 0.05. We required at least five genes per final regulon.

We matched motifs by TF, direction and motif identifier. The two methods shared 259, 242 and 231 such combinations, with maximum absolute NES differences of 0.0028 or less. For seeds 777, 778 and 779 respectively, pySCENIC retained 51, 56 and 52 signed regulons and RustScenic retained 51, 58 and 54. Of these, 51, 55 and 52 were shared. We calculated a Jaccard index for each shared target set and took the arithmetic mean within each seed (0.386, 0.363 and 0.374). Only one, two and zero target sets matched exactly. Counts across seeds include repeated TFs. These values describe the released implementations.

For a separate scoring experiment, we used all 159 pySCENIC regulons across these runs, including the one absent from RustScenic. We selected 10,000 of the 100,000 cells without replacement (NumPy default random generator, seed 20261206) and used all 3,000 genes in the same order. Both tools used unweighted AUCell with the top 5% of genes, no subsequent normalisation and the same tie-breaking seed within a run. We aligned scores by cell and regulon identifiers. Median Pearson correlations across cells for each regulon and across regulons for each cell exceeded 0.999999 in each run. Mean absolute differences ranged from 1.20 to $1.30 \times 10^{-9}$. The two tests isolate downstream differences and are separate from the shared-procedure comparison in Figure 2C,D. Supplementary Table S12 gives per-seed results.

#### Motif row alignment diagnostic

The public report of pySCENIC issue #635 and proposed correction #636 describe a mismatch between the order of sorted motif annotations and the arrays used for leading-edge calculation. We tested this separately from the released comparison. We first verified all 5,032 motif identifiers and all panel rankings against the original Feather file. For each signed module we compared the rank vector returned by pySCENIC for each annotated motif with the database vector for that identifier in the same gene order. A mismatch required at least one differing rank. A target was outside the recovery window if it was absent from the first 1,500 ranks of every reported motif for its signed regulon. Each gene was counted once per regulon and seed.

| Seed | Mismatched rows / reported rows | Outside window / target memberships | Shared regulons after alignment | Mean overlap as released | Mean overlap after alignment |
| --- | --- | --- | --- | --- | --- |
| 777 | 258 / 259 | 379 / 936 | 51 | 0.386 | 0.911 |
| 778 | 238 / 242 | 374 / 913 | 52 | 0.363 | 0.911 |
| 779 | 230 / 231 | 387 / 933 | 53 | 0.374 | 0.913 |

For the diagnostic alone we looked up the rank vectors by motif identifier and recalculated unweighted recovery curves, preserving the original background curve, reported motifs and NES. We verified that all motif identifiers and NES remained identical. After alignment none of the 2,455 target memberships lay outside the recovery window. The overlap columns average Jaccard indices over regulons shared with RustScenic in each comparison. The sets entering those averages can change when a regulon no longer has five targets. Restricting both comparisons to the same signed regulons present in all three outputs (51, 52 and 52) gave mean overlaps of 0.386, 0.379 and 0.374 before alignment and 0.911, 0.911 and 0.917 after alignment. This diagnostic does not estimate the impact on other panels, and we did not substitute these targets into the biological evaluations.

#### Supplementary Note 5. Binning diagnosis, exact-binning cost and release checks

##### Binning diagnosis and release checks

The earlier behaviour remains available as `max_bins=255`, which reproduced the version 0.6.1 BMMC network from the HPC run bit for bit (seed 777, current rule). The atlas subset, rebuilt from the public source with the same cells and genes, reproduced the Pearson baseline from the HPC run to within $3 \times 10^{-8}$ but not the networks from the HPC run bit for bit (seed 777 shared 0.843 of top-50 targets with the HPC network, against 0.39 between seeds), so atlas exact-bin refits are also compared with local 255-bin refits on the same input, which reproduced the fidelity of the HPC run (table below). The fidelity ratios of 0.902 and 0.892 in the bin-index experiment are computed within the 1,000 random targets (each TF’s top 50 among those targets), so they are not on the same scale as whole-network values; 0.902 uses the six different-seed pairs, because same-seed binned and raw fits share their random stream (0.892, all nine pairs, is 0.8924 over different-seed pairs only; seed-pair recomputation). In a separate check in clean environments, the published PyPI wheels (macOS ARM64) reproduced bit for bit the seed-777 current-rule exact-bin refits in both datasets and, with `max_bins=255`, the BMMC network from the HPC run and the local 255-bin atlas refit (published version 0.6.1 was checked on the BMMC network only). The audited configurations in `rustscenic.validated` keep `max_bins=255` so that they reproduce their audited results. The protocol, audit, diagnosis and scripts as run are in the pre-specified test evidence.

Exact binning has a cap: bin indices are stored in 16 bits, so a TF with more than 65,535 distinct expression values (zero included) is split on 65,535 bins spaced evenly over its sorted distinct values, and every other TF on its exact values. Counted on the atlas input of the same-node benchmark (`rna.h5`, SHA-256 8b49aa44…, cells in run order), no TF exceeded the cap at 20,000 or 100,000 cells, one of 256 (Hmgb2) did at 500,000 cells and three (Fos, Hmgb2 and Mef2c; at most 125,472 distinct values) did with all 1,306,127 cells.

##### Exact-binning cost (post hoc)

Exact-binning cost was measured on one ten-core laptop (Apple M5, 16 GB of memory) with seed 777 under the current rule, runs in sequence. For BMMC GRN inference, the 0.7.0 release-candidate build took 284.6 and 285.5 seconds against 271.7 and 272.0 seconds for a version 0.6.1 build with 255 bins (+4.9%), with the same 0.66 to 0.67 GB maximum resident memory. On all 1,306,127 atlas cells (one run each, about three hours apart) it took 5,494.5 against 5,065.1 seconds (+8.5% GRN-inference wall time) and 4.71 against 4.65 GB maximum resident memory (+1.3%) (timings). On HPC, the same-node comparison of the version 0.7.0 and 0.5.0 workflows in the 29 November refits gave +3.4% to +6.1% whole-workflow time and +2.7% to +4.0% peak memory (proportional set size) at 1,306,127 cells, and +4.2% to +5.7% and −0.3% to +8.6% at 100,000 cells. That comparison includes the other changes between the two versions, so it is not an isolated cost of exact binning.

##### Fidelity of the atlas workflow networks (post hoc check)

The networks of the earlier workflow benchmark and of the 29 November refits were scored with the protocol’s fidelity metric against the benchmark’s pySCENIC networks (three seeds each, current rule, all 256 TFs). The version 0.5.0 networks (255 bins) reached 0.731 at 100,000 cells (within pySCENIC 0.451, within RustScenic 0.333, between tools 0.329) and 0.856 at 1,306,127 cells (0.456, 0.395 and 0.390). The version 0.7.0 networks reached 0.940 (within RustScenic 0.409, between tools 0.424) and 0.963 (0.431 and 0.439), so the between-tool overlap exceeded RustScenic’s own seed-to-seed overlap at both sizes. The 0.7.0 networks were fitted to the rebuilt atlas matrix; at 20,000 cells, refits on such a rebuild left the fidelity of the HPC run unchanged (0.836 against 0.837; table below).

##### Published wheel under the original rule (post hoc check)

The published 0.7.0 wheel (macOS ARM64, SHA-256 matching PyPI), installed in a clean environment and run with `early_stop_mode="paired_oob"` and `max_bins=255` on the 20,000 BMMC training cells (seed 777), reproduced the original-rule network from the HPC run bit for bit: 2,439,486 edges with identical float32 importances and a mean of 345.3 trees per gene, so the released option is the rule that was analysed (result).

##### Fidelity before and after exact binning

Each row is scored against one set of pySCENIC networks: those of the pre-specified test at 20,000 cells and those of the earlier workflow benchmark at larger sizes (exact-bin values post hoc; criterion 0.90).

| Dataset and rule | 255 bins, HPC | 255 bins, local refit | Exact bins |
| --- | --- | --- | --- |
| BMMC, current rule | 0.763 | identical (seed 777) | 0.966 |
| BMMC, original rule | 0.742 | not run | 0.985 |
| Atlas 20,000, current rule | 0.837 | 0.836 | 0.949 |
| Atlas 20,000, original rule | 0.911 | 0.913 | 0.985 |
| Atlas 100,000, current rule | 0.731 | not run | 0.940 |
| Atlas 1,306,127, current rule | 0.856 | not run | 0.963 |

#### Supplementary Note 6. Software dependencies, SCENIC+ tree counts and the pySCENIC container

Dependencies were resolved on 23 November 2026 with uv 0.11.7 (`uv pip compile`) for Python 3.10 (RustScenic 0.7.0 and pySCENIC 0.12.1 from PyPI) and Python 3.11 (SCENIC+ at commit 840dab8, the Python version with which its requirements file was compiled), counting every package in the resolved set other than the tool itself. Declared dependencies are those in each package’s metadata or requirements file. SCENIC+’s requirements failed to resolve because its four GitHub dependencies are not fixed to a commit, and the default branch of pycisTarget (commit ed48066, 23 October 2026) requires PyRanges 0.1.2 or later but below 0.2, whereas SCENIC+ pins PyRanges 0.0.111. In a fresh uv environment, pySCENIC’s command-line tool did not start, because setuptools 84.2.1, resolved for pySCENIC’s unversioned setuptools requirement, no longer provides `pkg_resources`, which its ctxcore dependency imports; Arboreto itself ran. The pySCENIC container date is the creation time in the image’s build record on Docker Hub. SCENIC+ tree counts were measured by running SCENIC+’s `calculate_TFs_to_genes_relationships` from `TF_to_gene.py` at commit 840dab8, with the function’s code unchanged and its pinned Arboreto 0.1.6, scikit-learn 1.3.2, NumPy 1.26.4, pandas 1.5.0, SciPy 1.12.0, joblib 1.3.2 and numba 0.59.0, on the three development BEELINE datasets (seed 777, four threads). Two imports were replaced: the SCENICPLUS class (used only in type hints) and the utilities module, whose three helper functions used here were executed from SCENIC+’s own source. In addition, Arboreto’s `infer_partial_network` was wrapped to record each target’s fitted tree count, with arguments and outputs otherwise unchanged. Median and maximum tree counts were identical to those of Arboreto run directly on the same inputs and seed (medians 29, 28 and 29 for hESC, mDC and mESC), and means agreed to within 0.005 trees. Scripts and outputs are in dependency-checks.

##### pySCENIC container contents

The official pySCENIC 0.12.1 container image (aertslab/pyscenic:0.12.1, created 21 November 2022) was inspected on 6 December 2026 by listing the Python packages in its environment layer without running it: scikit-learn 1.1.3, Arboreto 0.1.6, ctxcore 0.2.0, Dask 2022.11.1, NumPy 1.23.5 and pandas 1.5.1 (package list). scikit-learn 1.1.3 predates the 1.3.0 change, so the container trains GRNBoost2 under the original rule.

#### Supplementary Note 7. Tree counts in the 20,000-cell test (post hoc check)

Under the current rule, the seed-to-seed Spearman correlation of per-target tree counts was 0.18 to 0.20 in BMMC and 0.10 to 0.14 in the atlas subset, in both tools; under the original rule it was 0.97. The Spearman correlation between a target’s tree count and its largest absolute Pearson correlation with any TF (seed 777) was 0.90 (BMMC) and 0.86 (atlas) under the original rule in both tools, against 0.23 and 0.20 (pySCENIC) and 0.31 and 0.23 (RustScenic) under the current rule. Under the current rule 39% to 43% of targets stopped at exactly 25 trees, against 3% (BMMC) and 20% (atlas) under the original rule.

##### pySCENIC tree counts in every dataset

With pySCENIC 0.12.1 and Arboreto 0.1.6, the median number of fitted trees per gene, averaged over seeds, was 25 to 30 in every dataset examined, against a minimum of 25 and a ceiling of 5,000: on scikit-learn 1.3.2 in nine datasets (the seven BEELINE datasets and the two 20,000-cell datasets of the pre-specified test) and on scikit-learn 1.7.2 in one. In each current-rule run of the pre-specified test (20,000 to 1,306,127 cells), 30% to 44% of genes in the atlas and BMMC runs stopped at the earliest possible point, 25 trees.

#### Supplementary Note 8. Stopping rule: development and confirmation datasets

For BMMC and BEELINE, we used the cisTarget v10 clustered gene rankings for human (hg38) or mouse (mm10), spanning 10 kb upstream and downstream of the transcription start site, with species-specific motif annotations. The input list identifies the ranking files.

##### Stopping-rule confirmation by dataset

The main text cites these values in its section on the stopping rule. RustScenic values are from refits of every RustScenic condition with version 0.7.0 on one HPC node (29 November 2026), with the same datasets, seeds and settings, scored with the unchanged scripts against the unchanged Arboreto networks; every scoring script first reproduced the published tables from the earlier networks. The fourth primary endpoint, recovery of cell-type-specific ChIP-seq links, had no pass mark. In RustScenic, the original-minus-current difference in average precision for these references was +0.0050 for hHep and +0.0029 for the three mHSC lineages (which gave +0.0092, −0.0003 and −0.0001); the TF-bootstrap resamples the reference’s TFs. With the protocol’s TF-bootstrap, computed after the results were known, the interval for the secondary references excluded zero in seven of eight pairs for each implementation: all four STRING pairs and three of four non-specific ChIP-seq pairs (the exception, hHep, gave +0.0004, interval −0.0006 to +0.0019 for RustScenic). RustScenic was below absolute Pearson on all eight secondary pairs under the current rule (interval entirely below zero in three) and above it on four of eight under the original rule (entirely below zero in one, mHSC-GM STRING). Averaged over the four datasets, again post hoc, the cell-type ChIP-seq difference was +0.0034 (95% interval −0.0026 to +0.0082) for RustScenic and +0.0047 (−0.0030 to +0.0103) for Arboreto (interval tables).

For RustScenic, target overlap within regulons shared between seeds rose in every confirmation dataset (from between 0.249 and 0.397 to between 0.379 and 0.619), as did regulon identity overlap (from between 0.42 and 0.68 to between 0.52 and 0.78); Arboreto showed the same pattern except for regulon identity in mHSC-L, which was unchanged (0.774).

##### Confirmation run with the 255-bin build

The confirmation protocol, scripts and software build were hashed at 21:01 UTC on 12 November 2026, before the four confirmation datasets were prepared. The protocol was run the same day with a RustScenic 0.6.1 build (255 bins), with the Arboreto conditions, on one ten-core Apple M5 laptop with 16 GB of memory. One Arboreto condition was restarted with capped threads after the laptop became oversubscribed; no score had been computed and no setting changed. Under the current and original rules, mean trees per gene rose from 32.9 to 207.1 (hHep), 38.7 to 230.6 (mHSC-E), 28.6 to 186.1 (mHSC-GM) and 27.1 to 161.8 (mHSC-L); seed-to-seed overlap rose from 0.250 to 0.516, 0.290 to 0.551, 0.341 to 0.612 and 0.416 to 0.642; and the fidelity ratio (current/original rule) was 0.984/0.985, 0.958/0.965, 0.958/0.986 and 0.941/0.979. The tree ratio was 5.9 to 6.5 and the mean stability ratio 1.83, so all three criteria were met then, with almost the same values as in the 0.7.0 refits. The cell-type ChIP-seq differences were +0.0048 (hHep) and +0.0031 (mHSC; +0.0098, +0.0011 and −0.0015 by lineage), RustScenic was above Pearson on five of eight secondary pairs under the original rule, and the pooled differences were +0.0036 (−0.0025 to +0.0084) for RustScenic and +0.0047 (−0.0030 to +0.0103) for Arboreto (interval tables). Regulon target overlap rose from between 0.235 and 0.425 to between 0.395 and 0.600, and identity overlap from between 0.45 and 0.69 to between 0.55 and 0.80.

##### Development BMMC experiment

In 5,000 BMMC cells (development, three seeds; version 0.7.0 refits on HPC) the original rule raised fitted trees per gene from 26.8 to 180.7, seed-to-seed overlap from 0.357 to 0.574 and regulons present in all three seeds from 115 to 163. PAX5 had an activating regulon in two of three seeds under the original rule and one of three under the current rule, and in one seed held-out-donor lineage AUROCs did not change consistently: 9 of the 13 regulators with a regulon under both rules were lower under the original rule (median paired difference −0.004). The median AUROC was 0.910 under the current rule and 0.922 under the original rule, each over the regulators on the extended list that had a regulon under that rule (17 under the current rule and 15 under the original rule). SPI1 fell from 0.835 to 0.669. With the 255-bin build (version 0.6.1, run locally), the corresponding values were 26.8 to 181.4 trees, overlap 0.339 to 0.578 and 118 to 163 regulons; PAX5 had an activating regulon in all three seeds under the original rule and none under the current rule; the medians were 0.914 and 0.906 (18 regulators under each rule, 17 under both); and SPI1 fell from 0.876 to 0.740. The protocol, freeze record, tables and scripts as run are in the stopping-rule evidence.

##### Fixed tree budgets and timings

A fixed budget of 250 or 500 trees per gene without early stopping is about the same as or twice the original rule’s mean tree count on the development datasets. Mean seconds per RustScenic 0.7.0 fit, over three seeds, on one HPC node (Xeon Platinum 8358, 16 threads, shared with other jobs): hESC 0.83 (current rule), 5.59 (original rule), 5.89 (250 trees) and 11.71 (500 trees); mDC 0.28, 2.05, 2.17 and 4.35; mESC 0.99, 7.70, 6.96 and 13.74. With version 0.6.1 on a shared ten-core laptop, the same fits took 2.26, 15.39, 22.26 and 51.16 (hESC), 1.04, 7.80, 9.38 and 26.07 (mDC) and 3.14, 24.66, 32.59 and 69.89 seconds (mESC) (cost-per-run.csv), so relative to the original rule a fixed budget cost less on the HPC node than on the laptop. Arboreto (pySCENIC’s GRN step) on scikit-learn 1.3.2 took 28.65 and 154.72 (hESC), 8.45 and 38.44 (mDC) and 38.22 and 302.45 seconds (mESC) under the current rule and with the original-rule monitor, which adds a recomputation of each round’s loss (cost.csv). Across all seven BEELINE datasets on the same laptop, Arboreto took 4.9 to 38.2 seconds per fit under the current rule (ten threads) and, on an unmodified scikit-learn 1.2.2 run later with eight threads, 10.2 (mHSC-L) to 164.4 seconds (mESC) under the original rule (sklearn122-timings.csv), against 0.8 to 24.7 seconds for RustScenic 0.6.1 under the original rule (ten threads; 0.58 to 7.70 seconds for version 0.7.0 on the HPC node). On 5,000 BMMC cells, the original rule cost about seven times the current rule with either version. These timings are indicative only.

Reference recovery with fixed budgets (RustScenic 0.7.0, development datasets, mean of three seeds, no intervals): average precision with 100, 250 and 500 trees was 0.1488, 0.1470 and 0.1463 for hESC ChIP-seq (current rule 0.1485, original rule 0.1450, absolute Pearson 0.1566), 0.0510, 0.0519 and 0.0518 for mDC ChIP-seq (0.0486, 0.0541, 0.0543), 0.2972, 0.2981 and 0.2988 for mESC ChIP-seq (0.2962, 0.3058, 0.3096) and 0.1428, 0.1453 and 0.1457 for the mESC loss- and gain-of-function network (0.1367, 0.1513, 0.1502). The underlying estimates are descriptive.

##### Arboreto under both rules and the scikit-learn 1.2.2 check

Arboreto ran under the original rule through a monitor, a function that scikit-learn calls after each tree and that recomputes the original check. Arboreto on an unmodified scikit-learn 1.2.2 gave networks identical to the monitor’s in all 21 fits (seven datasets, three seeds each). On the four confirmation datasets, Arboreto’s mean trees per gene rose from 27.1 to 38.5 under the current rule to 160.4 to 230.2 under the original rule, and seed-to-seed overlap from 0.258 to 0.464 to 0.525 to 0.661 (ratios 1.42 to 2.03), as in RustScenic.

#### Supplementary Note 9. Pre-specified test at 20,000 cells and larger cell numbers

##### Test package, protocol and diagnosis

The test package (protocol SHA-256 `cd35e196ac8a52df6ab57bfdc00d7727d6a40053e6a46b2398e35edabccea55b`) ran a Linux build of RustScenic 0.6.1 with the original rule added, and Arboreto 0.1.6 on scikit-learn 1.3.2 (current rule) or on a bundled scikit-learn 1.2.2 (original rule), with the GRNBoost2 settings of the main-text stopping-rule experiments and seeds 777, 778 and 779. The protocol fixed the pass criteria, the fidelity metric (per-TF Jaccard index of the 50 highest positive-importance targets, ties broken by target name, nine between-tool seed pairs over three within-pySCENIC pairs), the recovery rules and their 2,000-draw TF-bootstrap intervals.

The diagnosis used the networks from the HPC run, a refit of Arboreto on RustScenic’s bin indices for 1,000 random BMMC targets (on 16 test targets for seed 777, local Arboreto reproduced the HPC network exactly) and local RustScenic refits with the same settings. The bin-index comparison used different-seed pairs only, because same-seed binned and raw fits share their random stream. Post hoc analyses (the tree-count correlations, cross-rule regulon concordance and the fidelity of the GRN-only networks) used separately written scripts, which are in the repository’s evidence directory (see main-text Availability of data and materials) with their outputs. The atlas subset was rebuilt from the 10x source file (SHA-256 matching the archived input) with the frozen panel, normalisation and cell order of the original preparation.

Nine memory-monitoring logs in the archive from the HPC run did not match the hashes recorded for them. The monitor appended a final sample after the outputs were hashed, so each log matches its recorded hash with its last line removed; in one run (atlas subset of 20,000 cells, seed 779, RustScenic, current rule) that appended sample is the recorded peak (226.7 MB, against 204.4 MB without it) (memory-log check). No pre-specified check uses these logs.

##### Pre-specified test details

With the module configuration used in development (the standard SCENIC module definitions), PAX5 had an activating RustScenic regulon in 2 of 3 seeds under the current rule and 3 of 3 under the original rule (pySCENIC 1 and 3 of 3); with the benchmark’s top-50 configuration it had one in 1 of 3 seeds under both rules, short of the protocol’s expectation of at least 2 of 3. EBF1 had one in 2 of 3 seeds under the current rule and 3 of 3 under the original rule with the top-50 configuration, and in 3 of 3 under both rules with the development configuration.

Fidelity is measured against pySCENIC’s seed-to-seed overlap. Measured from the regulator side (top 10 TFs per target), the stability gain from the original rule was smaller, 1.30 to 1.47 in both tools. At the same rule, RustScenic and pySCENIC recovery showed no statistically detectable difference; every interval spanned zero. In BMMC, RustScenic was below absolute Pearson under both rules, with intervals entirely below zero; in the atlas subset every interval spanned zero. The cell numbers above 20,000 were reported without a pass rule; intervals at 100,000 cells and larger use 200 bootstrap draws.

##### Regulon concordance between rules (post hoc check)

Consensus regulons are signed TF names found in all three seeds, regardless of whether their target lists match (Supplementary Table S5). With the benchmark’s top-50 configuration, 28 of the 38 regulons that RustScenic found in all three current-rule seeds were also found in all three original-rule seeds. Target sets of regulons shared between rules overlapped about as much as those shared between current-rule seeds (Jaccard index 0.29 against 0.28 for pySCENIC). Within a single run, the overlap of regulon names between the two rules was lower (Jaccard index 0.46 for pySCENIC, against 0.53 between current-rule seeds).

**Supplementary Table S5.** Regulon concordance between the current and original rules, BMMC, 20,000 training cells, three seeds. Identity overlap is the Jaccard index of regulon names; target overlap is the mean Jaccard index of target sets over regulons present in both networks. “Across rules” pairs the two rules within each seed. Source: rules_concordance.out.

| Method and module configuration | Consensus regulons, current rule | Consensus regulons, original rule | Shared consensus (retained) | Identity overlap: current seeds / original seeds / across rules | Target overlap: current seeds / original seeds / across rules |
| --- | --- | --- | --- | --- | --- |
| pySCENIC | 90 | 153 | 79 (88%) | 0.527 / 0.614 / 0.464 | 0.275 / 0.467 / 0.291 |
| RustScenic, standard SCENIC module definitions | 86 | 174 | 77 (90%) | 0.531 / 0.673 / 0.447 | 0.313 / 0.576 / 0.349 |
| RustScenic, benchmark top-50 configuration | 38 | 89 | 28 (74%) | 0.371 / 0.516 / 0.338 | 0.222 / 0.603 / 0.296 |

Lineage activity AUROCs for the protocol’s regulator roster, paired by regulator and seed with a regulon under both rules, showed no systematic change: median paired difference −0.0004 for pySCENIC (56 pairs; interquartile range −0.028 to +0.019; 46% higher under the original rule; 17 pairs moved by more than 0.05, from −0.155 to +0.240) and −0.002 for RustScenic with the standard SCENIC module definitions (58 pairs; 45%).

##### Checks and cost at larger cell numbers

The pre-specified checks at 20,000 cells (255-bin build, version 0.6.1) are below; tree and stability ratios are original rule divided by current rule, given for RustScenic and then pySCENIC. Three of the four fidelity checks were not met.

| Check (criterion) | BMMC | Atlas, 20,000 cells |
| --- | --- | --- |
| Tree ratio, RustScenic / pySCENIC (≥3) | 12.16 / 11.96 | 8.57 / 8.52 |
| Stability ratio, RustScenic / pySCENIC (≥1.5) | 2.52 / 2.24 | 1.68 / 1.48 (pySCENIC not met) |
| Fidelity ratio, current rule (≥0.90) | 0.763 (not met) | 0.837 (not met) |
| Fidelity ratio, original rule (≥0.90) | 0.742 (not met) | 0.911 |

Under the original rule, RustScenic network inference with that build took 24 times as long as under the current rule at 500,000 cells (17,299 against 724 seconds) and 28 times as long on all 1,306,127 atlas cells (67,597 seconds, or 18.8 hours, against 2,432; one seed each), because it fitted 24 and 28 times as many trees per gene (means 918 against 38.8, and 1,360 against 48.5). Peak memory was 4.7 GB under both rules at 1,306,127 cells. pySCENIC at 100,000 cells took 13 times as long under the original rule (4,740 against 362 seconds, one seed).

#### Supplementary Note 10. Tree budgets

Each budget job fitted RustScenic 0.7.0 networks on the first 20,000 or 100,000 atlas cells under eight settings (the current rule, the original rule and fixed budgets of 25, 50, 100, 250, 500 and 1,000 trees with early stopping off), then built regulons by the procedure of Supplementary Note 4. Supplementary Table S6 gives mean and median trees, median network-inference time, peak memory, seed-to-seed overlap of top-50 targets, regulon counts, regulons present in all three seeds and the overlap of regulon names and targets between seeds. Peak memory rose from 0.30 to 0.54 GB at 20,000 cells and from 0.60 to 0.70 GB at 100,000 cells between the current rule and 1,000 trees.

**Supplementary Table S6.** Tree budgets against the current and original stopping rules: cost and reproducibility at 20,000 and 100,000 cells.

#### Supplementary Note 11. Recovery of experimental reference networks

##### Reference networks and scoring

The experimental RNA references are the BEELINE (Pratapa et al. 2020, https://doi.org/10.1038/s41592-019-0690-6) ChIP-seq networks for hESC, mDC and mESC and the mESC loss- and gain-of-function (LOF/GOF) network. Networks were fitted to the matching BEELINE expression datasets under the current rule, with three seeds. The RustScenic networks are version 0.7.0 refits on HPC (29 November 2026), whose whole workflow, including modules, motif enrichment and pruning, ran in version 0.7.0; the pySCENIC networks are the earlier runs on the same hashed inputs, settings and motif resources. Original GRN and motif-pruned networks are scored in the same candidate universe, and edges missing from a network score zero. We report average precision (AP), reference prevalence, retained-edge support and recall and an absolute-Pearson baseline (Supplementary Table S7). Supplementary Table S8 traces each reference’s non-self links through the shared gene and TF panel to links with positive inference weight and to links kept after motif pruning, and compares the retained hits with a uniform ranking and with the original ranking at the same per-TF edge budget. Edges not listed in a reference are unlabelled, not established negatives. ChIP-seq binding can be non-functional and perturbation effects can be indirect.

##### Experimental-reference recovery

Values are means of three algorithm seeds (main-text Figure 4; Supplementary Tables S7 and S8). Averaged over seeds, the shared input panels covered 1.04% to 4.00% of the non-self links in the source references, the GRNs before motif pruning gave positive weights to 27.1% to 37.4% of eligible reference links (both

**Supplementary Table S7.** Recovery of experimental reference networks by RNA networks fitted to the matching BEELINE datasets, mean of three seeds. AP is average precision in a fixed candidate universe, given for the unpruned GRN and for the motif-pruned network; retained-edge recall is the percentage of eligible reference links kept in the motif-pruned network. AP is shown to four decimals because several differences vanish at three. RustScenic rows are version 0.7.0 refits; pySCENIC rows are unchanged. Source: rna-reference-recovery.csv.

| Experimental reference network | Method | Reference prevalence | AP, unpruned GRN | AP, motif-pruned | Retained-edge recall, motif-pruned (%) |
| --- | --- | --- | --- | --- | --- |
| Human embryonic stem cells, ChIP-seq | RustScenic | 0.1473 | 0.1485 | 0.1482 | 0.53 |
| Human embryonic stem cells, ChIP-seq | pySCENIC | 0.1473 | 0.1495 | 0.1476 | 0.45 |
| Mouse dendritic cells, ChIP-seq | RustScenic | 0.0461 | 0.0486 | 0.0477 | 0.93 |
| Mouse dendritic cells, ChIP-seq | pySCENIC | 0.0461 | 0.0499 | 0.0476 | 0.98 |
| Mouse embryonic stem cells, ChIP-seq | RustScenic | 0.2906 | 0.2962 | 0.2928 | 0.57 |
| Mouse embryonic stem cells, ChIP-seq | pySCENIC | 0.2906 | 0.2955 | 0.2929 | 0.66 |
| Mouse embryonic stem cells, loss/gain of function | RustScenic | 0.1096 | 0.1367 | 0.1173 | 1.58 |
| Mouse embryonic stem cells, loss/gain of function | pySCENIC | 0.1096 | 0.1396 | 0.1178 | 1.84 |

**Supplementary Table S8.** Per-seed tracing of reference links through the shared gene panel, positive inference weights and motif-pruned networks, with retained hits relative to uniform and to matched-budget original rankings (RustScenic rows from the version 0.7.0 refits). Workbook only (Supplementary_Tables.xlsx); source: rna-reference-coverage.csv.

methods), and the final motif-supported networks retained 0.45% to 1.84% (tracing table). Absolute Pearson correlation gave higher AP than either unpruned GRN on all four references (0.1566, 0.0543, 0.3096 and 0.1502 in the row order above; reference comparison). For RustScenic, the differences from Pearson were −0.0081 (hESC ChIP-seq), −0.0057 (mDC ChIP-seq), −0.0133 (mESC ChIP-seq) and −0.0135 (mESC LOF/GOF), and every TF-bootstrap 95% interval included zero (interval table; with the earlier 255-bin networks, −0.0079, −0.0055, −0.0132 and −0.0138, interval table). Mean AP fell after pruning in all eight comparisons. At most 1.84% of eligible reference links are retained.

#### Edge budgets, the original rule and network stability

At the same per-TF edge budget, motif pruning raised mean reference hit counts relative to the unpruned ranking on three references for both methods and lowered them on the dendritic-cell reference. Under the original rule, the RustScenic-minus-Pearson differences were −0.0116 (hESC ChIP-seq), −0.0002 (mDC ChIP-seq), −0.0038 (mESC ChIP-seq) and +0.0011 (mESC loss and gain of function), again with every interval spanning zero. The stage-level audit reports all seeds.

#### All 16 BEELINE references

Across the 16 BEELINE references (four development and twelve confirmation dataset-reference pairs: cell-type ChIP-seq, non-specific ChIP-seq, STRING and the mouse embryonic stem cell loss- and gain-of-function network), absolute Pearson correlation had average precision as high as or higher than both RustScenic and Arboreto on 13 references under the current rule and on 6 under the original rule. Under the current rule, the three exceptions were cell-type ChIP-seq references (hHep, mHSC-GM and mHSC-L), where RustScenic minus Pearson was +0.013 to +0.015 and the interval excluded zero in one (derived values).

#### Quantitative comparison with the original BEELINE benchmark

This post hoc reproduction uses BEELINE expression data and references but our own gene selection. The published GRNBoost2 values are for the TFs plus 1,000 genes configuration of Pratapa et al. (2020), Supplementary Figure 9 (AUPRC ratio) and Figure 5 source data (early precision ratio, EPR). A shaded value below 1 is reported as such. Original and current refer here to Arboreto with scikit-learn 1.2.2 and 1.3.2 respectively. Each entry gives AUPRC ratio followed by EPR. Our values are means over three seeds. Table S13 contains 60 evaluations of 45 fitted networks. Each of the 15 mouse embryonic stem cell networks was evaluated against both binding and perturbation references. The Arboreto fits here come from the stopping-rule experiment. The pySCENIC results in Table S7 come from separate workflow runs.

| Reference | BEELINE | Original | Current |
| --- | --- | --- | --- |
| Human embryonic stem cells, ChIP-seq | <1 / 0.93 | 0.98 / 0.98 | 1.01 / 1.05 |
| Mouse dendritic cells, ChIP-seq | 1.0 / 0.94 | 1.20 / 1.54 | 1.09 / 1.27 |
| Mouse embryonic stem cells, ChIP-seq | 1.1 / 1.05 | 1.05 / 1.04 | 1.04 / 1.05 |
| Mouse embryonic stem cells, loss/gain of function | 1.2 / 1.28 | 1.40 / 1.66 | 1.37 / 1.59 |

We pooled the non-self pairs of each TF with at least one eligible reference target and all panel genes. We assigned missing links zero importance. We integrated the precision–recall curve by the trapezoidal rule, which differs from the average precision in Table S7. Early precision is the fraction of reference links among the top k predictions, with k equal to the number of eligible reference links. We included positive ties at the cut-off and excluded zero scores. Each measure was divided by reference prevalence in the candidate set, giving a random baseline of 1. The ranking of methods may depend on the candidate set. The higher ratios for mouse dendritic cells and the perturbation reference preclude claiming exact replication. These data do not provide independent validation. Supplementary Table S13 includes the corresponding RustScenic runs.

#### Supplementary Note 12. Perturbation screens

##### Release package and Norman et al. K562 assessment

A further package, executed on HPC by L.H. on 11 November 2026 and audited on 12 November 2026, comprised a one-seed confirmation of the public RustScenic 0.6.1 release (unmodified Linux wheel, also used for the K562 runs), a wider 6,000-gene RNA panel, a replay of two earlier external response analyses and a three-seed held-out assessment on K562 CRISPR activation (CRISPRa) data. The replayed analyses used a primary human erythroid CRISPR screen (GEO GSE274113) and GATA1 PRO-seq data (GEO GSE274110), both from Martin-Rufino et al. 2025 (https://doi.org/10.1126/science.ads7951). The K562 data are from Norman et al. 2019 (https://doi.org/10.1126/science.aax4438), obtained through scPerturb (Peidli et al. 2024, https://doi.org/10.1038/s41592-023-02144-y; data https://doi.org/10.5281/zenodo.7041849) as the pinned file `NormanWeissman2019_filtered.h5ad`. The K562 networks, the 3,000- and 6,000-gene release runs and the Replogle et al. network sets below were refitted with version 0.7.0 on 29 November 2026 and evaluated with the unchanged code and comparator predictions; values below are from these refits unless a version is named. The 0.7.0 K562 values therefore repeat an evaluation on data already examined with version 0.6.1.

The general protocol and the K562 protocol, fixed on 11 November 2026 before any fitting on these data, give the exact input hashes, feature selection, fitting and evaluation. The general protocol specifies release scaling, the wider panel and the replay of the earlier response tests. Under the unchanged K562 protocol, control cells were deterministically partitioned within eight technical capture groups into 9,480 training and 2,375 held-out cells. Feature selection used training controls only. Predictions and their training/panel/protocol hashes were frozen before evaluation. The K562 protocol also specified effect labels, coverage exclusions, tie handling, negative controls, sensitivity thresholds and conditional 2,000-resample TF-bootstrap intervals. The primary K562 outcome, every sensitivity threshold, per-TF coverage and the null contrasts are in the outputs from the HPC run, and the audit of those outputs records the integrity checks. AP is a ranking metric, not the percentage of correct edges; expected top-50 hits include fractional credit for tied genes without a prediction. The two technical capture halves used to define responses are not donor replicates.

##### Post hoc calibrated Replogle et al. re-analysis

The K562 essential-gene and RPE1 Perturb-seq screens of Replogle et al. 2022 (https://doi.org/10.1016/j.cell.2022.05.013) were analysed with fixed 5,000-gene panels, with 8,534 (K562) and 9,169 (RPE1) training control cells and 30,778 and 28,720 held-out evaluation cells, including 2,157 and 2,316 control cells across 48 and 56 technical captures. We verified the raw source counts, the cell, guide and capture axes, the prepared aggregate counts and the disjointness of training and evaluation barcodes. All six saved prediction sets were reused; the RustScenic sets were later refitted with version 0.7.0 and rescored with the unchanged code. The regulator list includes cofactors; motif annotation and presence among the training predictors are reported separately.

The original response heuristic took logarithms of small capture-level pools before averaging, which biased it in control-only comparisons. Its outcomes had already been inspected, so the replacement analysis is post hoc. A hashed analysis plan was fixed on 12 November 2026, before any corrected comparison. Unmodified SCEPTRE 0.99.1 (Barry et al. 2024, https://doi.org/10.1186/s13059-024-03254-2; software Barry et al. 2026, https://github.com/Katsevich-Lab/sceptre, commit `20c33349c2c5a0df66589e37f67238e67c53bcb0`) was run with low multiplicity of infection (MOI), two-sided comparisons against negative-control cells, permutation resampling, the default skew-normal approximation and the formula `~ log(full_ncounts) + batch`. The existing guide-pair constructs entered as binary assignment indicators (maximum assignment, threshold one), combined by union across constructs targeting the same gene; they are not measured guide unique molecular identifier counts. All original cells were kept, and pairwise quality control (QC) required at least seven cells with nonzero expression in each group.

Each cell line had 10,000 control pairs of typical size, 10,000 additional distinct pairs, 3,000 single-construct pairs and 3,000 pairs of upper-quantile size. The first requested repeat was identical to the original run because the SCEPTRE sampler fixes its internal seed; it is reported but counted once, and a recorded amendment replaced it with the 10,000 additional distinct pairs. All 52,000 distinct pairs passed the pre-specified checks, with zero Benjamini–Hochberg (BH) discoveries at 5%. Shared cells and constructs mean that these are not independent biological replicates. Own-target tests were a separate power check: 117 of 122 QC-passing pairs in K562 and 59 of 66 in RPE1 decreased significantly, and 172 of 202 and 189 of 245 targeted regulators had their own gene in the panel. Strong suppression can itself cause a pair to fail the detection QC.

Across 2,120,690 QC-passing tests, discovery excluded self-pairs and applied cohort-wide BH $q \leq 0.05$ followed by an absolute $\log_2$ fold change $\geq 0.5$, with 0.25 and 1.0 as sensitivity thresholds. The effect-filtered subset has no separate false discovery rate guarantee. Failed or untested pairs were treated as unavailable, and non-significant tested pairs as benchmark nonresponders, acknowledging incomplete power and indirect effects. Ranking was unsigned. The original primary rosters of 156 K562 and 117 RPE1 regulators were kept, and all 202 and 245 assayed regulators appear in the coverage and secondary tables. At the primary threshold, 155 K562 and 117 RPE1 regulators had both responders and nonresponders; K562 ZNF468 had no called response. Genes without a network prediction received tied zero scores. AP was averaged over seeds within each TF and then over TFs with equal weight, with 95% intervals from 5,000 bootstrap resamples of TFs (seed 20261112). These intervals are conditional on the assayed TFs and are not donor-level equivalence tests. Emitted precision over all rosters also includes tested TFs without a called response.

Independent multiple-testing checks in R, a separate calculation of AP from the saved networks, reconstruction of the summaries and intervals and six regression tests all passed. The earlier activity diagnostic on these screens was checked against its saved group means, without recomputing per-cell AUCell. The report, the analysis plan, the amendment and the reproduction guide give all settings, coverage, sensitivity analyses and source tables.

The response-frequency score ranks each gene, for a given knockdown, by the fraction of the other knockdowns to which it responds, and uses no network; the specific-responder analysis keeps genes that respond to at most 5% of the other knockdowns.

##### Perturbation response

With the protocol fixed in advance, RustScenic and pySCENIC were fitted to 9,480 negative-control K562 cells from the CRISPR activation study of Norman et al., obtained through scPerturb, using 5,000 genes, 1,204 TFs and three seeds. Response labels required concordant effects in two technical capture halves at 0.25 log2(counts per million + 1); they include indirect responses and were neither significance-tested nor calibrated. AP averaged with equal weight per TF was 0.1495 for final RustScenic networks (0.1493 with version 0.6.1), 0.1496 for pySCENIC, 0.1490 for uninformative tied scores and 0.1643 for absolute Pearson. RustScenic minus pySCENIC was −0.0001 (TF-bootstrap 95% interval −0.0005 to +0.0002) and RustScenic minus Pearson −0.015 (−0.029 to −0.005); the intervals are conditional on the assayed TFs in one cell line. After motif pruning, only 7 to 8 TFs per RustScenic seed and 8 to 11 per pySCENIC seed retained eligible targets. Two earlier external response tests, a primary erythroid CRISPR screen and GATA1 PRO-seq (Martin-Rufino et al.), replayed on the version 0.7.0 BMMC networks, gave final-network AP at the uninformative baseline (0.0387 against 0.0373; 0.567 against 0.569). Coverage, tie handling and controls are in the functional audit and Perturbation-response diagnostics below.

We then reused six network sets, fixed before evaluation, for the K562 and RPE1 genome-scale Perturb-seq screens of Replogle et al. Our original response evaluator was biased in small cell pools (control-only partitions labelled 52.8% of eligible genes in K562 and 64.0% in RPE1 as responses, all downward), so we replaced it, post hoc, with a count-aware SCEPTRE analysis that passed calibration checks written in advance, including no discoveries among 52,000 negative-control pairs (see Post hoc calibrated Replogle et al. re-analysis above); no network was refitted for this analysis and no configuration selected. A response required Benjamini–Hochberg $q \leq 0.05$ and absolute log2 fold change $\geq 0.5$. The experimental configuration in Supplementary Table S9 replaces the benchmark’s top-50 module configuration with the standard SCENIC module definitions.

**Supplementary Table S9.** Average precision in the calibrated Replogle et al. analysis. RustScenic columns are version 0.7.0 refits scored with the unchanged code; the version 0.5.0 sets gave 0.02372 and 0.02386 (K562) and 0.05218 and 0.05224 (RPE1).

| Screen | RustScenic, benchmark configuration | RustScenic, experimental configuration | pySCENIC | Absolute Pearson | Tied baseline |
| --- | ---: | ---: | ---: | ---: | ---: |
| K562 | 0.02374 | 0.02383 | 0.02359 | 0.02934 | 0.02340 |
| RPE1 | 0.05217 | 0.05222 | 0.05221 | 0.09710 | 0.05214 |

The experimental configuration changed AP by +0.000095 in K562 (TF-bootstrap 95% interval −0.000087 to +0.000309) and +0.000055 in RPE1 (−0.000034 to +0.000176). It covered more regulators (mean

19.0 against 13.7 of 156 in K562; 8.7 against 8.0 of 117 in RPE1), but at matched budgets mean per-TF precision fell in both screens, so broader nomination did not improve accuracy. Pearson stayed above both RustScenic configurations at all three effect thresholds and for all three regulator rosters. Post hoc analyses (Perturbation-response diagnostics, below) show why these screens separate coexpression methods poorly: responses are concentrated in a minority of knockdowns and, in RPE1, in genes that respond to many knockdowns. These analyses do not rescue the result. AP is not percentage accuracy, and these unsigned responses can be indirect or underpowered, so they do not validate causal edges or activation and repression signs. The corrected report gives coverage, thresholds, numerical checks and figures.

##### Perturbation-response diagnostics

Norman et al. K562 assessment. Forty of 41 targeted regulators met the evaluation requirements (HES7 lacked sufficient cells); seven evaluable regulators were outside the predictor panel and were kept as zero-prediction cases. Seeds were averaged within TF before resampling. Raw predictions covered 33 of 40 evaluable TFs in both methods. Most of RustScenic’s expected top-50 response hits (7.96, against 7.45 for tied scores and 10.60 for Pearson) came from fractional credit at the tie among unpredicted genes: it nominated on average 2.94 positive predictions and 1.15 response hits within that budget. Negative-control contrasts labelled 4.6% to 6.9% of about 12,000 eligible genes as responsive at the primary threshold, so the labels carry appreciable background variation. These response labels were not calibrated, and the calibrated Replogle et al. analysis does not validate them.

Replogle et al. screens. The primary results used 155 of 156 K562 and all 117 RPE1 regulators. The response-frequency score reached AP 0.081 in K562 and 0.167 in RPE1, 2.8 and 1.7 times the Pearson values; in RPE1, 777 of 5,000 genes responded to at least 10% of knockdowns and held 48% of all positives. In the specific-responder analysis, unpruned RustScenic importance and Pearson were similar (0.0184 and 0.0191 in K562, 0.0201 and 0.0200 in RPE1, against 0.0163 and 0.0185 for uninformative scores; no interval computed). The networks were fitted to unperturbed control cells of one line, where TF–gene correlations had standard deviations of 0.023 (K562) and 0.034 (RPE1), against 0.011 and 0.010 expected from sampling alone. Refitting RustScenic on 50,000 K562 knockdown cells of non-TF genes, disjoint from the evaluation cells, raised unpruned-importance AP only from 0.0258 to 0.0276 (seed 777, both with 255-bin builds; Pearson 0.0300); this refit was not repeated with version 0.7.0. With version 0.7.0, the original stopping rule on the control cells raised it from 0.0257 to 0.0281 in K562 and from 0.0560 to 0.0630 in RPE1, still below Pearson (one seed each).

#### Supplementary Note 13. Regulon response to perturbation

We tested whether each perturbation distinguished the corresponding TF’s activating regulon from others. The analysis used frozen control-cell networks from Note 12. Each screen contributed three RustScenic 0.7.0 networks, three pySCENIC 0.12.1 networks (seeds 777 to 779) and one based on absolute Pearson correlation. The Replogle screen used standard SCENIC modules and the Norman screen used the top-50 definition. Only 7 to 11 of 41 activated TFs and 19 to 28 of 197 knocked-down TFs had an eligible regulon per network. We excluded self-targets and required at least five measured targets.

The threshold of 20 perturbed cells applied before filtering capture batches. For a TF we retained batches with at least two perturbed cells and ten held-out control cells. Nine knockdown TFs retained fewer than 20 cells across qualifying batches. The median counts per qualifying TF–batch pair were 3 perturbed cells and 46 controls for knockdown (6,315 pairs) and 69.5 and 297.5 for activation (328 pairs). We summed counts within each group before converting to CPM. Each batch received a weight proportional to its perturbed cell count, the same weight for the two groups.

In the original analysis we averaged batch differences in log2(1 + CPM). With small groups, unequal sampling can affect the two log means differently. In the post hoc analysis we first averaged each group’s CPM across batches, then subtracted the two log-transformed averages. No cell, gene, fitted network or batch weight changed. This test concerns regulon scores and is separate from the count-based gene-level response calls in Note 12.

For each network we pooled the direction-adjusted t statistics from the membership regressions across eligible perturbations. The positive class comprised the perturbed TF’s own regulon and the negative class the remaining regulons. We calculated percentile intervals by resampling perturbations with replacement 2,000 times and retaining all their scores. Means below give equal weight to each network of a method. Within-perturbation ranks describe relative responses and do not determine the direction of absolute change.

| Screen and method | Log first | Average first | Log first, shared TFs | Average first, shared TFs |
| --- | --- | --- | --- | --- |
| Activation, RustScenic | 0.781 | 0.798 | 0.852 | 0.847 |
| Activation, pySCENIC | 0.822 | 0.844 | 0.872 | 0.870 |
| Activation, correlation | 0.654 | 0.697 | 0.902 | 0.893 |
| Knockdown, RustScenic | 0.420 | 0.574 | 0.398 | 0.561 |
| Knockdown, pySCENIC | 0.415 | 0.546 | 0.377 | 0.556 |
| Knockdown, correlation | 0.456 | 0.623 | 0.358 | 0.595 |

The last two columns restrict perturbations to those covered in all seven networks (three TFs for activation and 14 for knockdown). Each network retains its own comparison regulons. After averaging first, all six fitted knockdown networks had 95% intervals spanning 0.5. The single correlation network gave 0.623 (0.512 to 0.727). These intervals condition on the observed networks and eligible TFs.

After activation, SPI1 and CEBPE ranked in the top three in every network covering them under both calculations. The knockdown results changed more. For example, the YBX1 regulon ranked last in all three RustScenic networks in the original analysis, then ranked 31 of 116, 19 of 121 and 23 of 106 when averaging first. For HMGA1, ILF2, YY1 and YBX1 the original target means decreased less than the panel mean in all 12 RustScenic comparisons. The low ranks therefore did not indicate an absolute increase.

The original random controls sampled at least five genes even for smaller sets excluded from the real scores. This introduced additional regulons in nine of 14 networks and additional covered perturbations in four. We repeated the controls using only scored TFs and matching each target count exactly. We sampled genes without replacement, excluding the TF itself, in 20 draws with the same sets for both calculations. Mean control AUROCs by method and screen ranged from 0.49 to 0.53.

**Supplementary Table S10.** Original per-network perturbation AUROCs, coverage, bootstrap intervals, rank summaries and historical random controls.

**Supplementary Table S17.** Per-network results for both orders of aggregation, matched random controls and the restriction to perturbations covered in all seven networks. The analysis archive contains the network and TF results and the sensitivity script.

#### Supplementary Note 14. Lineage regulators

##### RNA lineage case study

BMMC RNA from seven training donors (20,000 training cells) and three held-out donors. Five lineage regulators were chosen in advance: SPI1 (myeloid), GATA1 (erythroid), PAX5 and EBF1 (B cells) and TCF7 (T cells). With the standard SCENIC module definitions (top-50 targets per TF, 75th and 90th percentile weight and top 5, 10 and 50 TFs per target; 1,069 expressed TFs, 11,724 genes, one seed), RustScenic 0.7.0 produced an activating EBF1 regulon with a held-out-donor AUROC of 0.978, against 0.907 for EBF1’s own expression and about 0.5 for size-matched random gene sets (Table S11), but no activating PAX5 regulon: the network gave PAX5 2,103 edges, but no activating PAX5 module passed motif pruning, and PAX5 was also absent with a 5,000-gene panel. SPI1 and GATA1 reached 0.974 and 0.965, and TCF7 formed only a repressing regulon. With the 255-bin build (version 0.6.1), the same configuration had produced activating PAX5 and EBF1 regulons (0.974 and 0.989, against 0.869 and 0.907 for each regulator’s own expression), and SPI1 and GATA1 had reached 0.993 and 0.969. These analyses used data already inspected during development and are not an untouched confirmation (case study).

##### RNA-only regulator presence

With the top-50 module configuration, RNA-only RustScenic runs on the same donor split lacked PAX5 and EBF1 in the one seed fitted (seed 777; 5,000- and 11,724-gene panels), both with version 0.7.0 on HPC and with version 0.6.1 locally; Supplementary Note 9 gives their presence in the three-seed HPC runs of the pre-specified test. The 1,069 TFs are the TFs of the SCENIC human list detected in at least 1% of training cells with non-zero variance.

#### Supplementary Note 15. Correlation in place of GRNBoost2

On the first 100,000 atlas cells, absolute Pearson correlation between every TF and gene took 0.7 seconds and regulon construction 4.9 seconds on a laptop, giving 64 regulons. Compared with the three pySCENIC networks, the regulon-name overlap was 0.490 (pySCENIC with itself 0.484), the target overlap of shared regulons 0.298 (0.439) and the median activity correlation 0.841 (0.915); against RustScenic the values were 0.434, 0.288 and 0.842.

On BMMC RNA (20,000 training cells, 11,724 genes and 1,069 TFs; held-out donors as in Supplementary Note 14), correlation regulons were built with the standard SCENIC module definitions used for the RustScenic case-study fit (one seed) and evaluated with the unchanged evaluation script. Supplementary Table S11 gives every regulator on the primary and extended lists. Over the 29 extended regulators, RustScenic had an activating regulon for 20 and correlation for 22; 18 and 15 reached an AUROC of 0.8, and 15 and 13 reached 0.9. Random-set AUROCs depend on the order in which sets are drawn, so they differ slightly from those of Supplementary Note 14 (EBF1 0.491 here, 0.511 there).

**Supplementary Table S11.** Held-out-donor lineage AUROC for RustScenic and correlation regulons, with each regulator’s expression and size-matched random gene sets.

#### Additional analyses of archived networks

**Supplementary Table S12.** Identical-input comparisons by seed. Shared signed regulons, target overlap, motif enrichment and AUCell agreement (Supplementary Note 4).

**Supplementary Table S13.** Ratios of AUPRC and early precision to random baselines by reference, implementation, rule and seed, alongside published BEELINE values (Supplementary Note 11).

#### Supplementary table workbook

All tables are provided as sheets of one Excel workbook, Supplementary_Tables.xlsx, one sheet per table; sheets made from CSV files hold their values to Excel’s 15 significant digits, and the source CSV files give full precision. Tables S1, S5, S7 and S9 are also printed in this document.

- **Supplementary Table S1.** Study design and evidence hierarchy (in this document).
- **Supplementary Table S2.** Original 28 runs on 6 to 7 December with node ID, CPU model, times and peak memory by stage. same-node-runs.csv
- **Supplementary Table S3.** Original 6 to 7 December fidelity ratio by number of top targets, cell number and panel, with TF-bootstrap 95% intervals. fidelity-by-k.csv
- **Supplementary Table S4.** Agreement of regulons and per-cell activity within and between tools. regulon-agreement.csv
- **Supplementary Table S5.** Regulon concordance between the current and original rules in BMMC (in this document). rules_concordance.out
- **Supplementary Table S6.** Tree budgets against the current and original stopping rules. tree-budgets.csv
- **Supplementary Table S7.** Average precision, reference prevalence and retained-edge recall against four experimental RNA reference networks for unpruned GRN and motif-pruned networks, mean of three seeds. rna-reference-recovery.csv
- **Supplementary Table S8.** Per-seed tracing of reference links through the shared gene panel, positive inference weights and motif-pruned networks, with retained hits relative to uniform and to matched-budget original rankings (RustScenic rows from the version 0.7.0 refits). rna-reference-coverage.csv
- **Supplementary Table S9.** Average precision in the calibrated Replogle et al. analysis, by screen and method (in this document).
- **Supplementary Table S10.** Regulon response to perturbation for every network. regulon-response.csv
- **Supplementary Table S11.** Held-out-donor lineage AUROC for RustScenic and correlation regulons. lineage-correlation.csv
- **Supplementary Table S12.** Identical-input comparisons by seed. Shared signed regulons, target overlap, motif enrichment and AUCell agreement (Supplementary Note 4).
- **Supplementary Table S13.** Ratios of AUPRC and early precision to random baselines by reference, implementation, rule and seed, alongside published BEELINE values (Supplementary Note 11).
- **Supplementary Table S14.** The 250-tree comparison for 100,000 cells, including paired workflow and network results and top-target agreement.
- **Supplementary Table S15.** The 20,000-cell network timings by TF count and density and the within-seed contrasts.
- **Supplementary Table S16.** Full-panel timing, peak memory and fidelity across three seeds. This extends the two-seed results in S2 and S3.
- **Supplementary Table S17.** Perturbation AUROCs by aggregation order, with matched controls and common TF coverage. Source data are in `results/sensitivity/networks.csv` in the analysis archive.
