## Supplementary Code and Results for "RustScenic accelerates atlas-scale SCENIC and shows how a scikit-learn update silently truncates GRNBoost2 training": beeline_ratios.py

```
"""Recalculate directed recovery ratios on the manuscript's four development references.
Arguments: 29 Nov inputs/beeline-dev, November runs (beeline-dev and
beeline-sklearn122 directories), 0.7.0 extracted/beeline/runs/beeline-dev,
BEELINE Fig. 5 source CSV, output directory. Requires pandas, numpy and sklearn.
"""
import json
import sys
from pathlib import Path

import numpy as np
import pandas as pd
from sklearn.metrics import auc, precision_recall_curve, average_precision_score


def ratios(y, scores):
    p, r, _ = precision_recall_curve(y, scores)
    k = int(y.sum())
    positive = scores[scores > 0]
    if not len(positive):
        raise ValueError('No positive predictions')
    cutoff = np.sort(positive)[-min(k, len(positive))]
    selected = scores >= cutoff
    return dict(auprc_ratio=auc(r, p) / y.mean(), epr=y[selected].mean()/y.mean(),
                k=k, selected=selected.sum(), prevalence=y.mean(), ap=average_precision_score(y, scores))


def main(inputs, reference, native, fig5, out):
    published = pd.read_csv(fig5, header=None, skiprows=3)
    out.mkdir(parents=True, exist_ok=True)
    records = []
    for name in ['hESC', 'mDC', 'mESC']:
        meta = json.loads((inputs/name/'input.json').read_text())
        genes, tfs = meta['genes'], meta['tfs']
        set_tf, set_gene = set(tfs), set(genes)
        for desc in meta['references']:
            truth = pd.read_table(inputs/name/desc['file'], dtype=str)
            known = {(a,b) for a,b in zip(truth.TF,truth.target) if a in set_tf and b in set_gene and a!=b}
            sources = sorted({a for a,b in known})
            pairs = [(a,b) for a in sources for b in genes if a!=b]
            y = np.array([p in known for p in pairs],dtype=int)
            assert y.sum()==desc['eligible_links'] and len(sources)==desc['supported_tfs']
            tag = 'log/gof' if desc['reference_type']=='perturbation' else 'Cell-type specific ChIP-Seq'
            row = published[(published[0]==tag) & (published[1]==name)]
            assert len(row)==1
            # Transcribed from Pratapa et al. Supplementary Fig. 9 (GRNB, TFs+1000).
            # Dark cells denote <1 and are never imputed a numeric value.
            published_auc = '1.2' if tag=='log/gof' else {'hESC':'<1','mDC':'1.0','mESC':'1.1'}[name]
            for seed in (777,778,779):
                for method, rule, path in [
                    ('Arboreto', 'original', reference/'beeline-sklearn122'/name/f'reference_cross-{seed}.parquet'),
                    ('Arboreto', 'current', reference/'beeline-dev'/name/f'reference_cross-{seed}.parquet'),
                    ('RustScenic', 'original', native/name/f'native_same-{seed}.parquet'),
                    ('RustScenic', 'current', native/name/f'native_cross-{seed}.parquet'),
                    ('RustScenic', 'fixed250', native/name/f'native_trees250-{seed}.parquet')]:
                    net = pd.read_parquet(path).set_index(['TF','target'])
                    assert net.index.is_unique and net.importance.ge(0).all()
                    s = net.importance.reindex(pairs, fill_value=0).to_numpy(dtype=float)
                    records.append(dict(reference=desc['file'], method=method, rule=rule, seed=seed,
                                        beeline_auprc=published_auc, beeline_epr=float(row.iloc[0,16]),
                                        **ratios(y,s)))
    data=pd.DataFrame(records)
    assert len(data)==60
    data.to_csv(out/'per-seed.csv',index=False)
    table=data.groupby(['reference','method','rule','beeline_auprc','beeline_epr'])[['auprc_ratio','epr','ap']].mean()
    table.to_csv(out/'means.csv')
    print(table.round(4).to_string())


if __name__=='__main__':
    main(*map(Path,sys.argv[1:]))
```
