## Supplementary Code and Results for "RustScenic accelerates atlas-scale SCENIC and shows how a scikit-learn update silently truncates GRNBoost2 training": check_followup.py

```
"""Rebuild and verify S14–S16 source tables from the two extracted December returns."""
import argparse
import hashlib
import json
from pathlib import Path
import tempfile

import pandas as pd

from minerva_results import analyse, require, PACKAGE
from workflow_agreement import summarise

REFERENCE = Path(__file__).resolve().parents[1] / 'results/2026-12-17/analysis'


def verify_return(root):
    entries = json.loads((root/'OUTPUT-INVENTORY.json').read_text())
    names = {e['path'] for e in entries}
    require(len(names) == len(entries) == 377, 'return inventory')
    for item in entries:
        path = root/item['path']
        require(path.resolve().is_relative_to(root.resolve()) and path.stat().st_size == item['bytes'], path)
        with path.open('rb') as stream:
            require(hashlib.file_digest(stream, 'sha256').hexdigest() == item['sha256'], path)
    require((root/'package/expected-inputs.json').read_bytes() ==
            (PACKAGE/'expected-inputs.json').read_bytes(), 'input specification')
    jobs = json.loads((root/'RUN-STATUS.json').read_text())['jobs']
    require(len(jobs) == 7 and sum(len(j['arms']) for j in jobs.values()) == 32, 'job count')
    require(all(j['status'] == 'complete' and set(j['arms'].values()) == {'complete'}
                for j in jobs.values()), 'incomplete jobs')


def check_results(returned, previous, inputs, out):
    verify_return(returned)
    for family in ('fixed250', 'factorial', 'fullpanel'):
        analyse(returned, family, previous, out, inputs)
    rows = [r for family in ('fixed250', 'fullpanel') for r in summarise(returned, previous, family)]
    pd.DataFrame(rows).to_csv(out/'workflow-agreement.csv', index=False)
    generated = sorted(p.name for p in out.glob('*.csv'))
    require(len(generated) == 13 and generated == sorted(p.name for p in REFERENCE.glob('*.csv')),
            'follow-up table list')
    for name in generated:
        pd.testing.assert_frame_equal(pd.read_csv(out/name), pd.read_csv(REFERENCE/name),
                                      rtol=1.e-10, atol=1.e-12, obj=name)
    print('PASS. Verified 377 inventory entries, 7 jobs, 32 new runs and all 13 follow-up CSVs.')


if __name__ == '__main__':
    parser = argparse.ArgumentParser(description=__doc__)
    parser.add_argument('returned', type=Path, help='17 December extracted results')
    parser.add_argument('previous', type=Path, help='7 December extracted results')
    parser.add_argument('inputs', type=Path, help='Extracted 6 December input directory')
    args = parser.parse_args()
    with tempfile.TemporaryDirectory() as temp:
        check_results(args.returned, args.previous, args.inputs, Path(temp))
```
