## Supplementary Code and Results for "RustScenic accelerates atlas-scale SCENIC and shows how a scikit-learn update silently truncates GRNBoost2 training": check_headlines.py

```
"""Regenerate 7 December evidence (S2, S3, S6). See check_followup.py for S14 to S16."""
import argparse
import json
from itertools import combinations, product
from pathlib import Path

import numpy as np
import pandas as pd


SEEDS = (777, 778, 779)
TOOLS = ('rustscenic', 'pyscenic')
SETTINGS = ('current', 'trees25', 'trees50', 'trees100', 'trees250', 'trees500', 'trees1000', 'original')
TABLES = Path(__file__).resolve().parents[1] / 'docs/paper/tables'


def check(condition, context):
    if not condition:
        raise ValueError(f'Inconsistent or incomplete evidence: {context}')


def compare(filename, rows, keys):
    actual = pd.DataFrame(rows).set_index(keys, verify_integrity=True).sort_index()
    saved = pd.read_csv(TABLES / filename).set_index(keys, verify_integrity=True).sort_index()
    check(actual.index.equals(saved.index), (filename, 'row identifiers'))
    for field in actual:
        same = np.isclose(actual[field], saved[field], rtol=1e-10, atol=1e-12)
        if not same.all():
            key = actual.index[~same][0]
            raise ValueError(f'{filename} {key} {field}: computed {actual.at[key, field]}, '
                             f'CSV contains {saved.at[key, field]}')
    return actual


def read_run(path, cells, seed, genes, tfs):
    r = json.loads((path / 'result.json').read_text())
    m = json.loads((path / 'monitor.json').read_text())
    mem = pd.read_csv(path / 'memory.csv')
    check(r['status'] == m['status'] == 'complete' and m['exit_code'] == 0, path)
    check((r['cells'], r['seed'], r['genes'], r['tfs']) == (cells, seed, genes, tfs), path)
    check(r['fit']['target_count'] == genes and r['job_id'] and r['host'], path)
    check(len(mem) == m['memory_samples'] and m['pss_incomplete_samples'] == 0
          and mem.missing.eq(0).all() and mem.pss_mb.notna().all()
          and np.isclose(mem.pss_mb.max(), m['peak_tree_pss_mb'], rtol=1e-10, atol=1e-12),
          path / 'memory.csv')
    return r, m['process_wall_s'] / 60, mem.groupby('phase').pss_mb.max() / 1000


def ranked(path, count, k):
    edges = pd.read_parquet(path / 'network.parquet', columns=['TF', 'target', 'importance'])
    check(len(edges) == count, path / 'network.parquet')
    # Match the common precision used in the study before ranking tied targets by name.
    edges['importance'] = edges.importance.astype('float32')
    positive = edges[(edges.importance > 0) & (edges.TF != edges.target)]
    ordered = positive.sort_values(['TF', 'importance', 'target'], ascending=[True, False, True])
    return {tf: g.target.iloc[:k].tolist() for tf, g in ordered.groupby('TF', sort=False)}


def jaccard(a, b):
    return len(a & b) / len(a | b) if a or b else np.nan


def overlaps(pairs, tfs):
    return np.array([[jaccard(a.get(tf, set()), b.get(tf, set())) for tf in tfs] for a, b in pairs])


def fidelity(nets, cells, genes, n_tf):
    tfs = sorted(set().union(*nets['rustscenic'], *nets['pyscenic']))
    check(len(tfs) == n_tf, (cells, genes, 'TF count'))
    draws = np.random.default_rng(20261206).integers(n_tf, size=(2000, n_tf))
    for k in (10, 50, 100, 500):
        rust, py = [[{tf: set(targets[:k]) for tf, targets in net.items()}
                     for net in nets[tool]] for tool in TOOLS]
        within_py = np.nanmean(overlaps(combinations(py, 2), tfs), axis=0)
        within_rust = np.nanmean(overlaps(combinations(rust, 2), tfs), axis=0)
        between = np.nanmean(overlaps(product(rust, py), tfs), axis=0)
        ratio = np.nanmean(between) / np.nanmean(within_py)
        bootstrap = np.nanmean(between[draws], axis=1) / np.nanmean(within_py[draws], axis=1)
        lo, hi = np.percentile(bootstrap, [2.5, 97.5])
        yield dict(panel=f'{genes:,} genes, {n_tf} TFs', cells=cells, k=k, TFs=n_tf,
                   within_pyscenic=np.nanmean(within_py), within_rustscenic=np.nanmean(within_rust),
                   between=np.nanmean(between), fidelity=ratio, ci_low=lo, ci_high=hi)


def paired_runs(root):
    rows, ratios = [], []
    versions = {'rustscenic': '0.7.0', 'pyscenic': '0.12.1', 'arboreto': '0.1.6', 'scikit-learn': '1.3.2'}
    for cells, full in [(20000, False), (100000, False), (500000, False), (1306127, False), (100000, True)]:
        family, genes, tfs, seeds = ('fullpanel', 9612, 913, SEEDS[:2]) if full else ('samenode', 3000, 256, SEEDS)
        nets = {tool: [] for tool in TOOLS}
        jobs, inputs = set(), set()
        for seed in seeds:
            pair = []
            for tool in TOOLS:
                path = root / family / f'n{cells}-seed{seed}' / tool
                r, minutes, peaks = read_run(path, cells, seed, genes, tfs)
                check(r['tool'] == tool and r['threads'] == 16 and versions.items() <= r['versions'].items(), path)
                inputs.add((json.dumps(r['input_manifest'], sort_keys=True), r['database_sha256']))
                pair.append((r['job_id'], r['host']))
                nets[tool].append(ranked(path, r['edges'], 500))
                rust = tool == 'rustscenic'
                grn = r['pipeline_elapsed' if rust else 'stages_s']['grn'] / 60
                rows.append(dict(family=family, cells=cells, seed=seed, tool=tool, genes=genes, tfs=tfs,
                                 workflow_min=minutes, peak_pss_gb=peaks.max(), grn_min=grn,
                                 grn_peak_pss_gb=peaks['pipeline_grn_4' if rust else 'grn'],
                                 trees_median=r['fit']['fitted_trees_median'], trees_max=r['fit']['fitted_trees_max'],
                                 regulons=r['regulons']))
            check(pair[0] == pair[1], (family, cells, seed, 'same job and node'))
            jobs.add(pair[0][0])
        check(len(jobs) == len(seeds) and len(inputs) == 1, (family, cells, 'jobs or inputs'))
        ratios.extend(fidelity(nets, cells, genes, tfs))
    runs = compare('same-node-runs.csv', rows, ['family', 'cells', 'seed', 'tool'])
    scores = compare('fidelity-by-k.csv', ratios, ['panel', 'cells', 'k'])
    rust, py = (runs.xs(tool, level='tool') for tool in TOOLS)
    # Pair within jobs before taking medians. Dividing the two medians is different.
    summary = pd.DataFrame(dict(rust_min=rust.workflow_min, rust_GB=rust.peak_pss_gb,
                                py_min=py.workflow_min, py_GB=py.peak_pss_gb,
                                speedup=py.workflow_min / rust.workflow_min,
                                saved_pct=100 * (1 - rust.peak_pss_gb / py.peak_pss_gb),
                                grn_speedup=py.grn_min / rust.grn_min,
                                grn_saved_pct=100 * (1 - rust.grn_peak_pss_gb / py.grn_peak_pss_gb)))
    print('S2. Initial short-training runs. S16 extends the full panel to three seeds.')
    medians = summary.groupby(level=['family', 'cells']).median()
    print(medians.sort_index(ascending=[False, True]).round(4).to_string())
    print('S3. Initial fidelity by k. Use S14 for 250 trees and S16 for the full panel.')
    print(scores.round(6).to_string())


def budgets(root):
    rows = []
    for cells in (20000, 100000):
        jobs, inputs = {}, set()
        for setting in SETTINGS:
            fits, regs, nets, times, memory = [], [], [], [], []
            for seed in SEEDS:
                path = root / 'budget' / f'n{cells}-seed{seed}' / setting
                r, _, peaks = read_run(path, cells, seed, 3000, 256)
                check(r['rustscenic'] == '0.7.0' and r['setting'] == setting, path)
                job = (r['job_id'], r['host'])
                check(jobs.setdefault(seed, job) == job, (path, 'budget job and node'))
                inputs.add(json.dumps(r['input_manifest'], sort_keys=True))
                fit = r['fit']
                if setting.startswith('trees'):
                    check(fit['early_stop_window'] == 0 and
                          fit['fitted_trees_min'] == fit['fitted_trees_max'] == int(setting[5:]), path)
                else:
                    mode = 'arboreto' if setting == 'current' else 'paired_oob'
                    check(fit['early_stop_window'] == 25 and fit['early_stop_mode'] == mode, path)
                fits.append(fit)
                times.append(r['grn_s'] / 60)
                memory.append(peaks.max())
                nets.append({tf: set(v) for tf, v in ranked(path, r['edges'], 50).items()})
                regs.append(json.loads((path / 'regulons.json').read_text()))
                check(len(regs[-1]) == r['regulons'], path / 'regulons.json')
            tfs = sorted(set().union(*nets))
            overlap = np.nanmean(overlaps(combinations(nets, 2), tfs), axis=1).mean()
            minutes = np.median(times)
            if setting == 'current':
                baseline_time, baseline_overlap = minutes, overlap
            shared_targets = [np.mean([jaccard(set(a[k]), set(b[k])) for k in a.keys() & b.keys()])
                              for a, b in combinations(regs, 2)]
            rows.append(dict(cells=cells, setting=setting, grn_min=minutes, peak_pss_gb=np.median(memory),
                             trees_mean=np.mean([f['fitted_trees_mean'] for f in fits]),
                             trees_median=np.mean([f['fitted_trees_median'] for f in fits]),
                             top50_seed_overlap=overlap, cost_vs_current=minutes / baseline_time,
                             overlap_vs_current=overlap / baseline_overlap,
                             regulons_mean=np.mean([len(r) for r in regs]),
                             regulons_in_all_3_seeds=len(set.intersection(*map(set, regs))),
                             regulon_name_jaccard=np.mean([jaccard(set(a), set(b)) for a, b in combinations(regs, 2)]),
                             regulon_target_jaccard=np.mean(shared_targets)))
        check(len(set(jobs.values())) == len(SEEDS) and len(inputs) == 1, (cells, 'budget jobs or inputs'))
    table = compare('tree-budgets.csv', rows, ['cells', 'setting'])
    print('Table 1. RustScenic only')
    fields = ['trees_mean', 'grn_min', 'cost_vs_current', 'top50_seed_overlap', 'regulons_in_all_3_seeds']
    print(table[fields].reindex(SETTINGS, level='setting').round(5).to_string())


if __name__ == '__main__':
    parser = argparse.ArgumentParser(description=__doc__)
    parser.add_argument('archive', type=Path, help='Extracted directory containing samenode, fullpanel and budget')
    archive = parser.parse_args().archive
    paired_runs(archive)
    budgets(archive)
    print('PASS: 28 paired workflow runs, 20 fidelity rows and 48 RustScenic budget runs.')
```
