## Supplementary Code and Results for "RustScenic accelerates atlas-scale SCENIC and shows how a scikit-learn update silently truncates GRNBoost2 training": check_public.py

```
"""Check the published mouse atlas outputs. No cluster, scheduler or input files needed."""
from pathlib import Path
import argparse
import hashlib
import json

import pandas as pd
from check_headlines import budgets, paired_runs, fidelity, ranked, read_run, check
from workflow_agreement import summarise
from target_weighting import analyse

BASE = Path(__file__).resolve().parents[1] / 'results'
REF = BASE / '2026-12-17' / 'analysis'


def compare(frame, name):
    expected = pd.read_csv(REF / name)
    pd.testing.assert_frame_equal(frame.reset_index(drop=True), expected, rtol=1e-10, atol=1e-12)
    print('Verified', name)


def followup(first, second, family):
    grid = family == 'factorial'
    genes = 3000 if family == 'fixed250' else 9612
    cells = 20000 if grid else 100000
    conditions = [(n, d) for n in (256, 913) for d in ('thin', 'native')] if grid else [
        (256 if genes == 3000 else 913, 'original')]
    nets = {'pyscenic': [], 'rustscenic': []}
    rows = []
    for seed in (777, 778, 779):
        folder = first if family == 'fullpanel' and seed < 779 else second
        pairs = set()
        for ntf, arm in conditions:
            stem = f'{ntf}-{arm}' if grid else 'n100000'
            for tool in nets:
                path = folder / family / f'{stem}-seed{seed}' / tool
                r, minutes, peaks = read_run(path, cells, seed, genes, ntf)
                check(r['tool'] == tool and r['threads'] == 16, path)
                pairs.add((r['host'], r['job_id']))
                if family == 'fixed250':
                    check(r['fit']['fitted_trees_min'] == r['fit']['fitted_trees_max'] == 250, path)
                if not grid:
                    nets[tool].append(ranked(path, r['edges'], 500))
                staged = grid or tool == 'pyscenic'
                rows.append(dict(family=family, seed=seed, tfs=ntf, arm=arm, tool=tool,
                    density=r.get('density'), db=r['database_sha256'], matrix=r.get('csr_sha256'),
                    tf_list=r.get('tfs_sha256'), trees=r['fit']['fitted_trees_mean'],
                    grn_s=r['stages_s' if staged else 'pipeline_elapsed']['grn'],
                    wall_s=minutes*60, peak_pss_mb=peaks.max()*1000,
                    grn_pss_mb=peaks['grn' if staged else 'pipeline_grn_4']*1000))
        check(len(pairs) == 1, (family, seed))
    runs = pd.DataFrame(rows)
    compare(runs, family+'-runs.csv')
    wide = runs.pivot(index=['seed','tfs','arm'], columns='tool',
                      values=['grn_s','grn_pss_mb','wall_s','peak_pss_mb'])
    speed = pd.DataFrame(index=wide.index)
    for label, time, mem in [('grn_', 'grn_s', 'grn_pss_mb'), ('', 'wall_s', 'peak_pss_mb')]:
        if grid and not label:
            continue
        speed[label+'speedup' if label else 'workflow_speedup'] = wide[time].pyscenic / wide[time].rustscenic
        speed[label+'pss_saving_pct'] = 100*(1-wide[mem].rustscenic/wide[mem].pyscenic)
    compare(speed.reset_index(), family+'-paired.csv')
    compare(speed.groupby(['tfs','arm']).median().reset_index(), family+'-medians.csv')
    if grid:
        g = speed.grn_speedup.unstack(['tfs','arm'])
        effects = pd.DataFrame(index=g.index)
        for arm in ('native','thin'):
            effects['tf_ratio_'+arm] = g[913,arm] / g[256,arm]
        for ntf in (256,913):
            effects[f'density_ratio_{ntf}'] = g[ntf,'native'] / g[ntf,'thin']
        effects['interaction_ratio'] = effects.tf_ratio_native / effects.tf_ratio_thin
        compare(effects.reset_index(), 'factorial-effects.csv')
    else:
        k = pd.DataFrame(fidelity(nets,cells,genes,ntf)).drop(columns=['cells','panel'])
        k.insert(0,'networks',family)
        compare(k,family+'-fidelity.csv')


def main():
    parser = argparse.ArgumentParser(description=__doc__)
    parser.add_argument('release', type=Path, help='Folder containing Dec07, Dec17 and SHA256SUMS')
    root = parser.parse_args().release
    for line in (root/'SHA256SUMS').read_text().splitlines():
        digest, name = line.split('  ')
        p = (root/name).resolve()
        check(p.is_relative_to(root.resolve()), name)
        with p.open('rb') as stream:
            check(hashlib.file_digest(stream, 'sha256').hexdigest() == digest, name)
    first, second = root/'Dec07', root/'Dec17'
    paired_runs(first)
    budgets(first)
    for family in ('fixed250','factorial','fullpanel'):
        followup(first,second,family)
    compare(pd.DataFrame(r for f in ('fixed250','fullpanel')
                         for r in summarise(second,first,f)), 'workflow-agreement.csv')
    weights = pd.DataFrame([*analyse(first,'samenode'), *analyse(second,'fixed250')])
    pd.testing.assert_frame_equal(weights,pd.read_csv(BASE/'sensitivity/target-weighting.csv'),
                                  rtol=1e-10, atol=1e-12)
    print('PASS. Public benchmark outputs reproduce the initial tables, 13 follow-up CSVs and weighting check.')


if __name__ == '__main__':
    main()
```
