## Supplementary Code and Results for "RustScenic accelerates atlas-scale SCENIC and shows how a scikit-learn update silently truncates GRNBoost2 training": compare_tables.py

```
"""Check regenerated CSVs against the original results in the supplementary archive."""
import argparse
from pathlib import Path

import pandas as pd


def check(group, output):
    original = Path(__file__).resolve().parents[1] / 'results' / group
    if original.resolve() == output.resolve():
        raise ValueError("Regenerate into a separate directory.")
    files = sorted(original.glob('*.csv'))
    if not files or [f.name for f in files] != sorted(p.name for p in output.glob('*.csv')):
        raise ValueError(f'Unexpected CSV list in {output}')
    for path in files:
        pd.testing.assert_frame_equal(pd.read_csv(path), pd.read_csv(output / path.name),
                                      rtol=1e-10, atol=1e-12, obj=path.name)
    print(f'PASS. Matched {len(files)} reference CSVs for {group}.')


if __name__ == '__main__':
    parser = argparse.ArgumentParser(description=__doc__)
    parser.add_argument('group', choices=('beeline', 'identical', 'sensitivity'))
    parser.add_argument('output', type=Path)
    args = parser.parse_args()
    check(args.group, args.output)
```
