## Supplementary Code and Results for "RustScenic accelerates atlas-scale SCENIC and shows how a scikit-learn update silently truncates GRNBoost2 training": HEADLINES.md

# Recheck the December benchmarks

For the public Zenodo files, use the [public benchmark check](../README.md#public-benchmark-check). The instructions below apply to original unredacted archives only.

Use both December 2026 Minerva returns, extracted into separate directories. The first check covers the 7 December results. The supplementary code archive contains the reference CSVs and this checker. The large raw return is separate. For the 7 December `SEND_BACK.tar.gz`, the SHA-256 is `53daa9fbe8860603e7ae3c8e075b491cb8a587838ababeb3b72873e0ee2e3de2`. This first digest was calculated locally. Verify file identity before extraction. Use an empty extraction directory.

Run from the unpacked supplementary code archive. The script was tested with Python 3.11.8, NumPy 1.23.5, pandas 1.5.3 and PyArrow 15.0.0. It reads saved outputs without fitting networks or submitting jobs.

```sh
python analysis/check_headlines.py /path/to/extracted > headline-check.txt
```

The supplied directory must directly contain `samenode`, `fullpanel` and `budget`. Each run needs its `result.json`, `monitor.json`, `memory.csv` and `network.parquet`. Budget runs also need `regulons.json`. Keep the three CSV files under `docs/paper/tables` in their supplied locations.

## Compare with the manuscript

- **Table 3 and S2.** Workflow time includes start-up. Peak proportional set size comes from the sampled process tree and is expressed in decimal GB. The checker pairs tools within each job, then takes the median of the per-seed speed ratios and percentage memory savings. It also checks network-only time and peak memory. The atlas row should give 42.98 versus 180.03 minutes, 6.98 versus 119.22 GB and a paired speed ratio of 4.19. This archive alone gives 12.17 for two seeds on 9,612 genes. Use S16 below for the final three-seed figure.
- **Figure 2A/B and S3.** Positive non-self links are ranked at common float32 precision, breaking ties by target name. The checker recomputes per-TF Jaccard overlap at k of 10, 50, 100 and 500, between-tool fidelity relative to pySCENIC seed overlap and 95% intervals from 2,000 TF bootstrap draws. The 100,000-cell, 3,000-gene top-50 fidelity should be 0.940.
- **Table 1 and S6.** At 100,000 cells and 250 trees, RustScenic should give 0.723 top-50 overlap between its own seeds, 40 regulons in all three seeds and 8.34 times the network runtime of its current-rule runs. These are RustScenic-only results. The 17 December return supplies the paired 250-tree comparison.

A successful run exits with code zero and prints a final PASS line. Check the regenerated numbers against the manuscript and retain the output, date, package versions and archive checksum with your review. If any check fails, record the error and resolve the discrepancy before using the figures. The script checks the numerical evidence against the CSVs. Independent author verification requires a separate review of the results.

## Fixed tree budget, expression density and full-panel replication

The 17 December `SEND_BACK.tar.gz` is 190,654,833 bytes. Its accompanying SHA-256 is `474326256a0af5eb650291dfd83c3dbba97eb3f86094d9d46cfa3d442041e1bc`. Match this value before extracting. Keep both returns and the input files separate from the code archive. The code archive contains the reference tables and analysis scripts. Recomputing from raw data also requires both returns plus the 6 December inputs listed in `minerva-rustscenic/expected-inputs.json`.

Use Python 3.11 and the libraries above plus h5py and SciPy. Supply the directory containing `fixed250`, `factorial`, `fullpanel` and `RUN-STATUS.json` first. The second directory is the earlier return used above. Keep both complete extraction trees. The follow-up also reads the December state records, job and inventory manifests, and the regulon and sampled-activity files in the 7 December full-panel runs. The third contains the input folders `atlas` and `fullpanel`. Each needs the original `input.json`, `tfs.txt` and `rna.h5` with the digests in the manifest. The preparation scripts alone cannot reconstruct byte-identical metadata.

```sh
python analysis/check_followup.py /path/to/17Dec/extracted /path/to/7Dec/extracted /path/to/rustscenic-rerun-exact-inputs
```

The check verifies 377 inventory entries and rebuilds all 13 CSVs under `results/2026-12-17/analysis` in a temporary folder. It uses the original HDF5 matrices to verify each post-run CSR digest. Sorting each cell's column indices and associated values reproduces the RustScenic workflow digest. The two earlier full-panel pairs recorded input file digests only.

- **S14 and Table 3.** Expect 16.01 and 48.99 minutes for RustScenic and pySCENIC, a median paired speed-up of 3.06 and a 95.1% reduction in peak PSS at 250 trees and NES 3. Network inference alone gives 2.98 and 61.8%. In Figure 2 the top-50 fidelity ratio is 0.968 (0.959 to 0.976).
- **S15 and Supplementary Note 3.** At 256 and 913 TFs, network speed-ups are 10.04 and 11.06 at native density and 2.32 and 2.30 after thinning. Within-seed contrasts precede aggregation.
- **S16 and Table 3.** Adding full-panel seed 779 to seeds 777 and 778 under short training gives a median workflow speed-up of 11.55. Top-50 fidelity is 0.965 (0.958 to 0.972).
- **Supplementary Note 4.** In `workflow-agreement.csv`, the mean overlap in targets of shared regulons is 0.344 across the nine cross-tool pairs for the fixed budget. This uses the actual output of each workflow.
