## Supplementary Code and Results for "RustScenic accelerates atlas-scale SCENIC and shows how a scikit-learn update silently truncates GRNBoost2 training": identical_inputs.py

```
"""Matched-module and matched-regulon comparisons using archived 0.7.0 runs.
Run with the paired benchmark environment. Arguments: paired input directory,
extracted results directory, output directory. See README for inclusion rules.
"""
import hashlib
import json
import sys
from importlib.metadata import version
from pathlib import Path

import numpy as np
import pandas as pd
from ctxcore.genesig import GeneSignature
from pyscenic.aucell import aucell
from pyscenic.transform import modules2df, df2regulons
from pyscenic.utils import modules_from_adjacencies, load_motif_annotations, REPRESSING_MODULE
import rustscenic.aucell as rs_auc
import rustscenic.cistarget as rs_ct

package = Path(__file__).resolve().parents[1]/'rustscenic/docs/paper/exact-rerun/package'
sys.path.insert(0, str(package/'families/budget'))
from data_io import load_matrix
from rankings import ProjectedRankingDatabase, native_annotations


def digest(path):
    with path.open('rb') as f:
        return hashlib.file_digest(f, 'sha256').hexdigest()


def key(tf, ctx):
    return tf + ('_repressor' if REPRESSING_MODULE in ctx else '_activator')


def compare(seed, net, expr, db, ann, out):
    # Reuse saved signs and correlations calculated on all 100,000 cells.
    links = pd.read_parquet(net)
    assert {'regulation', 'rho'} <= set(links)
    mods = list(modules_from_adjacencies(links, expr, thresholds=(), top_n_targets=(50,),
                top_n_regulators=(), min_genes=10, keep_only_activating=False))
    common = {key(m.transcription_factor, m.context): sorted(m.genes) for m in mods}
    assert len(common) == len(mods) and all(set(g) <= set(db.genes) for g in common.values())
    # Serial call to the same transformation as prune2df (1500, .05, NES 3).
    py = modules2df(db, mods, load_motif_annotations(str(ann)), weighted_recovery=False)
    ref = {key(r.transcription_factor, r.context): sorted(r.genes)
           for r in df2regulons(py) if len(r) >= 5}
    native = native_annotations(ann)
    options = dict(top_frac=.05, auc_threshold=0., nes_threshold=3., rank_universe_size=db.universe)
    enriched = rs_ct.enrich(db.frame, common, **options)
    kept = rs_ct.prune_enriched_motifs(enriched, native)
    rust = dict(rs_ct.prune_regulons(enriched, common, native, rankings=db.frame, min_genes=5, **options))
    rust = {k: sorted(v) for k, v in rust.items()}
    rn = kept.set_index(['regulon', 'motif']).nes
    pn = pd.Series({(key(tf, row['Enrichment','Context']), motif): row['Enrichment','NES']
                    for (tf, motif), row in py.iterrows()})
    assert rn.index.is_unique
    pn.index.names = rn.index.names
    matched = pd.concat([pn.rename('py'), rn.rename('rust')], axis=1)
    matched.to_csv(out/f'motifs-{seed}.csv')
    both = matched.dropna()
    shared = sorted(set(ref) & set(rust))
    genes = [len(set(ref[k]) & set(rust[k])) / len(set(ref[k]) | set(rust[k])) for k in shared]
    (out/f'genes-{seed}.json').write_text(json.dumps(dict(modules=common, pyscenic=ref, rustscenic=rust), sort_keys=True))
    # Score every reference regulon including those missed by RustScenic.
    sig = [GeneSignature(k, v) for k, v in ref.items()]
    a = aucell(expr, sig, auc_threshold=.05, noweights=True, normalize=False, seed=seed, num_workers=1)
    b = rs_auc.score(expr, ref, top_frac=.05, seed=seed)
    assert a.index.is_unique and expr.index.is_unique and set(a.index)==set(expr.index)
    assert b.index.equals(expr.index) and set(a)==set(b)==set(ref)
    a = a.loc[expr.index]
    b = b[a.columns]
    per_reg = a.corrwith(b)
    per_cell = a.corrwith(b, axis=1)
    delta = (b - a).abs().values
    assert np.isfinite(delta).all()
    pd.DataFrame({'r':per_reg,'mae':delta.mean(axis=0)}).to_csv(out/f'scores-{seed}.csv')
    return dict(seed=seed, network_sha256=digest(net), modules=len(common), py_motifs=len(pn),
                rust_motifs=len(rn), common_motifs=len(both), nes_r=both.py.corr(both.rust),
                nes_max_abs=(both.py-both.rust).abs().max(), py_names=len(ref), rust_names=len(rust),
                shared=len(shared), name_jaccard=len(shared)/len(set(ref)|set(rust)),
                mean_target_jaccard=np.mean(genes), identical_targets=genes.count(1.),
                cells=len(a), variable_cells=per_cell.count(), median_per_cell_r=per_cell.median(),
                variable_regulons=per_reg.count(), median_per_regulon_r=per_reg.median(),
                mae=delta.mean(), max_abs=delta.max())


def main(inputs, results, out):
    out.mkdir(parents=True, exist_ok=True)
    manifest = json.loads((package/'expected-inputs.json').read_text())
    for name, sha in manifest['files'].items():
        if name.startswith('motifs/') or name == 'atlas/rna.h5':
            assert digest(inputs/name)==sha, name
    versions = {k: version(k) for k in ['rustscenic','pyscenic','ctxcore','numpy','pandas','scikit-learn']}
    assert versions['rustscenic']=='0.7.0' and versions['pyscenic']=='0.12.1'
    (out/'versions.json').write_text(json.dumps(versions, indent=2))
    X, genes, cells = load_matrix(inputs/'atlas/rna.h5', 100000)
    sample = np.sort(np.random.default_rng(20261206).choice(len(cells), 10000, replace=False))
    expr = pd.DataFrame(X[sample].toarray(), columns=genes, index=np.array(cells)[sample])
    db = ProjectedRankingDatabase(inputs/'motifs/mouse-gene.feather', 'mm10-v10-genes')
    rows = []
    for seed in [777,778,779]:
        net = results/f'samenode/n100000-seed{seed}/rustscenic/network.parquet'
        rows.append(compare(seed, net, expr, db, inputs/'motifs/mouse-gene-annotations.tbl', out))
        print(rows[-1], flush=True)
    pd.DataFrame(rows).to_csv(out/'concordance.csv', index=False)


if __name__ == '__main__':
    main(*map(Path, sys.argv[1:]))
```
