## Supplementary Code and Results for "RustScenic accelerates atlas-scale SCENIC and shows how a scikit-learn update silently truncates GRNBoost2 training": minerva_results.py

```
"""Analyse one complete family at a time. Run with the paired benchmark environment."""
import argparse
from datetime import datetime
import hashlib
import json
import math
import os
from pathlib import Path
import subprocess
import sys
import tempfile

import pandas as pd
import numpy as np
import pyarrow.parquet as pq

VERSIONS = {'rustscenic': '0.7.0', 'pyscenic': '0.12.1', 'arboreto': '0.1.6', 'scikit-learn': '1.3.2'}
SEEDS = (777, 778, 779)
PACKAGE = Path(__file__).resolve().parents[1] / 'minerva-rustscenic'


def require(ok, where):
    if not ok:
        raise ValueError(f'Incomplete or mismatched benchmark: {where}')


def record(root, family, seed, ntf, density, tool):
    grid = family == 'factorial'
    fixed = family == 'fixed250'
    case = f'{ntf}-{density}' if grid else 'n100000'
    path = root / family / f'{case}-seed{seed}' / tool
    job_name = {'fixed250': f'fixed-{seed}', 'factorial': f'grid-{seed}',
                'fullpanel': f'full-{seed}' if seed == 779 else f'f-n100000-s{seed}'}[family]
    arm = f'{ntf}-{density}-{tool}' if grid else tool
    job = json.loads((root / 'RUN-STATUS.json').read_text())['jobs'][job_name]
    require(job['status'] == job['arms'][arm] == 'complete', job_name)
    state = json.loads((root / 'state' / job_name / f'{arm}.json').read_text())
    r = json.loads((path/'result.json').read_text())
    m = json.loads((path/'monitor.json').read_text())
    expected = dict(status='complete', tool=tool, cells=20000 if grid else 100000, threads=16,
                    seed=seed, genes=3000 if fixed else 9612, tfs=ntf)
    for k, value in expected.items():
        require(r[k] == value, f'{path}: {k}')
    require(all(r['versions'][k] == v for k, v in VERSIONS.items()), path)
    require(m['status'] == 'complete' and m['exit_code'] == 0 and r['host'] and r['job_id'], path)
    require(state['status'] == 'complete' and state['lsf_job'] == r['job_id']
            and state['host'] == r['host'], f'{path}: scheduler metadata')
    require(r['fit']['target_count'] == r['genes'] and r.get('fixed250', False) == fixed, path)
    require(pq.ParquetFile(path/'network.parquet').metadata.num_rows == r['edges'] > 0, path)
    if fixed:
        require(r['fit']['fitted_trees_min'] == r['fit']['fitted_trees_mean']
                == r['fit']['fitted_trees_max'] == 250, path)
    if not grid:
        sample = pq.ParquetFile(path/'sampled-activity.parquet').metadata
        require(r['regulons'] > 0 and sample.num_rows == 10000 and sample.num_columns >= r['regulons'], path)
    if not (family == 'fullpanel' and seed < 779):
        require(r['density_arm'] == density and r['csr_sha256'] and r['tfs_sha256'], path)
    grn = r['stages_s']['grn'] if grid or tool == 'pyscenic' else r['pipeline_elapsed']['grn']
    require(0 < grn <= m['process_wall_s'] and math.isfinite(m['process_wall_s']), path)
    memory = pd.read_csv(path / 'memory.csv')
    require(len(memory) == m['memory_samples'] > 0, path / 'memory.csv')
    complete_pss = (m['pss_incomplete_samples'] == 0 and memory.missing.eq(0).all()
                    and memory.pss_mb.notna().all())
    peak = float('nan')
    network_peak = float('nan')
    if complete_pss:
        peak = memory.pss_mb.max()
        require(0 < peak and math.isclose(peak, m['peak_tree_pss_mb']), path / 'memory.csv')
        phase = 'grn' if grid or tool == 'pyscenic' else 'pipeline_grn_4'
        network_peak = memory.loc[memory.phase == phase, 'pss_mb'].max()
    return dict(family=family, seed=seed, tfs=ntf, arm=density or 'original', tool=tool,
                started=datetime.fromisoformat(state['started_utc']),
                density=r.get('density'), host=r['host'], job=r['job_id'], db=r['database_sha256'],
                matrix=r.get('csr_sha256'), tf_list=r.get('tfs_sha256'),
                source=json.dumps(r['input_manifest'], sort_keys=True),
                trees=r['fit']['fitted_trees_mean'], grn_s=grn, wall_s=m['process_wall_s'],
                peak_pss_mb=peak, grn_pss_mb=network_peak,
                network=path/'network.parquet')


def check_order(data, grid):
    """Compare the logged start order with the counterbalanced schedule."""
    for (seed, ntf, arm), pair in data.groupby(['seed', 'tfs', 'arm']):
        starts = pair.set_index('tool').started
        gap = (starts.pyscenic - starts.rustscenic).total_seconds()
        rust_first = seed % 2 == 1
        if grid and (ntf, arm) in [(256, 'thin'), (913, 'native')]:
            rust_first = not rust_first
        require(gap != 0 and (gap > 0) == rust_first, f'tool order at {seed}, {ntf}, {arm}')


def csr_digest(x):
    h = hashlib.sha256()
    for a in (x.indptr, x.indices, x.data):
        h.update(memoryview(a))
    return h.hexdigest()


def verify_inputs(data, family, inputs):
    """Recreate the exact CSR layouts recorded *after* the two workflows ran."""
    import h5py
    from scipy.sparse import csr_matrix
    panel = 'atlas' if family == 'fixed250' else 'fullpanel'
    base = inputs / panel
    files = json.loads((PACKAGE/'expected-inputs.json').read_text())['files']
    for name in ('rna.h5', 'input.json', 'tfs.txt'):
        with (base / name).open('rb') as f:
            require(hashlib.file_digest(f, 'sha256').hexdigest() == files[f'{panel}/{name}'], name)
    manifest = json.loads((base/'input.json').read_text())
    require(data.source.eq(json.dumps(manifest, sort_keys=True)).all(), 'input manifest')
    grid = family == 'factorial'
    n = 20000 if grid else 100000
    with h5py.File(base/'rna.h5') as f:
        ptr = f['indptr'][:n+1]
        x = csr_matrix((f['data'][:ptr[-1]], f['indices'][:ptr[-1]], ptr),
                       shape=(n, int(f.attrs['shape'][1])))
    tfs = (base/'tfs.txt').read_text().split()
    for count, rows in data.groupby('tfs'):
        names = tfs
        if grid and count == 256:
            idx = np.sort(np.random.default_rng(20261216).choice(len(tfs), 256, replace=False))
            names = [tfs[i] for i in idx]
        tf_hash = hashlib.sha256(repr(names).encode()).hexdigest()
        require(len(names) == count and rows.tf_list.dropna().eq(tf_hash).all(), 'TF identities')
    for arm in (['native', 'thin'] if grid else ['original']):
        if arm == 'thin':
            x.data[np.random.default_rng(20261217).random(x.nnz, dtype=np.float32) >= .2] = 0
            x.eliminate_zeros()
        raw = csr_digest(x)
        if not grid:
            # Sorting permutes indices and values together within each cell.
            # AUCell in RustScenic 0.7.0 can sort this CSR object in place.
            x.sort_indices()
            require(x.has_canonical_format, 'duplicate or unsorted coordinates')
        ordered = csr_digest(x)
        for row in data[data.arm == arm].itertuples():
            if family == 'fullpanel' and row.seed < 779:
                continue  # The 7 December worker did not log CSR or TF digests.
            expected = raw if row.tool == 'pyscenic' else ordered
            require(row.matrix == expected and row.density == x.nnz / math.prod(x.shape),
                    f'CSR layout or density at {arm}, {row.seed}, {row.tool}')
        print(arm, 'source CSR', raw, 'RustScenic output layout', ordered)


def analyse(root, family, previous, out, inputs=None):
    grid = family == 'factorial'
    if family == 'fullpanel' and previous is None:
        raise ValueError('Provide --previous with the December full-panel seeds 777 and 778')
    conditions = [(n, d) for n in (256, 913) for d in ('thin', 'native')] if grid else [
        (256 if family == 'fixed250' else 913, None)]
    rows = []
    for seed in SEEDS:
        base = previous if family == 'fullpanel' and seed < 779 else root
        for count, density in conditions:
            for tool in ('pyscenic', 'rustscenic'):
                rows.append(record(base, family, seed, count, density, tool))
    data = pd.DataFrame(rows)
    db = json.loads((PACKAGE/'expected-inputs.json').read_text())['database']['sha256']
    require(data.db.eq(db).all() and data.source.nunique() == 1, 'source or database')
    check_order(data, grid)
    for _, block in data.groupby('seed'):
        require(block.host.nunique() == block.job.nunique() == 1, 'same node and job')
    require(data.job.nunique() == 3, 'distinct jobs')
    if inputs is not None:
        verify_inputs(data, family, inputs)
    else:
        require((data.groupby('arm').matrix.nunique() == 1).all(),
                'matrix within density (use --inputs to verify CSR order against source)')
    require((data.groupby('tfs').tf_list.nunique() == 1).all(), 'TF list within count')
    if grid:
        require(data.matrix.nunique() == data.tf_list.nunique() == 2, 'factorial levels')
    paired = data.pivot(index=['seed','tfs','arm'], columns='tool',
                        values=['grn_s','wall_s','peak_pss_mb','grn_pss_mb'])
    speed = pd.DataFrame(index=paired.index)
    speed['grn_speedup'] = paired.grn_s.pyscenic / paired.grn_s.rustscenic
    speed['grn_pss_saving_pct'] = (1 - paired.grn_pss_mb.rustscenic / paired.grn_pss_mb.pyscenic) * 100
    if not grid:
        speed['workflow_speedup'] = paired.wall_s.pyscenic / paired.wall_s.rustscenic
        speed['pss_saving_pct'] = (1 - paired.peak_pss_mb.rustscenic / paired.peak_pss_mb.pyscenic) * 100
    out.mkdir(exist_ok=True, parents=True)
    if grid:
        wide = speed.grn_speedup.unstack(['tfs','arm'])
        effects = pd.DataFrame(index=wide.index)
        for density in ('native','thin'):
            effects[f'tf_ratio_{density}'] = wide[913,density] / wide[256,density]
        for n in (256,913):
            effects[f'density_ratio_{n}'] = wide[n,'native'] / wide[n,'thin']
        effects['interaction_ratio'] = effects.tf_ratio_native / effects.tf_ratio_thin
        effects.to_csv(out/'factorial-effects.csv')
    else:
        script = PACKAGE / 'fidelity_intervals.py'
        with tempfile.TemporaryDirectory() as tmp:
            for r in rows:
                (Path(tmp)/f"{r['tool']}-{r['seed']}").symlink_to(r['network'].resolve())
            pats = [str(Path(tmp)/(tool+'-{seed}')) for tool in ('pyscenic','rustscenic')]
            subprocess.run([sys.executable, str(script), *pats, family, str(out/f'{family}-fidelity.csv')],
                           env=dict(os.environ, FIDELITY_SEEDS='777,778,779'), check=True)
    data.drop(columns=['source','network','host','job','started']).to_csv(out/f'{family}-runs.csv', index=False)
    speed.to_csv(out/f'{family}-paired.csv')
    # A median over only one or two recorded memory pairs cannot stand for all three.
    groups = speed.groupby(['tfs','arm'])
    summary = groups.median().where(groups.count() == len(SEEDS))
    if summary.isna().any().any():
        print('Incomplete sampling. Missing three-seed estimates are left blank.', file=sys.stderr)
    summary.to_csv(out/f'{family}-medians.csv')
    print(summary.to_string())


if __name__ == '__main__':
    p = argparse.ArgumentParser(description=__doc__)
    p.add_argument('root', type=Path)
    p.add_argument('family', choices=['fixed250','fullpanel','factorial'])
    p.add_argument('out', type=Path)
    p.add_argument('--previous', type=Path)
    p.add_argument('--inputs', type=Path, help='Root of the two extracted 6 December inputs ZIPs')
    a = p.parse_args()
    analyse(a.root, a.family, a.previous, a.out, a.inputs)
```
