## Supplementary Code and Results for "RustScenic accelerates atlas-scale SCENIC and shows how a scikit-learn update silently truncates GRNBoost2 training": motif_alignment.py

```
"""Diagnostic only. Test the motif identities returned by pySCENIC 0.12.1."""
import json
from pathlib import Path
import sys

import numpy as np
import pandas as pd
from ctxcore.rnkdb import FeatherRankingDatabase
from ctxcore.recovery import recovery
from ctxcore.genesig import GeneSignature
from pyscenic.transform import modules2df, df2regulons, module2features
from pyscenic.utils import modules_from_adjacencies, load_motif_annotations
from identical_inputs import ProjectedRankingDatabase, key, digest


def run(inputs, archive, out):
    db = ProjectedRankingDatabase(inputs/'motifs/mouse-gene.feather', 'mm10-v10-genes')
    original = FeatherRankingDatabase(str(next((inputs/'db').glob('*.feather'))), name=db.name)
    frame = original.load(GeneSignature('panel', list(db.genes)))
    assert frame.index.equals(db.frame.index) and original.total_genes == db.total_genes
    assert np.array_equal(frame.loc[:, db.frame.columns].values, db.frame.values)
    ann = load_motif_annotations(str(inputs/'motifs/mouse-gene-annotations.tbl'))
    records = []
    for seed, row in pd.read_csv(out/'concordance.csv').set_index('seed').iterrows():
        net = archive/f'samenode/n100000-seed{seed}/rustscenic/network.parquet'
        assert digest(net) == row.network_sha256
        # All correlations and signs are stored in this network.
        mods = list(modules_from_adjacencies(pd.read_parquet(net), pd.DataFrame(columns=db.genes),
                    thresholds=(), top_n_targets=(50,), top_n_regulators=(), min_genes=10, keep_only_activating=False))
        baseline = json.loads((out/f'genes-{seed}.json').read_text())
        assert {key(m.transcription_factor,m.context):sorted(m.genes) for m in mods} == baseline['modules']
        checks = []

        def aligned(db, module, annotations, weighted_recovery):
            assert not weighted_recovery
            info, curves, ranks, genes, mean2sd = module2features(db,module,annotations,weighted_recovery=False)
            if info.empty:
                return info, curves, ranks, genes, mean2sd
            ids = info.index.get_level_values(1)
            f = db.load(module).loc[ids, genes]
            for motif, incorrect in zip(ids, np.any(f.values != ranks,axis=1)):
                checks.append((key(module.transcription_factor,module.context),motif,bool(incorrect)))
            new_curves, _ = recovery(f,db.total_genes,np.ones(len(genes)),1500,.05,no_auc=True)
            return info, new_curves, f.values, genes, mean2sd

        raw = modules2df(db,mods,ann)
        changed = modules2df(db,mods,ann,module2features_func=aligned)
        assert raw.index.equals(changed.index)
        assert np.array_equal(raw['Enrichment','NES'],changed['Enrichment','NES'])
        def regs(table):
            return {key(r.transcription_factor,r.context):sorted(r.genes) for r in df2regulons(table) if len(r)>=5}
        assert regs(raw)==baseline['pyscenic']
        aligned_regs = regs(changed)
        (out/f'aligned-{seed}.json').write_text(json.dumps(aligned_regs,sort_keys=True))
        test = pd.DataFrame(checks,columns=['regulon','motif','different_rank_vector'])
        test.to_csv(out/f'identity-{seed}.csv',index=False)
        rust = baseline['rustscenic']
        for mode,targets in [('released',baseline['pyscenic']),('realigned',aligned_regs)]:
            outside = total = 0
            for name, members in targets.items():
                motifs = test.loc[test.regulon==name,'motif']
                assert len(motifs)
                outside += int((frame.loc[motifs,members].min(axis=0)>=1500).sum())
                total += len(members)
            shared = sorted(targets.keys() & rust.keys())
            similarity = [len(set(targets[k])&set(rust[k]))/len(set(targets[k])|set(rust[k])) for k in shared]
            records.append(dict(seed=seed,mode=mode,reported=len(test),mismatch=int(test.different_rank_vector.sum()),
                                memberships=total,outside=outside,regulons=len(targets),shared=len(shared),
                                mean_target_jaccard=np.mean(similarity)))
            print(records[-1],flush=True)
    pd.DataFrame(records).to_csv(out/'alignment.csv',index=False)


if __name__=='__main__':
    run(*map(Path,sys.argv[1:]))
```
