## Supplementary Code and Results for "RustScenic accelerates atlas-scale SCENIC and shows how a scikit-learn update silently truncates GRNBoost2 training": response_sensitivity.py

```
"""Audit the Fig 5 perturbation scores from frozen K562 networks, saved contrasts and group counts.
Run with Python >= 3.10, numpy, pandas and pyarrow. Requires the unpacked archives.
No network fitting. The matched null keeps the exact scored TFs, sizes and perturbed TFs,
excluding each TF from its own random set. Identical draws for both aggregation orders.
"""
import argparse
import json
from pathlib import Path
import numpy as np
import pandas as pd

SEED = 20261206


def files(root, study):
    base = root / 'RustScenic-Preprint-20261120/analyses-20261206'
    fits = root / 'RustScenic-Rerun-070-Results-20261130/extracted'
    corr = base / 'correlation-pipeline' / (study + '-k562')
    if study == 'norman':
        data = root / 'RustScenic-Minerva-Final-20261111/rustscenic-minerva-final/inputs/holdout'
        rust = str(fits / 'k562/jobs/holdout-{}/rustscenic/regulons.json')
        py = str(fits / 'k562/jobs/holdout-{}/reference/regulons.json')
        last = corr / 'correlation-original.json'
    else:
        data = root / 'RustScenic-Biology-Confirm-20261112/rustscenic-biology-confirm/inputs/k562'
        rust = str(fits / 'replogle/jobs/k562-{}/native/diverse_importance.json')
        py = str(root / 'RustScenic-Biology-Confirm-Results-Audit-20261112/returned/jobs/k562-{}/reference/reference.json')
        last = corr / 'correlation-diverse_importance.json'
    networks = [(s, Path(path.format(s))) for path in (rust, py) for s in (777, 778, 779)] + [(None, last)]
    return data, base / 'perturbation' / (study + '-k562'), networks


def read_contrasts(data, archived):
    original = pd.read_parquet(archived / 'contrasts.parquet')
    panel = json.loads((data / 'panel.json').read_text())
    groups = pd.read_csv(data / 'evaluation-groups.tsv', sep='\t').rename(columns={'gemgroup':'batch'})
    with np.load(data / 'evaluation-counts.npz') as z:
        genes = pd.Index(z['genes'].astype(str))
        selected = genes.isin(panel['genes'])
        assert original.columns.equals(genes[selected])
        counts = z['counts'][:, selected]
        totals = z['totals']
    assert len(groups) == len(totals) == len(counts)
    grouped = {}
    for (tf, batch), ix in groups.groupby(['target', 'batch']).indices.items():
        n = groups.cells.to_numpy()[ix].sum()
        if n >= (10 if tf == 'control' else 2):
            grouped.setdefault(tf, {})[str(batch)] = (n, 1e6 * counts[ix].sum(0) / totals[ix].sum())
    old, pooled, sizes = {}, {}, []
    for tf, n in groups.groupby('target').cells.sum().items():
        if tf not in panel['target_tfs'] or n < 20:
            continue
        common = sorted(set(grouped.get(tf, {})) & set(grouped['control']))
        if not common:
            continue
        weights, treat = zip(*(grouped[tf][b] for b in common))
        sizes.extend((grouped[tf][b][0], grouped['control'][b][0]) for b in common)
        controls = [grouped['control'][b][1] for b in common]
        old[tf] = np.average(np.log2(1 + np.array(treat)) - np.log2(1 + np.array(controls)), axis=0, weights=weights)
        pooled[tf] = np.log2(1 + np.average(treat, axis=0, weights=weights)) - np.log2(1 + np.average(controls, axis=0, weights=weights))
    assert list(old) == list(original.index)
    delta = np.max(np.abs(original.to_numpy() - np.stack(list(old.values()))))
    print('Contrasts', original.shape, 'max absolute difference', delta)
    print('Contributing perturbation–batch pairs', len(sizes), 'median treated, control', np.median(sizes,axis=0))
    assert delta < 1e-12
    return original, pd.DataFrame(np.stack(list(pooled.values())), index=original.index, columns=original.columns)


def read_sets(path, gene):
    regs = json.loads(path.read_text())
    return {t: np.array([gene[g] for g in gs if g != t and g in gene], dtype=int)
            for name, gs in regs.items() if name.endswith('_activator') for t in [name.removesuffix('_activator')]}


def measure(contrast, sets, sign, bootstrap=False, eligible=None):
    # OLS against binary membership via point-biserial correlation. Each row is one perturbation.
    targets = [t for t in contrast.index if t in sets and (eligible is None or t in eligible)]
    own = pd.Index(list(sets)).get_indexer(targets)
    y = contrast.loc[targets].to_numpy()
    n = y.shape[1]
    m = np.array([len(idx) for idx in sets.values()])
    sums = np.column_stack([y[:, idx].sum(1) for idx in sets.values()])
    centred = y - y.mean(1, keepdims=True)
    r = (sums - y.mean(1, keepdims=True) * m) / np.sqrt((centred**2).sum(1, keepdims=True) * (m * (1 - m/n)))
    scores = sign * r * np.sqrt((n-2)/(1-r*r))
    rows = np.arange(len(targets))
    pos = scores[rows, own]
    negatives = scores[np.arange(len(sets))[None, :] != own[:, None]].reshape(len(targets), -1)
    # Pairwise credit matrix, positive from row i versus all negatives in row j.
    diff = pos[:, None, None] - negatives[None, :, :]
    credit = ((diff > 0) + .5 * (diff == 0)).mean(2)
    if not bootstrap:
        return credit.mean()
    draws = np.random.default_rng(SEED).integers(len(targets), size=(2000, len(targets)))
    auc = credit[draws[:, :, None], draws[:, None, :]].mean((1,2))
    lo, hi = np.quantile(auc, [.025, .975])
    ranks = 1 + (1 - np.diag(credit)) * (len(sets)-1)
    stats = dict(regulons=len(sets), covered=len(targets), auroc=credit.mean(), auroc_low=lo, auroc_high=hi,
                 median_percentile=1-np.median(np.diag(credit)), top10_share=np.mean(ranks <= 10 + 1e-10),
                 within_perturbation_auroc=np.trace(credit)/len(targets))
    detail = pd.DataFrame(dict(tf=targets, rank=ranks.round(1), regulons=len(sets), t_stat=sign*pos,
                               targets_mean_log_change=sums[rows, own]/m[own], panel_mean_log_change=y.mean(1)))
    return stats, detail


def control_sets(sets, genes, rng, matched):
    result = {}
    for tf, idx in sets.items():
        exclude = genes.get(tf) if matched else None
        k = len(idx) if matched else max(5, len(idx))
        draw = rng.choice(len(genes) - int(exclude is not None), size=k, replace=False)
        if exclude is not None:
            draw += (draw >= exclude)
        result[tf] = draw
    return result


def audit(root, study, sign):
    data, archived, networks = files(root, study)
    contrasts = read_contrasts(data, archived)
    old = contrasts[0]
    genes = {g: i for i,g in enumerate(old.columns)}
    saved = pd.read_csv(archived / 'regulon-response.csv')
    assert len(saved) == len(networks)
    original_rng, matched_rng = (np.random.default_rng(SEED) for _ in range(2))
    summary, details = [], []
    rosters = [read_sets(path, genes) for _,path in networks]
    shared = set(old.index).intersection(*({tf for tf,idx in x.items() if len(idx)>=5} for x in rosters))
    print('Shared TFs', sorted(shared))
    for (seed, path), all_sets, ref in zip(networks, rosters, saved.itertuples()):
        scored = {t:g for t,g in all_sets.items() if len(g) >= 5}
        label = dict(screen=study, method=ref.method, seed=seed or 'none')
        original_control, matched = [], []
        for _ in range(20):
            simulated = control_sets(all_sets, genes, original_rng, False)
            original_control.append(measure(old, simulated, sign))
            simulated = control_sets(scored, genes, matched_rng, True)
            matched.append([measure(c, simulated, sign) for c in contrasts])
        for i, c in enumerate(contrasts):
            stats, detail = measure(c, scored, sign, True)
            cfg = dict(**label, aggregation=['log_first','pool_first'][i])
            if i == 0:
                checks = {k: abs(v-getattr(ref,k)) for k,v in dict(**stats, random_auroc_mean=np.mean(original_control),
                          eligible_perturbed_TFs=len(old)).items() if hasattr(ref,k)}
                print(study, ref.method, seed, 'max delta', max(checks.values()), 'dropped',len(all_sets)-len(scored), 'extra perturbed',len((set(all_sets)-set(scored)) & set(old.index)))
                if max(checks.values()) >= 1e-12:
                    raise ValueError(checks)
            summary.append(dict(**cfg, eligible=len(old), **stats, matched_null=np.mean(matched,axis=0)[i],
                                archived_null_reproduced=np.mean(original_control) if not i else np.nan,
                                archived_null_regulons=len(all_sets), archived_null_covered=len(set(old.index)&set(all_sets)),
                                shared_covered=len(shared), shared_auroc=measure(c, scored, sign, eligible=shared) if shared else np.nan))
            details.append(detail.assign(**cfg))
    return pd.DataFrame(summary), pd.concat(details)


def main():
    parser = argparse.ArgumentParser(description=__doc__)
    parser.add_argument('archive_root', type=Path)
    parser.add_argument('output', type=Path)
    args = parser.parse_args()
    scores, tf = zip(*(audit(args.archive_root, study, sign) for study, sign in [('norman',1),('replogle',-1)]))
    table = pd.concat(scores)
    args.output.mkdir(parents=True,exist_ok=True)
    table.to_csv(args.output/'networks.csv', index=False)
    pd.concat(tf).to_csv(args.output/'perturbations.csv',index=False)
    means = table.groupby(['screen','method','aggregation'],sort=False)[['auroc','matched_null','archived_null_reproduced','within_perturbation_auroc','shared_covered','shared_auroc']].mean()
    means.to_csv(args.output/'means.csv')
    print(means.round(5).to_string())


if __name__ == '__main__':
    main()
```
