## Supplementary Code and Results for "RustScenic accelerates atlas-scale SCENIC and shows how a scikit-learn update silently truncates GRNBoost2 training": shared_names.py

```
"""Sensitivity to the five-gene threshold. Keep names present in all three sets."""
import csv
import json
from pathlib import Path
from statistics import mean
import sys

folder = Path(sys.argv[1])
rows=[]
for seed in (777,778,779):
    base=json.loads((folder/f'genes-{seed}.json').read_text())
    raw,rust=base['pyscenic'],base['rustscenic']
    fixed=json.loads((folder/f'aligned-{seed}.json').read_text())
    common=sorted(set.intersection(*map(set,(raw,rust,fixed))))
    def overlap(name, result):
        a,b=set(result[name]),set(rust[name])
        return len(a&b)/len(a|b)
    detail=[dict(seed=seed,name=k,released=overlap(k,raw),realigned=overlap(k,fixed)) for k in common]
    print(seed,len(common),*(round(mean(r[col] for r in detail),4) for col in ('released','realigned')))
    rows.extend(detail)
with (folder/'common-names.csv').open('w',newline='') as stream:
    w=csv.DictWriter(stream,fieldnames=list(rows[0]))
    w.writeheader()
    w.writerows(rows)
```
