## Supplementary Code and Results for "RustScenic accelerates atlas-scale SCENIC and shows how a scikit-learn update silently truncates GRNBoost2 training": target_weighting.py

```
"""Test how per-target tree counts affect top-50 overlaps on 100,000 cells.

Load complete 3,000-gene networks from the two December returns. Dividing each
edge by its target's tree count changes the ranking only, without refitting.
"""
import argparse
import json
from itertools import combinations, product
from pathlib import Path

import numpy as np
import pandas as pd

SEEDS = (777, 778, 779)
TOOLS = ('rustscenic', 'pyscenic')


def check(condition, context):
    if not condition:
        raise ValueError(f'Inconsistent or incomplete network: {context}')


def read_network(path, tool, seed, fixed):
    run = json.loads((path / 'result.json').read_text())
    fit = run['fit']
    check(run['status'] == 'complete' and run['tool'] == tool and run['seed'] == seed, path)
    check(run['cells'] == 100000 and run['genes'] == fit['target_count'] == 3000
          and run['tfs'] == 256 and run.get('fixed250', False) == fixed, path)
    edges = pd.read_parquet(path / 'network.parquet', columns=['TF', 'target', 'importance'])
    check(len(edges) == run['edges'] and not edges.isna().any().any()
          and not edges.duplicated(['TF', 'target']).any(), path)
    weights = edges.importance.astype('float64')
    check(np.isfinite(weights).all() and (weights >= 0).all(), path)

    # Normalised importances for one target sum to one before multiplication
    # by its tree count. Allow for rounding in the stored edge weights.
    total = weights.groupby(edges.target).sum()
    count = total.round()
    error = (total - count).abs().max()
    check(len(count) == 3000 and count.min() > 0 and error < 0.001, (path, 'tree sums'))
    for key in ('min', 'max', 'mean', 'median'):
        check(np.isclose(count.agg(key), fit['fitted_trees_' + key], rtol=0, atol=1e-10),
              (path, key))
    if fixed:
        check(count.eq(250).all(), (path, 'fixed budget'))
    edges['per_tree'] = weights / edges.target.map(count)
    return edges, error


def top50(edges, column):
    scores = edges[['TF', 'target']].assign(score=edges[column].astype('float32'))
    scores = scores[(scores.score > 0) & (scores.TF != scores.target)]
    ranked = scores.sort_values(['TF', 'score', 'target'], ascending=[True, False, True])
    groups = ranked.groupby('TF', sort=False)
    sizes = groups.size()
    check(len(sizes) == 256 and sizes.min() >= 50, (column, 'incomplete top 50'))
    return {tf: set(group.target.iloc[:50]) for tf, group in groups}, int((sizes < 500).sum())


def overlap(pairs):
    return np.mean([len(a[tf] & b[tf]) / len(a[tf] | b[tf])
                    for a, b in pairs for tf in a])


def analyse(root, family):
    networks = {column: {t: [] for t in TOOLS} for column in ('importance', 'per_tree')}
    errors, short_lists = [], []
    for tool, seed in product(TOOLS, SEEDS):
        path = root / family / f'n100000-seed{seed}' / tool
        edges, error = read_network(path, tool, seed, family == 'fixed250')
        errors.append(error)
        for column, runs in networks.items():
            targets, short = top50(edges, column)
            runs[tool].append(targets)
            short_lists.append(short)
            check(targets.keys() == networks['importance']['rustscenic'][0].keys(), (path, 'TF set'))
    for column, runs in networks.items():
        rust, py = runs['rustscenic'], runs['pyscenic']
        within_py = overlap(combinations(py, 2))
        within_rust = overlap(combinations(rust, 2))
        between = overlap(product(rust, py))
        yield dict(networks=family, weighting=column, k=50, TFs=256,
                   within_pyscenic=within_py, within_rustscenic=within_rust,
                   between=between, fidelity=between / within_py,
                   max_tree_sum_error=max(errors), min_lists_below_500=min(short_lists),
                   max_lists_below_500=max(short_lists))


def main():
    parser = argparse.ArgumentParser(description=__doc__)
    parser.add_argument('dec7_extracted', type=Path)
    parser.add_argument('dec17_extracted', type=Path)
    parser.add_argument('output_dir', type=Path)
    args = parser.parse_args()
    rows = [*analyse(args.dec7_extracted, 'samenode'), *analyse(args.dec17_extracted, 'fixed250')]
    args.output_dir.mkdir(exist_ok=True, parents=True)
    pd.DataFrame(rows).to_csv(args.output_dir / 'target-weighting.csv', index=False)


if __name__ == '__main__':
    main()
```
