## Supplementary Code and Results for "RustScenic accelerates atlas-scale SCENIC and shows how a scikit-learn update silently truncates GRNBoost2 training": workflow_agreement.py

```
"""Compare the saved regulons and activity scores of each workflow at 100,000 cells.

Run after minerva_results.py validates both workflow families. Use the extracted
17 December and 7 December returns, then the output directory. Each workflow used
its own pruning and scoring settings and saved the same 10,000 cells (sample seed
20261028). The pairwise summaries follow S4, which instead uses common processing.
"""
import argparse
from itertools import combinations, product
import json
from pathlib import Path

import numpy as np
import pandas as pd


SEEDS = (777, 778, 779)


def load(root, family, seed, tool):
    path = root / family / f'n100000-seed{seed}' / tool
    run = json.loads((path / 'result.json').read_text())
    expected = dict(status='complete', cells=100000, genes=3000 if family == 'fixed250' else 9612,
                    seed=seed, tool=tool)
    if any(run[key] != value for key, value in expected.items()) or run.get('fixed250', False) != (family == 'fixed250'):
        raise ValueError(f'Unexpected workflow result in {path}')
    regs = json.loads((path / 'regulons.json').read_text())
    activity = pd.read_parquet(path / 'sampled-activity.parquet')
    if (not regs or len(regs) != run['regulons'] or not all(regs.values())
            or activity.shape != (10000, len(regs)) or set(activity) != set(regs)
            or not activity.index.is_unique or not np.isfinite(activity.to_numpy()).all()):
        raise ValueError(f'Invalid regulons or activity in {path}')
    return {name: set(targets) for name, targets in regs.items()}, activity


def compare(left, right):
    a, x = left
    b, y = right
    names = sorted(a.keys() & b.keys())
    if not names or not x.index.equals(y.index):
        raise ValueError('No shared regulons or mismatched sampled cells')
    targets = [len(a[k] & b[k]) / len(a[k] | b[k]) for k in names]
    correlations = x[names].astype(float).corrwith(y[names].astype(float))
    if not correlations.notna().any():
        raise ValueError('No shared regulons with variable activity in both runs')
    return dict(regulon_name_jaccard=len(names) / len(a.keys() | b.keys()),
                target_jaccard_shared=np.mean(targets),
                activity_correlation_median=correlations.median(),
                shared_regulons=len(names), identical_targets=targets.count(1.0))


def summarise(returned, previous, family):
    def run(seed, tool):
        root = previous if family == 'fullpanel' and seed < 779 else returned
        return load(root, family, seed, tool)

    py = [run(s, 'pyscenic') for s in SEEDS]
    rust = [run(s, 'rustscenic') for s in SEEDS]
    for comparison, pairs in [('within pySCENIC', combinations(py, 2)),
                              ('within RustScenic', combinations(rust, 2)),
                              ('RustScenic vs pySCENIC', product(rust, py))]:
        values = pd.DataFrame([compare(a, b) for a, b in pairs])
        # All metrics, including counts, are unweighted means of per-pair statistics.
        yield dict(networks=family, comparison=comparison, seed_pairs=len(values), **values.mean().to_dict())


if __name__ == '__main__':
    parser = argparse.ArgumentParser(description=__doc__)
    for arg in ('returned', 'previous', 'out'):
        parser.add_argument(arg, type=Path)
    args = parser.parse_args()
    rows = [r for family in ('fixed250', 'fullpanel') for r in summarise(args.returned, args.previous, family)]
    args.out.mkdir(exist_ok=True, parents=True)
    pd.DataFrame(rows).to_csv(args.out / 'workflow-agreement.csv', index=False)
```
