## Supplementary Code and Results for "RustScenic accelerates atlas-scale SCENIC and shows how a scikit-learn update silently truncates GRNBoost2 training": worker.py

```
"""Paired GRN, fixed-budget workflow or full-panel replication. See START-HERE.txt."""
import argparse
import importlib.metadata
import io
import json
import os
import re
import socket
import sys
import time
from pathlib import Path

import numpy as np
import pandas as pd
import anndata as ad

from common import digest, read_json, write_json
from data_io import load_matrix

HERE = Path(__file__).resolve().parent


def installed(pkg):
    try:
        return importlib.metadata.version(pkg)
    except importlib.metadata.PackageNotFoundError:
        return None


class Phases:
    """Stage times, and the current stage in phase.json for the memory monitor."""

    def __init__(self, out):
        self.out, self.stages, self.current, self.started = out, {}, None, None

    def enter(self, name):
        now = time.perf_counter()
        if self.current is not None:
            self.stages[self.current] = self.stages.get(self.current, 0.0) + now - self.started
        self.current, self.started = name, now
        write_json(self.out / 'phase.json', {'phase': name})
        print('STAGE', name, flush=True)

    def run(self, name, fn):
        self.enter(name)
        result = fn()
        self.enter('between_stages')
        return result

    def close(self):
        self.enter('output')


class StageEcho(io.TextIOBase):
    """Passes pipeline.run's log through and turns its '[k/8] stage' lines into phases."""
    PATTERN = re.compile(r'^\[(\d)/8\]\s+([A-Za-z]+)')
    NAMES = {'1': 'load', '2': 'preproc', '3': 'topics', '4': 'grn', '5': 'regulons', '6': 'cistarget',
             '7': 'enhancer', '8': 'aucell'}

    def __init__(self, stream, phases):
        self.stream, self.phases, self.buffer = stream, phases, ''

    def write(self, text):
        self.stream.write(text)
        self.buffer += text
        while '\n' in self.buffer:
            line, self.buffer = self.buffer.split('\n', 1)
            match = self.PATTERN.match(line.strip())
            if match:
                self.phases.enter('pipeline_' + self.NAMES.get(match[1], match[2].lower()) + '_' + match[1])
        return len(text)

    def flush(self):
        self.stream.flush()


def rustscenic_arm(rna, tfs, db, annotations, seed, out, phases, fixed):
    import rustscenic
    import rustscenic.pipeline
    echo = StageEcho(sys.stdout, phases)
    previous, sys.stdout = sys.stdout, echo
    try:
        options = (dict(grn_n_estimators=250, grn_early_stop_window=0, cistarget_nes_threshold=3.)
                   if fixed else dict(grn_n_estimators=5000))
        result = rustscenic.pipeline.run(rna, out / 'pipeline', tfs=tfs, motif_rankings=str(db),
                                         motif_annotations=str(annotations), seed=seed, **options,
                                         verbose=True)
    finally:
        sys.stdout = previous
    phases.enter('between_stages')
    folder = out / 'pipeline'
    grn = pd.read_parquet(folder / 'grn.parquet')
    regulons = json.loads((folder / 'regulons.json').read_text())
    manifest = read_json(folder / 'manifest.json') if (folder / 'manifest.json').exists() else {}
    fit = {}
    for key in ('grn_fit', 'grn'):
        if isinstance(manifest.get(key), dict):
            fit = manifest[key]
            break
    if fixed and not result.n_pruned_regulons:
        raise ValueError('No motif-supported regulons, refusing candidate fallback')
    activity = pd.read_parquet(folder / 'aucell.parquet') if (folder / 'aucell.parquet').exists() else None
    return {'grn': grn, 'regulons': regulons, 'activity': activity, 'fit': fit,
            'pipeline_elapsed': getattr(result, 'elapsed', None), 'pipeline_memory': getattr(result, 'memory', None),
            'rustscenic_version': rustscenic.__version__}


def canonical_name(name):
    name = str(name)
    if name.endswith('(+)'):
        return name[:-3] + '_activator'
    if name.endswith('(-)'):
        return name[:-3] + '_repressor'
    return name


GRN_SETTINGS = {'n_estimators': 5000, 'learning_rate': 0.01, 'max_features': 0.1, 'subsample': 0.9, 'max_depth': 3,
                'early_stop_window': 25}  # arboreto's GRNBoost2 defaults (SGBM_KWARGS, early stop window 25)


def pyscenic_arm(rna, tfs, db, annotations, seed, threads, phases, fixed):
    from grn_reference import infer_multiprocessing
    from pyscenic.utils import modules_from_adjacencies
    from pyscenic.prune import prune2df
    from pyscenic.transform import df2regulons
    from pyscenic.aucell import aucell
    from ctxcore.genesig import GeneSignature
    from ctxcore.rnkdb import FeatherRankingDatabase
    from process_guard import guard_aucell_workers
    # Arboreto always installs its monitor at subsample 0.9. Its first check
    # occurs at window_length trees, so 251 cannot truncate 250 trees.
    settings = dict(GRN_SETTINGS, n_estimators=250, early_stop_window=251) if fixed else GRN_SETTINGS
    links, _, fit, conversion_s, execution_s = phases.run('grn', lambda: infer_multiprocessing(
        rna.X, rna.var_names.tolist(), tfs, settings, seed, threads))
    fit.update(conversion_s=conversion_s, execution_s=execution_s)
    expr = phases.run('dense_expression', rna.to_df)
    modules = phases.run('modules', lambda: list(modules_from_adjacencies(links, expr, thresholds=(), top_n_targets=(50,),
        top_n_regulators=(), min_genes=10, keep_only_activating=False, rho_dichotomize=True, rho_threshold=.03,
        rho_mask_dropouts=False)))
    database = FeatherRankingDatabase(str(db), name='mm10-v10-genes')
    enriched = phases.run('cistarget', lambda: prune2df([database], modules, str(annotations), rank_threshold=1500,
        auc_threshold=.05, nes_threshold=3., weighted_recovery=False, client_or_address='custom_multiprocessing',
        num_workers=threads, filter_for_annotation=True))
    refs = df2regulons(enriched) if not enriched.empty else []
    regulons = {canonical_name(r.name): sorted(r.genes) for r in refs if len(r.genes) >= 5}
    guard_aucell_workers()
    signatures = [GeneSignature(name, genes) for name, genes in regulons.items()]
    activity = phases.run('aucell', lambda: aucell(expr, signatures, auc_threshold=.05, noweights=True, normalize=False,
                                                   seed=seed, num_workers=threads)) if signatures else None
    return {'grn': links, 'regulons': regulons, 'activity': activity, 'fit': fit, 'n_modules': len(modules)}


def save_activity(out, frame, cells):
    if frame is None or frame.empty:
        write_json(out / 'activity-summary.json', [])
        return
    frame = frame.reindex(index=cells)
    values = frame.to_numpy(dtype=np.float32)
    if not np.isfinite(values).all():
        raise ValueError('Nonfinite activity')
    sample = np.sort(np.random.default_rng(20261028).choice(len(frame), size=min(10000, len(frame)), replace=False))
    pd.DataFrame(values[sample], index=frame.index[sample], columns=[str(c) for c in frame.columns]).to_parquet(
        out / 'sampled-activity.parquet')
    write_json(out / 'activity-summary.json', [{'signature': str(c), 'mean': float(values[:, j].mean()),
                                                'std': float(values[:, j].std()), 'nonzero_cells': int(np.count_nonzero(values[:, j]))}
                                               for j, c in enumerate(frame.columns)])


def main():
    p = argparse.ArgumentParser()
    p.add_argument('--tool', choices=['rustscenic', 'pyscenic'], required=True)
    p.add_argument('--inputs', type=Path, required=True, help='folder with rna.h5, tfs.txt and input.json')
    p.add_argument('--cells', type=int, required=True)
    p.add_argument('--seed', type=int, required=True)
    p.add_argument('--db', type=Path, required=True, help='public cisTarget gene ranking database (.feather)')
    p.add_argument('--annotations', type=Path, required=True)
    p.add_argument('--threads', type=int, default=16)
    p.add_argument('--out', type=Path, required=True)
    p.add_argument('--fixed250', action='store_true')
    p.add_argument('--tf-count', type=int, choices=[256, 913])
    p.add_argument('--density', choices=['native', 'thin'])
    a = p.parse_args()
    if bool(a.tf_count) != bool(a.density) or (a.tf_count and a.fixed250):
        p.error('Invalid benchmark design')
    a.out.mkdir(parents=True, exist_ok=True)
    phases = Phases(a.out)
    began = time.perf_counter()
    x, genes, cells = phases.run('rna_load', lambda: load_matrix(a.inputs / 'rna.h5', a.cells))
    rna = ad.AnnData(x, obs=pd.DataFrame(index=cells), var=pd.DataFrame(index=genes))
    tfs = (a.inputs / 'tfs.txt').read_text().split()
    if a.tf_count:
        if len(tfs) != 913 or len(genes) != 9612:
            raise ValueError('Expected full-panel inputs')
        if a.tf_count == 256:
            selected = np.sort(np.random.default_rng(20261216).choice(len(tfs), 256, replace=False))
            tfs = [tfs[i] for i in selected]
        if a.density == 'thin':
            x = x.copy()
            # Same thinned matrix for both implementations, TF sets and all fit seeds.
            rng = np.random.default_rng(20261217)
            x.data[rng.random(x.nnz, dtype=np.float32) >= .2] = 0
            x.eliminate_zeros()
            rna.X = x
        if a.tool == 'rustscenic':
            import rustscenic.grn
            network = phases.run('grn', lambda: rustscenic.grn.infer(
                rna, tf_names=tfs, n_estimators=5000, early_stop_window=25,
                early_stop_mode='arboreto', seed=a.seed, verbose=False))
            fit = network.attrs['grn_fit']
        else:
            from grn_reference import infer_multiprocessing
            network, _, fit, _, _ = phases.run('grn', lambda: infer_multiprocessing(
                x, genes, tfs, GRN_SETTINGS, a.seed, a.threads))
        result = dict(grn=network, fit=fit, regulons={}, activity=None)
    elif a.tool == 'rustscenic':
        result = rustscenic_arm(rna, tfs, a.db, a.annotations, a.seed, a.out, phases, a.fixed250)
    else:
        result = pyscenic_arm(rna, tfs, a.db, a.annotations, a.seed, a.threads, phases, a.fixed250)
    analysis_s = time.perf_counter() - began
    phases.close()
    grn = result['grn']
    if grn.empty or not np.isfinite(grn['importance']).all():
        raise ValueError('Empty or nonfinite network')
    fit = result['fit']
    if fit['target_count'] != len(genes):
        raise ValueError('Incomplete targets')
    if a.fixed250 and (fit['fitted_trees_min'] != 250 or fit['fitted_trees_max'] != 250
                       or not result['regulons'] or result['activity'] is None):
        raise ValueError('Incomplete fixed budget or missing regulon activity')
    grn.attrs.clear()
    grn.to_parquet(a.out / 'network.parquet')
    write_json(a.out / 'regulons.json', {str(k): sorted(map(str, v)) for k, v in result['regulons'].items()})
    save_activity(a.out, result['activity'], cells)
    record = {'status': 'complete', 'tool': a.tool, 'cells': len(cells), 'genes': len(genes), 'tfs': len(tfs),
              'seed': a.seed, 'threads': a.threads, 'host': socket.gethostname(), 'job_id': os.environ.get('LSB_JOBID', ''),
              'analysis_s': analysis_s, 'stages_s': phases.stages, 'fit': result['fit'], 'regulons': len(result['regulons']),
              'edges': int(len(grn)), 'n_modules': result.get('n_modules'),
              'pipeline_elapsed': result.get('pipeline_elapsed'), 'pipeline_memory_gb': result.get('pipeline_memory'),
              'input_manifest': read_json(a.inputs / 'input.json'), 'database_sha256': digest(a.db),
              'versions': {k: installed(k) for k in ('rustscenic', 'pyscenic', 'arboreto', 'ctxcore', 'scikit-learn', 'numpy',
                                                     'pandas', 'scipy', 'anndata', 'dask', 'distributed')}}
    import hashlib
    h = hashlib.sha256()
    for array in (x.indptr, x.indices, x.data):
        h.update(array.tobytes())
    record.update(fixed250=a.fixed250, density_arm=a.density, density=x.nnz/np.prod(x.shape),
                  csr_sha256=h.hexdigest(), tfs_sha256=hashlib.sha256(repr(tfs).encode()).hexdigest())
    write_json(a.out / 'result.json', json.loads(json.dumps(record, default=lambda v: v.item() if hasattr(v, 'item') else str(v))))
    print(json.dumps({k: record[k] for k in ('tool', 'cells', 'analysis_s', 'regulons', 'edges')}), flush=True)


if __name__ == '__main__':
    main()
```
