## Supplementary Code and Results for "RustScenic accelerates atlas-scale SCENIC and shows how a scikit-learn update silently truncates GRNBoost2 training": README.md

# December follow-up analyses

Use Python 3.11 and the paired benchmark environment (see results/identical/versions.json). Use the published RustScenic 0.7.0 wheel for the manuscript. The local development checkout has different defaults. The scripts resolve the December package helpers at rustscenic/docs/paper/exact-rerun/package relative to the workspace root. Evidence is pinned to [31d3e318](https://github.com/Ekin-Kahraman/rustscenic/tree/31d3e318f6f713e71780f611c5fc1de10bc6691b/docs/paper).

## What can be reproduced

The [Zenodo dataset](https://doi.org/10.5281/zenodo.25430231) contains the December mouse brain networks, performance records, regulons and sampled activities. The public check below reproduces the numerical comparisons from those files. Checks of original archive digests, real scheduler identifiers and input matrices require the original returns and prepared inputs, which are outside the public deposit. The included atlas gene panel and two December input manifests document the required inputs. The file `inputs/atlas-panel.json` can be used with the original atlas preparation code. Regenerating matrices does not guarantee byte-identical HDF5 files.

Run the commands from the extraction root. Keep the supplied `results/` as reference data. Use a new output folder in the same shell for the checks below. In a freshly extracted ZIP, first verify the checksum manifest.

```sh
shasum -a 256 -c SHA256SUMS
NEW=$(mktemp -d)
```

## Public benchmark check

Extract RustScenic-atlas-outputs.zip into an empty directory. Set ATLAS to the folder containing Dec07, Dec17 and SHA256SUMS. Use the versions in analysis/HEADLINES.md. From this supplementary code directory run the following command.

    python analysis/check_public.py "$ATLAS"

This verifies the public file hashes, checks the initial performance, fidelity and budget tables and recomputes the 13 follow-up CSVs and the target-weighting comparison. The identifiers in the public data preserve pairings. The public check cannot independently validate the original cluster identifiers or matrix hashes.

## Original run checks and figures

Follow [the verification instructions](analysis/HEADLINES.md) from the root of the supplementary archive to recalculate the numbers in Tables 1 and 3 and Figure 2A/B from the two December returns. The 250-tree series in Table 1 uses RustScenic only. Table 3 includes the separate paired 250-tree comparison in S14 and the three-seed full panel in S16.

To redraw all five figures from the bundled summaries, run the following command with Python 3.13.9, NumPy 2.3.5, pandas 2.3.3 and Matplotlib 3.10.8 in a separate plotting environment. Those versions reproduced the manuscript PNGs pixel for pixel on macOS. In manuscript order, the figure filenames begin with 06, 04, 05, 03 and 07 in `rustscenic/docs/paper/figures`. Figure 4 uses the earlier experimental reference analysis reported in Supplementary Tables S7 and S8.

```sh
python rustscenic/docs/paper/exact-rerun/scripts/make_figures.py
```

The workbook maps `same-node-runs.csv`, `fidelity-by-k.csv`, `regulon-agreement.csv`, `tree-budgets.csv`, `regulon-response.csv` and `lineage-correlation.csv` to S2, S3, S4, S6, S10 and S11 respectively. This mapping supersedes the numbering in the archived repository README.

## Matched inputs

Run from the workspace root with INPUTS pointing to the extracted 6 December inputs and DECEMBER to the extracted 7 December results. Each contains the dataset folders directly.

```sh
python analysis/identical_inputs.py "$INPUTS" "$DECEMBER" "$NEW/identical"
python analysis/motif_alignment.py "$INPUTS" "$DECEMBER" "$NEW/identical"
python analysis/shared_names.py "$NEW/identical"
python analysis/compare_tables.py identical "$NEW/identical"
```

The first script applies both tools to each signed module set and then scores the pySCENIC regulons in both. Correlation and sign come from the entire 100,000-cell run. Sampling applies only to scoring. The second script compares each reported motif's returned rank vector with a direct lookup, then recomputes recovery curves in reported motif order. It asserts that the original full rankings and panel projection agree, and that the released analysis reproduces the saved targets. The two diagnostic modes use the same motif IDs and NES. Mismatch is the count in the released implementation, before reindexing. A gene counts once per signed regulon and seed. Original outputs stay intact.

## BEELINE

```sh
python analysis/beeline_ratios.py "$NOVEMBER_INPUTS/beeline-dev" "$BIOLOGY/runs" "$NOVEMBER_RESULTS/beeline/runs/beeline-dev" "$FIG5" "$NEW/beeline"
python analysis/compare_tables.py beeline "$NEW/beeline"
```

Use the 29 November inputs, 12 November biology runs (including beeline-sklearn122), the extracted 30 November return and the [Figure 5 source CSV](https://static-content.springer.com/esm/art%3A10.1038%2Fs41592-019-0690-6/MediaObjects/41592_2019_690_MOESM14_ESM.csv) from [Pratapa et al.](https://doi.org/10.1038/s41592-019-0690-6). The CSV SHA-256 is 1f6a38649aa1fc1d90522e3d09f85f7e5714cc80c585ef679ed7603d7a1c7b70. AUPRC ratios were transcribed at the precision of Supplementary Figure 9, GRNB, TFs plus 1,000 genes, with the shaded cell preserved as <1. Values in S13 represent seed-level measurements from archived unpruned fits. S7 reports average precision from the earlier workflow analysis. Compare like metrics only. These panels differ from the published panels.

## Returned Minerva results

Use RETURNED for the extracted 17 December results, DECEMBER for the extracted 7 December results and INPUTS for the extracted 6 December inputs. The [verification guide](analysis/HEADLINES.md) describes the two complete checks. Use the empty working directory created above. Output files omit machine and job identifiers.

```sh
python analysis/minerva_results.py "$RETURNED" fixed250 "$NEW" --inputs "$INPUTS"
python analysis/minerva_results.py "$RETURNED" factorial "$NEW" --inputs "$INPUTS"
python analysis/minerva_results.py "$RETURNED" fullpanel "$NEW" --previous "$DECEMBER" --inputs "$INPUTS"
python analysis/workflow_agreement.py "$RETURNED" "$DECEMBER" "$NEW"
```

The first and third commands calculate workflow and GRN paired ratios, peak memory savings and top-k fidelity. The analyser checks scheduler status, paired job identifiers, node, start order, input identity and the fitted tree counts. It writes per-run, per-pair and three-seed summary tables. If a pair lacks complete memory samples the corresponding three-seed memory estimate stays blank. The 300-cell tests cannot be used here. The factorial measures changes in the pySCENIC-to-RustScenic GRN time ratio within seed, holding TF count or density fixed. Its interaction is the high-to-low TF ratio at native density divided by that at thinned density. Check individual tool times and fitted tree counts as well as ratios. Job order, hardware and thinning-induced changes in expression constrain causal interpretations. A missing PSS sample is not zero. The original full-panel records predate the extra CSR and TF digests, so their matching uses the source manifest, database, node and job metadata.

The workflow agreement script compares signed regulons from each tool’s own output. For every pair of runs it matches signed regulons, averages target Jaccard indices and calculates the median Pearson correlation across shared regulons with variable activity in the same 10,000 sampled cells. It then averages over three within-tool or nine between-tool pairs. These summaries are distinct from the common processing used in S4 and the matched inputs used in S12.

## Sensitivity checks

Use the same extracted DECEMBER and RETURNED folders. For response scoring, ARCHIVE_ROOT must contain the unpacked directories specified by `files()` in `analysis/response_sensitivity.py`. These include the 11 and 12 November grouped counts, the frozen networks from November and the two December contrast matrices and correlation gene sets. Each archived contrast directory requires its corresponding `regulon-response.csv`. The two files named `regulon-response-*-k562.csv` under `rustscenic/docs/paper/exact-rerun/data/` are identical copies for the respective screens.

```sh
python analysis/target_weighting.py "$DECEMBER" "$RETURNED" "$NEW/sensitivity"
python analysis/response_sensitivity.py "$ARCHIVE_ROOT" "$NEW/sensitivity"
python analysis/compare_tables.py sensitivity "$NEW/sensitivity"
shasum -a 256 -c SHA256SUMS
```

The first script reranks saved edges on the 3,000-gene panel after dividing by fitted tree counts. Short-training fidelity changes from 0.940 to 0.928. Fixed-budget fidelity remains 0.968. The second script checks the original contrasts, AUROCs and intervals and varies aggregation order. S17 and Figure 5 use `networks.csv`. The script also writes summary means and per-TF ranks. The two versions of each analysis reuse the same networks. These post hoc checks do not require fitting a model.

## Scope of the archive

The scripts and summaries here are sufficient to redraw all five figures, including the per-seed reference scores and the matched aggregation comparisons. Raw outputs, expression data, the cisTarget database and published reference datasets are separate. Use a fresh extraction when checking regenerated tables. The original 7 December workflow CSVs in this archive omit the host column. This does not affect the timing, memory or fidelity calculations.

The Minerva source excerpts document the exact worker settings, monitoring and run order. For network inference the staged worker imports the two IO modules from the budget directory. The scheduler is included for inspection only. The reproduction checks need no cluster access and do not launch any new fits. The scheduler package, environment binaries, user-specific paths, logs and any authentication material are excluded.
