## Supplementary Code and Results for "RustScenic accelerates atlas-scale SCENIC and shows how a scikit-learn update silently truncates GRNBoost2 training": make_figures.py

```
"""Figures 1 to 5 of the manuscript (December 2026).

Figure 1  stopping rules: what each rule compares (schematic), and seed-to-seed overlap against relative cost
Figure 2  agreement with pySCENIC: fidelity ratio by cell number (TF-bootstrap 95% intervals), by k, and agreement of
          regulons and per-cell activity, between tools against within pySCENIC
Figure 3  same-node time and peak memory, whole workflow and GRN stage, current rule and fixed 250 trees
Figure 4  link recovery using archived per-seed fits, with the absolute Pearson baseline
Figure 5  regulon-level biology: does the perturbed TF's regulon respond, and held-out-donor lineage AUROC
"""
from pathlib import Path
import numpy as np
import pandas as pd
import matplotlib
matplotlib.use('Agg')
import matplotlib.pyplot as plt
import matplotlib.patheffects as pe
from matplotlib.lines import Line2D
from matplotlib.patches import FancyBboxPatch
from matplotlib.transforms import ScaledTranslation

HERE = Path(__file__).resolve().parent
DATA = HERE.parent / 'data'
FIG = HERE.parents[1] / 'figures'
ORANGE, GREY, BASE, LIGHT, BLUE, AXIS = '#d3580d', '#445160', '#808e9e', '#c3ccd5', '#2f6f9f', '#57616C'
plt.rcParams.update({'font.family': 'DejaVu Sans', 'font.size': 9, 'axes.spines.top': False, 'axes.spines.right': False,
                     'pdf.fonttype': 42, 'ps.fonttype': 42, 'svg.fonttype': 'path', 'svg.hashsalt': 'rustscenic',
                     'text.color': '#24292F', 'axes.labelcolor': '#24292F', 'xtick.color': '#24292F',
                     'ytick.color': '#24292F', 'axes.edgecolor': AXIS, 'axes.linewidth': .8, 'grid.color': '#D8DFE5',
                     'grid.linewidth': .8, 'axes.axisbelow': True})
SIZES = [20000, 100000, 500000, 1306127]
GREEN = '#007b66'


def save(fig, name, bbox="tight"):
    for ext in ('png', 'pdf', 'svg'):
        fig.savefig(FIG / f'{name}.{ext}', dpi=300, facecolor='white', bbox_inches=bbox,
                    metadata={'Date': None} if ext == 'svg' else ({'CreationDate': None} if ext == 'pdf' else None))
    # Matplotlib emits trailing spaces on SVG path lines.
    svg = FIG / f'{name}.svg'
    svg.write_text(''.join(line.rstrip() + '\n' for line in svg.read_text().splitlines()))
    plt.close(fig)


def label(ax, letter):
    ax.set_title(letter, loc='left', fontweight='bold', fontsize=11, pad=8)


def at_100k(ax, points):
    # Offset markers in display space only. Each underlying x value is 100,000 cells.
    return ax.transData + ScaledTranslation(points / 72, 0, ax.figure.dpi_scale_trans)


def figure2():
    fig, axes = plt.subplots(2, 2, figsize=(8.3, 6.25), constrained_layout=True)
    axes=axes.ravel()
    ax = axes[0]
    rows = [pd.read_csv(DATA / f'fidelity-samenode-{n}.csv').query('k == 50').assign(cells=n) for n in SIZES]
    t = pd.concat(rows)
    ax.errorbar(t.cells / 1000, t.fidelity, yerr=[t.fidelity - t.ci_low, t.ci_high - t.fidelity], color=ORANGE,
                marker='o', ms=5, lw=1.4, capsize=3, label='3,000 genes, current rule')
    fixed = pd.read_csv(DATA / 'fidelity-fixed250-100000-3seed.csv')
    full = pd.read_csv(DATA / 'fidelity-fullpanel-100000-3seed.csv')
    for table, name, colour, marker, dx in (
            (fixed, '3,000 genes, 250 trees', GREEN, '^', -10),
            (full, '9,612 genes, current rule', BLUE, 'D', 10)):
        p = table.query('k == 50').iloc[0]
        ax.errorbar([100], [p.fidelity], yerr=[[p.fidelity - p.ci_low], [p.ci_high - p.fidelity]], color=colour,
                    marker=marker, ms=5, capsize=3, ls='none', label=name, transform=at_100k(ax, dx))
    ax.axhline(1, color=BASE, lw=.8)
    ax.axhline(.9, color=BASE, lw=.8, ls='--')
    ax.set_xscale('log')
    ax.set_xticks([20, 100, 500, 1306])
    ax.set_xticklabels(['20', '100', '500', '1,306'])
    ax.set_ylim(.85, 1.02)
    ax.set_xlabel('Cells (thousands)')
    ax.set_ylabel('Fidelity ratio (top-50 targets)')
    ax.legend(frameon=False, fontsize=8, loc='lower right')
    label(ax, 'A')
    ax = axes[1]
    for d, name, style, colour, marker in (
            (pd.read_csv(DATA / 'fidelity-samenode-100000.csv'), '100,000 cells, current rule', '--', BLUE, 's'),
            (pd.read_csv(DATA / 'fidelity-samenode-1306127.csv'), '1,306,127 cells, current rule', '-', ORANGE, 'o'),
            (fixed, '100,000 cells, 250 trees', ':', GREEN, '^')):
        # At k=500 the current-rule estimates nearly coincide. Keep both markers visible.
        ax.plot(d.k, d.fidelity, color=colour, ls=style, marker=marker, ms=6.5 if marker == 's' else 4,
                mfc='white' if marker == 's' else colour, label=name)
        ax.fill_between(d.k, d.ci_low, d.ci_high, color=colour, alpha=.12, lw=0)
    ax.axhline(1, color=BASE, lw=.8)
    ax.axhline(.9, color=BASE, lw=.8, ls='--')
    ax.set_xscale('log')
    ax.set_xticks([10, 50, 100, 500])
    ax.set_xticklabels(['10', '50', '100', '500'])
    ax.set_ylim(.85, 1.02)
    ax.set_xlabel('Top targets per TF compared (k)')
    ax.set_ylabel('Fidelity ratio')
    ax.legend(frameon=False, fontsize=8, loc='lower right')
    label(ax, 'B')
    ax = axes[2]
    rows = []
    for n in SIZES:
        a = pd.read_csv(DATA / f'regulon-agreement-{n}.csv').set_index('comparison')
        rows.append({'cells': n, 'within': a.loc['within pySCENIC', 'activity_correlation_median'],
                     'between': a.loc['RustScenic vs pySCENIC', 'activity_correlation_median'],
                     'within_t': a.loc['within pySCENIC', 'target_jaccard_shared'],
                     'between_t': a.loc['RustScenic vs pySCENIC', 'target_jaccard_shared']})
    a = pd.DataFrame(rows)
    x = np.arange(len(a))
    ax.bar(x - .2, a.within, .38, color=GREY, label='pySCENIC vs pySCENIC')
    ax.bar(x + .2, a.between, .38, color=ORANGE, label='RustScenic vs pySCENIC')
    for ix,(letter,ylabel) in enumerate([('C','Median activity correlation'),('D','Mean target Jaccard index')],start=2):
        ax=axes[ix]
        if letter=='D':
            ax.bar(x - .2, a.within_t, .38, color=GREY)
            ax.bar(x + .2, a.between_t, .38, color=ORANGE)
        ax.set_xticks(x, ['20', '100', '500', '1,306'])
        ax.set_ylim(0, 1.03)
        ax.set_yticks([0, .2, .4, .6, .8, 1])
        ax.set_xlabel('Cells (thousands)')
        ax.set_ylabel(ylabel)
        ax.grid(axis='y', color='#E2E6E9')
        label(ax, letter)
        if letter=='D':
            ax.legend(*axes[2].get_legend_handles_labels(), frameon=False, fontsize=8, loc='upper left')
    save(fig, '04-fidelity-agreement')


def figure3():
    runs = pd.read_csv(DATA / 'samenode-runs.csv').query("family == 'samenode'")
    # The 17 December table includes the two earlier full-panel seeds plus seed 779.
    paired = pd.read_csv(DATA / 'paired-runs-17Dec.csv')
    paired['workflow_min'] = paired.wall_s / 60
    paired['peak_pss_gb'] = paired.peak_pss_mb / 1000
    paired['grn_min'] = paired.grn_s / 60
    paired['grn_peak_pss_gb'] = paired.grn_pss_mb / 1000
    fig, axes = plt.subplots(1, 4, figsize=(13, 3.4), constrained_layout=True)
    specs = [('workflow_min', 'Whole workflow (minutes)', 'A'), ('peak_pss_gb', 'Whole workflow peak memory (GB)', 'B'),
             ('grn_min', 'Network inference (minutes)', 'C'), ('grn_peak_pss_gb', 'Network inference peak memory (GB)', 'D')]
    for ax, (col, ylab, letter) in zip(axes, specs):
        for tool, color, marker in (('rustscenic', ORANGE, 'o'), ('pyscenic', GREY, 's')):
            s = runs[runs.tool == tool]
            med = s.groupby('cells')[col].median()
            ax.plot(med.index / 1000, med.values, color=color, marker=marker, ms=5, lw=1.4)
            ax.scatter(s.cells / 1000, s[col], color=color, s=10, alpha=.6, lw=0)
            for family, symbol, dx in (('fixed250', '^', -11), ('fullpanel', 'D', 11)):
                values = paired.loc[(paired.family == family) & (paired.tool == tool)].set_index('seed')[col]
                if sorted(values.index) != [777, 778, 779] or values.isna().any():
                    raise ValueError(f'Incomplete {family} {tool} measurements for {col}')
                offset = at_100k(ax, dx)
                ax.plot([100], [values.median()], color=color, marker=symbol, ms=6.5, mfc='white', mew=1.2,
                        ls='none', transform=offset)
                ax.plot([100] * 3, values, color=color, marker='o', ms=2.2, mew=0, alpha=.6, ls='none', transform=offset)
        ax.set_xscale('log')
        ax.set_yscale('log')
        ax.set_xticks([20, 100, 500, 1306])
        ax.set_xticklabels(['20', '100', '500', '1,306'])
        ax.set_xlabel('Cells (thousands)')
        ax.set_ylabel(ylab)
        label(ax, letter)
    fig.legend(handles=[Line2D([0], [0], color=ORANGE, marker='o', label='RustScenic 0.7.0'),
                        Line2D([0], [0], color=GREY, marker='s', label='pySCENIC 0.12.1'),
                        Line2D([0], [0], color=AXIS, marker='^', ls='none', mfc='white', label='3,000 genes, 250 trees'),
                        Line2D([0], [0], color=AXIS, marker='D', ls='none', mfc='white', label='9,612 genes, current rule')],
               loc='outside lower center', ncol=4, frameon=False)
    save(fig, '05-same-node')


def figure1():
    b = pd.read_csv(DATA / 'budget-summary.csv')
    fig = plt.figure(figsize=(11, 3.7), constrained_layout=True)
    gs = fig.add_gridspec(1, 3, width_ratios=[1.25, 1, 1])
    ax = fig.add_subplot(gs[0])
    ax.axis('off')
    label(ax, 'A')
    boxes = [(0.02, 0.56, 'Original rule (scikit-learn 1.2 and earlier)',
              'Each new tree is judged on the cells it did not see:\nloss before it minus loss after it,\non the same cells. Stop when the\nmean gain over 25 trees turns negative.'),
             (0.02, 0.06, 'Current rule (scikit-learn 1.3 and later)',
              'Each tree is compared with the previous tree,\neach scored on its own random 10% of cells.\nOver 25 trees this reduces to two random\nsamples. Noise can stop training early.')]
    for x, y, title, text in boxes:
        ax.add_patch(FancyBboxPatch((x, y), .96, .38, boxstyle='round,pad=0.01,rounding_size=0.02',
                                    fc='#f4f6f8' if 'Original' in title else '#fbeee6', ec=AXIS, lw=.8,
                                    transform=ax.transAxes))
        ax.text(x + .03, y + .33, title, transform=ax.transAxes, fontweight='bold', fontsize=8.5, va='top')
        ax.text(x + .03, y + .24, text, transform=ax.transAxes, fontsize=8, va='top', linespacing=1.35)
    for i, (cells, letter) in enumerate(((20000, 'B'), (100000, 'C'))):
        ax = fig.add_subplot(gs[i + 1])
        d = b[b.cells == cells]
        fixed = d[d.setting.str.startswith('trees')].copy()
        fixed['n'] = fixed.setting.str[5:].astype(int)
        fixed = fixed.sort_values('n')
        ax.plot(fixed.cost_vs_current, fixed.top50_seed_overlap, color=BLUE, marker='o', ms=5, lw=1.4, label='Fixed number of trees')
        for _, r in fixed.iterrows():
            ax.annotate(str(r.n), (r.cost_vs_current, r.top50_seed_overlap), textcoords='offset points', xytext=(4, -10), fontsize=7, color=BLUE)
        cur = d[d.setting == 'current'].iloc[0]
        org = d[d.setting == 'original'].iloc[0]
        ax.plot(cur.cost_vs_current, cur.top50_seed_overlap, 's', color=ORANGE, ms=7, label=f'Current rule ({cur.trees_mean:.0f} trees)')
        ax.plot(org.cost_vs_current, org.top50_seed_overlap, 'D', color=GREY, ms=7, label=f'Original rule ({org.trees_mean:.0f} trees)')
        ax.set_xscale('log')
        ax.set_xticks([1, 2, 5, 10, 20, 40])
        ax.set_xticklabels(['1', '2', '5', '10', '20', '40'])
        ax.set_ylim(.35, .85)
        ax.set_xlabel('Network inference time, relative to current rule')
        ax.set_ylabel('Seed-to-seed overlap of top-50 targets')
        ax.set_title(f'{cells:,} cells', fontsize=9)
        ax.legend(frameon=False, fontsize=7.5, loc='lower right')
        label(ax, letter)
    save(fig, '06-stopping-budget')


def figure4():
    # Same evidence and axes as preprint/figures_fix.py, without the unrelated legacy analyses.
    paper = HERE.parents[1]
    seeds = pd.read_csv(paper / 'rerun-070/data/rna-reference-recovery-per-seed-070.csv',
                        float_precision='round_trip')
    baseline = pd.read_csv(paper / 'evidence/rna-inference/analysis/reference-comparison.csv').set_index('reference')
    refs = [('mESC-ChIP-seq-network.tsv', 'Mouse ESC: ChIP'),
            ('mESC-lofgof-network.tsv', 'Mouse ESC: perturbation'),
            ('hESC-ChIP-seq-network.tsv', 'Human ESC: ChIP'),
            ('mDC-ChIP-seq-network.tsv', 'Mouse dendritic: ChIP')]
    columns = [('rustscenic','inference'), ('reference','inference'), None,
               ('rustscenic','motif_pruned'), ('reference','motif_pruned')]
    names = ['RustScenic\nGRN', 'pySCENIC\nGRN', 'Absolute\nPearson', 'RustScenic\npruned', 'pySCENIC\npruned']
    with plt.rc_context({'axes.titleweight':'bold', 'axes.titlecolor':'#24292F', 'font.size':10,
                         'svg.hashsalt':'rustscenic-paper'}):
        fig, axes = plt.subplots(2, 2, figsize=(11, 5.6), layout='constrained')
        fig.get_layout_engine().set(hspace=.06)
        scale = fig.get_figwidth() / 6.85
        for i, (ax, (ref, title)) in enumerate(zip(axes.flat, refs)):
            sub = seeds[seeds.reference == ref]
            groups = sub.groupby(['method', 'stage']).average_precision
            values = [groups.get_group(k).mean() if k else baseline.loc[ref,'absolute_pearson'] for k in columns]
            np.testing.assert_allclose(values[1], baseline.loc[ref,'arboreto_mp_sparse'], atol=1e-12, rtol=0)
            ax.bar(range(5), values, color=[ORANGE, GREY, BASE, ORANGE, GREY])
            for x, key in enumerate(columns):
                if key:
                    scores = groups.get_group(key).to_numpy()
                    ax.scatter(x + np.array([-.18, 0, .18]), scores, s=(scale*3.2)**2,
                               color='white', edgecolors='#24292F', linewidths=scale*.9, zorder=3)
            ax.axhline(sub.reference_prevalence.iloc[0], color='#24292F', ls=':', lw=scale*1.6,
                       path_effects=[pe.Stroke(linewidth=scale*2, foreground='white'), pe.Normal()])
            ax.set(xticks=range(5), xticklabels=names, ylim=(0,max(values)*1.22))
            if i%2 == 0:
                ax.set_ylabel('Average precision', fontsize=scale*7)
            ax.tick_params(labelsize=scale*7)
            ax.set_title(title, pad=10, fontsize=scale*7.8)
            ax.grid(axis='y')
            ax.set_title('ABCD'[i], loc='left', pad=10, fontsize=scale*7.8, fontweight='bold')
        fig.legend(handles=[Line2D([0],[0],color='#24292F',ls=':',lw=scale*1.6,label='Reference prevalence')],
                   loc='outside lower center',frameon=False,fontsize=scale*7)
        save(fig, '03-rna-reference-recovery', bbox=None)


def figure5():
    fig, axes = plt.subplots(1, 3, figsize=(11, 3.5), constrained_layout=True, gridspec_kw={'width_ratios': [1, 1, 1.15]})
    colors = {'RustScenic 0.7.0': ORANGE, 'pySCENIC 0.12.1': GREY, 'correlation': BLUE}
    scores = pd.read_csv(DATA / 'response-sensitivity.csv')
    for ax, (name, title, letter) in zip(axes[:2], (('norman', 'Activation (CRISPRa, K562)', 'A'),
                                                     ('replogle', 'Knockdown (CRISPRi, K562)', 'B'))):
        d = scores[scores.screen == name]
        ax.axhline(.5, color=BASE, lw=.9, ls='--')
        for i, (method, color) in enumerate(colors.items()):
            subset = d[d.method == method]
            s = subset.pivot(index='seed', columns='aggregation', values='auroc')
            left, right = s.log_first, s.pool_first
            jitter = np.linspace(-.065, .065, len(s)) if len(s) > 1 else np.zeros(1)
            for delta, y1, y2 in zip(jitter, left, right):
                ax.plot([i-.17+delta, i+.17+delta], [y1, y2], color=color, lw=.9, alpha=.55)
            for x0, values, marker, fill in ((i-.17, left, 'o', color), (i+.17, right, 'D', 'white')):
                ax.scatter(x0+jitter, values, s=23, marker=marker, facecolor=fill, edgecolor=color, lw=1.15, zorder=3)
                ax.plot([x0-.14, x0+.14], [values.mean()]*2, color=color, lw=1.7)
            lo, hi = subset.covered.min(), subset.covered.max()
            count = str(lo) if lo == hi else f'{lo}–{hi}'
            ax.text(i, .236, f'{count}/{subset.eligible.iloc[0]}', ha='center', fontsize=8, color=AXIS)
        ax.set_xticks(range(3), ['RustScenic', 'pySCENIC', 'Correlation'])
        ax.set(xlim=(-.49, 2.49), ylim=(.2,1.03), yticks=[.2,.3,.4,.5,.6,.7,.8,.9,1])
        ax.set_ylabel("AUROC for the perturbed TF")
        ax.set_title(title, fontsize=9)
        ax.legend(handles=[Line2D([],[],color=GREY,marker='o',ms=4,ls='',label='Log first'),
                           Line2D([],[],color=GREY,marker='D',ms=4,mfc='white',ls='',label='Average first')],
                  frameon=False, loc='upper center', fontsize=8, ncol=2, columnspacing=1, handletextpad=.25)
        label(ax, letter)
    ax = axes[2]
    lin = pd.read_csv(DATA / 'lineage-auroc-bmmc.csv')
    lin = lin[lin.tier == 'primary']
    tfs = ['SPI1', 'GATA1', 'EBF1', 'PAX5', 'TCF7']
    x = np.arange(len(tfs))
    for j, (method, color, off) in enumerate((('RustScenic 0.7.0', ORANGE, -.27), ('correlation', BLUE, -.09))):
        s = lin[lin.method == method].set_index('TF').reindex(tfs)
        ax.bar(x + off, s.activity_auroc.fillna(0), .18, color=color, label='RustScenic regulon' if j == 0 else 'Correlation regulon')
        for k, tf in enumerate(tfs):
            if not s.loc[tf, 'regulon_present']:
                ax.text(x[k] + off, .03, 'absent', rotation=90, ha='center', va='bottom', fontsize=6.5, color=AXIS)
    s = lin[lin.method == 'RustScenic 0.7.0'].set_index('TF').reindex(tfs)
    ax.bar(x + .09, s.expression_auroc, .18, color=LIGHT, label="TF's own expression")
    ax.bar(x + .27, s.random_auroc.fillna(lin[lin.method == 'correlation'].set_index('TF').reindex(tfs).random_auroc), .18,
           color='#e6e9ec', label='Random gene sets')
    ax.axhline(.5, color=BASE, lw=.8, ls='--')
    ax.set_xticks(x)
    ax.set_xticklabels(tfs)
    ax.set_ylim(0, 1.32)
    ax.set_yticks([0, .2, .4, .6, .8, 1])
    ax.set_ylabel('Held-out-donor lineage AUROC')
    ax.set_title('BMMC lineage regulators (RNA, 11,724 genes)', fontsize=9)
    ax.legend(frameon=False, fontsize=7, loc='upper center', ncol=2, borderaxespad=0.2)
    label(ax, 'C')
    save(fig, '07-regulon-biology')


if __name__ == '__main__':
    FIG.mkdir(exist_ok=True)
    figure1()
    figure2()
    figure3()
    figure4()
    figure5()
    print('written', sorted(p.name for p in FIG.glob('0[3-7]-*.png')))
```
